# Electrically actuated DNA origami-based plasmonic switch

**DOI:** 10.64898/2026.12.03.770992

**Authors:** Abraham Kipnis, Elsa Kankkunen, Luis G. García-Arísco, Taru Lautamatti, Elina Heikkilä, Anurit Dey, Pierre Bléteau, Ville Jokinen, Xuan-Hung Pham, Kosti Tapio, Francisco Bevilacqua, Luis M. Liz-Marzán, Anton Kuzyk

## Abstract

DNA nanotechnology enables precise nanoscale assembly, yet most DNA-assembled optical systems lack active, reversible control post-fabrication. Electrically driven actuation offers rapid, external modulation but has been limited mostly to ensemble measurements, obscuring single-device heterogeneity. Here, we engineer a DNA-origami plasmonic switch tethered to a semitransparent gold electrode. The orientation of the plasmonic switch is reversibly controlled by an applied voltage through electrostatic interactions. The device incorporates a gold nanorod whose anisotropic scattering provides a direct optical readout of orientation changes with sub-millisecond temporal resolution across hundreds of individual structures in parallel. A drift-diffusion model accurately describes the voltage-dependent switching dynamics. Furthermore, molecular binding events modulate the electromechanical response, demonstrating potential for single molecule biosensing. These findings establish a platform for electrically addressable, high-speed, programmable nanoscale optical components with dynamic single-particle readout capabilities.

---

Self-assembly provides a route to nanoscale structures and devices whose complexity is difficult to replicate using conventional top-down fabrication. (*1*) DNA nanotechnology greatly advances this concept by enabling the programmable positioning of molecular and nanoscale components with near-atomic precision. (*2–4*) Consequently, DNA origami has become a versatile platform for nanophotonics, where the relative positions and orientations of optical components can be prescribed through sequence design. (*5–9*) Despite these advances, a key limitation remains: the optical properties of most DNA-assembled systems are fixed after fabrication. Overcoming this limitation and converting such structures into active devices requires mechanisms that reversibly reconfigure their geometry in response to external stimuli. (*10–12*)

Dynamic DNA nanostructures have been actuated using molecular reactions, (*13–17*) thermal stimuli, (*18*) light, (*19, 20*) and electromagnetic fields. (*21, 22*) Among these, electric fields are particularly attractive for externally controlled actuation because the high negative charge density of DNA in aqueous solution enables direct coupling to electrical forces. Electrically driven DNA-origami devices have enabled controlled positioning and rotation of nanoscale components and have recently been extended to Brownian rotors and mechanically bistable structures. (*23–27*) Electrical control is also readily compatible with microfabricated electrodes and provides an external control parameter that can be varied rapidly and continuously.

The interaction of surface-tethered DNA with electrically polarized interfaces has been studied extensively using short oligonucleotide layers on metal electrodes. Alternating electrode potentials reversibly change the orientation of surface-grafted DNA, (*28, 29*) and the resulting dynamics have been described using voltage-dependent free-energy landscapes and the Smoluchowski drift-diffusion equation. (*30*) Fluorescence-based measurements of these electrically switchable DNA layers have further shown that molecular binding can be detected through changes in switching amplitude and kinetics. (*31–35*) While these approaches established electrical actuation as a sensitive probe of molecular dynamics at interfaces, their optical readout has predominantly been performed at the ensemble level, which averages over differences in local surface chemistry, attachment geometry, and molecular conformation that altogether influence the dynamics of individual nanoscale devices.

Single-particle optical measurements provide access to this heterogeneity, but require optical reporters that can be tracked with sufficient signal and temporal resolution. Plasmonic nanoparticles are well suited to this role because of their large scattering cross sections and photostability. In particular, the optical response of anisotropic gold nanoparticles depends strongly on their orientation relative to the excitation and detection geometry. (*36–41*) DNA origami has been used to position and orient individual optical components with high precision, (*2, 5, 8, 9, 42*) and to construct reconfigurable plasmonic assemblies in which nanoscale structural changes produce pronounced modulations in far-field optical response. (*15, 19, 43–45*) Thus, combining electrically driven DNA-origami mechanics with plasmonic single-particle readout facilitates direct observation of the electromechanical dynamics of individual self-assembled nanodevices.

Here, we present an electrically actuated DNA-origami plasmonic switch that enables remote and reversible control of orientation of a single gold nanorod (AuNR). The origami is attached to a semitransparent gold electrode and reoriented via voltage-dependent electrostatic interactions between the negatively charged DNA and the electrically polarized electrode interface. Orientation-dependent scattering from the AuNR translates this motion into a far-field optical signal, allowing parallel recording from hundreds of individual structures using transmitted dark-field microscopy. The device functionality is extensible to the near-infrared using larger gold nanorods and nanobipyramids as optical reporters. We observe reversible sub-millisecond switching and substantial particle-to-particle heterogeneity in the electromechanical response. A drift-diffusion model based on a voltage-dependent free-energy landscape captures the measured switching dynamics. Furthermore, using a second DNA-origami design with a molecularly addressable gap, we demonstrate that biotin-NeutrAvidin binding alters the actuation dynamics of individual devices. These results establish a plasmonic component that combines programmable molecular architecture, high-speed actuation, and massively parallel single-particle optical readout.

## Device assembly and binary switching characterization

To construct the electrically actuated plasmonic switches, we designed a 28-helix-bundle DNA origami structure that carries a single gold nanorod (AuNR) (Fig. 1A). Fifteen polyA_10_ extensions on one face of the origami bind a DNA-functionalized 30 × 70 nm AuNR, whereas six staple extensions along one short edge hybridize with complementary DNA strands incorporated into a mixed DNA–mercaptohexanol self-assembled monolayer on the gold electrode. The resulting attachment geometry constrains the structure near the electrode while allowing out-of-plane reorientation of the AuNR-functionalized DNA origami construct (AuNR-DO). To increase the stability of the DNA origami under low-ionic-strength conditions used for electrical actuation, the structures were designed for stabilization by UV-induced thymine dimerization. (*46*) Transmission electron microscopy, atomic force microscopy, gel electrophoresis and qPCR melting measurements were used to characterize origami folding, AuNR attachment, and enhanced structural integrity following UV exposure (Figures 1B, S1–4).

**Figure 1:**
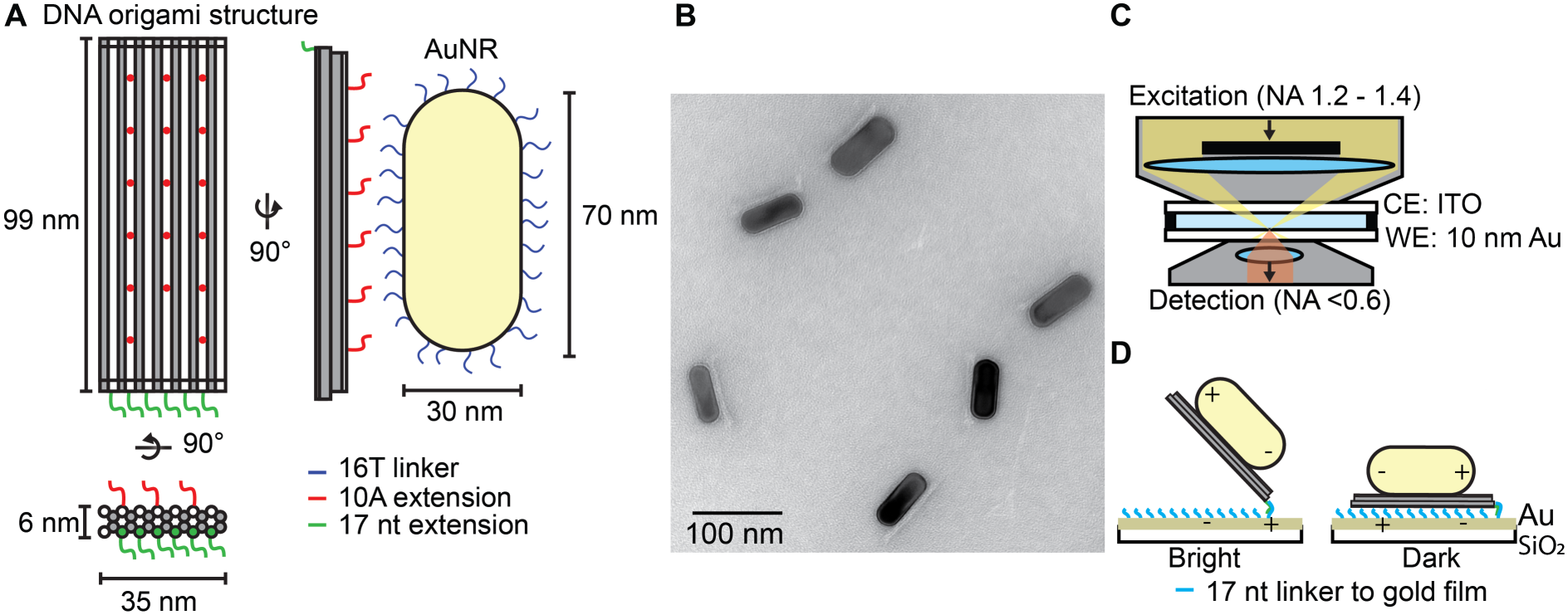
AuNR-DO structures fabricated, immobilized on semitransparent electrode, and imaged optically. (**A**) AuNR-DO origami structures are composed of a rectangular hexagonal lattice DNA origami structure that contains 15 polyA_10_ extensions along one face to rigidly bind a AuNR preferentially along its long axis and six 17 nucleotide extensions along one edge for binding to a mixed DNA-mercaptohexanol self-assembled monolayer on a gold electrode. (**B**) Transmission electron microscopy images confirm successful fabrication of the AuNR-DO devices. (**C**) Transmitted dark-field optical microscopy setup used in this work. The separation between the excitation and detection numerical apertures increases the signal-to-background ratio of scattered light from individual AuNR-DO. (**D**) Dark and bright states are dictated by the orientation of the AuNR-DO with respect to the substrate electrode on which it is tethered. In the dark state, the longitudinal plasmon is damped by its image charge, whereas in the bright state, the signal from the longitudinal plasmon is enhanced.

Anisotropic optical responses of AuNRs were used for monitoring the electrically-driven actuation. Samples were imaged using condenser-based transmission dark-field microscopy (Fig. 1C), (*47*) in which the illumination and collection numerical apertures are separated such that individual AuNR-DO appear as diffraction-limited point sources against a dark background. A potential difference was applied between the gold substrate and an indium tin oxide (ITO) counter electrode while the scattered light was recorded with a color camera. Electrical polarization of the gold–electrolyte interface changes the electrostatic interaction between the negatively charged AuNR-DO and the electrode. Negative potentials applied to the gold electrode bias the structures towards standing configurations, whereas positive potentials favor configurations closer to the surface. Reorientation of the DNA origami produces pronounced changes in both the intensity and color of the scattered light. AuNRs in the standing configuration appear brighter and red, whereas particles in the lying configuration appear dimmer and green. The higher dark-field intensity of the standing configuration results from orientation and distance-dependent plasmonic coupling between the AuNR and the underlying gold film. (*48, 49*) In the lying configuration, the AuNR longitudinal dipole is oriented parallel and in close proximity to the film. This dipole is opposed by its electromagnetic image in the metal, suppressing its radiative contribution, while the surface-normal illumination field couples predominantly to the weaker transverse AuNR response. As the structure stands, the AuNR longitudinal axis acquires a substantial surface-normal component. This mode is efficiently excited by the *E_z_* component of the high-angle dark-field illumination and couples constructively to its image dipole, producing a stronger, spectrally shifted far-field signal (Fig. 1D). The observed contrast reflects the combined effects of AuNR orientation, rod-film separation, plasmon hybridization and the angular collection response of the microscope. The nanorod thus transduces out-of-plane mechanical motion of the DNA origami into a directly observable far-field optical signal (Fig. 2A). Applying a 1 Hz square-wave potential with a peak amplitude of 500 mV produced a corresponding periodic modulation in the scattering intensity of individual AuNR-DO (movie S1 and Fig. 2B). The transition between high- and low-intensity states was reversible over repeated voltage cycles and could be resolved directly from the raw single-particle scattering signal. We simultaneously recorded the responses of 870 particles within a 90 × 120 µm^2^ field of view using a 60× oil-immersion objective (Fig. 1C), demonstrating parallel optical readout of hundreds of electrically actuated nanostructures. Importantly, strong scattering of AuNRs allows tracking of many particles also with lower magnification objectives (movie S2).

**Figure 2:**
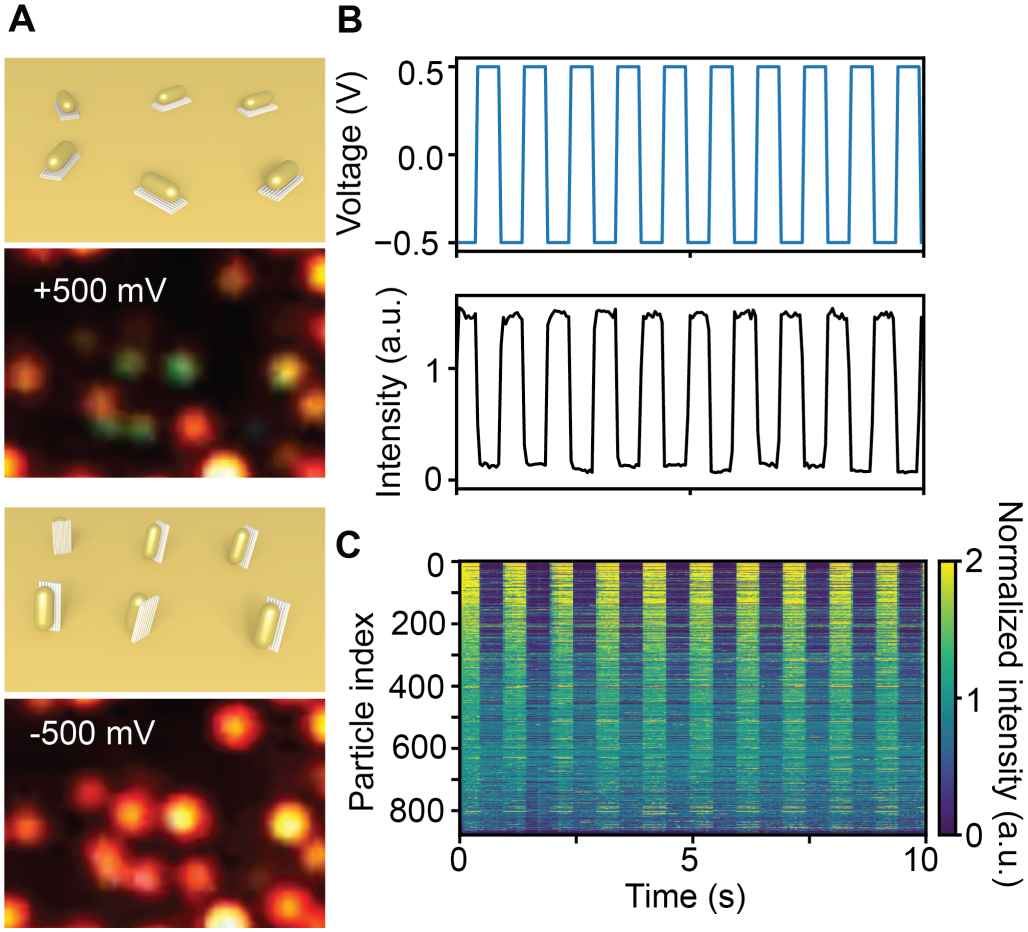
Electrical switching of AuNR-DO. (**A**) Applying negative potential to the gold electrode biases particles towards the standing state, and positive potential biases particles towards the lying state. Exemplary switching particles from a 4 × 5 µm^2^ region of interest, 60× magnification. (**B**) Applying a 1 Hz square wave voltage with 500 mV peak amplitude between the gold substrate and ITO counter electrode produces a corresponding single-particle dark-field scattering trace. (**C**) Normalized signal from 870 different nanoparticles in a 90 × 120 µm^2^ field. The lines are sorted from top-bottom by the intensity value at the first time point. (Voltage: ±500 mV, 1 Hz, frame rate 20 frames s^−1^, exposure time 50 ms).

The magnitude of the optical modulation varied between individual particles (figure S5). The vast majority of structures became brighter when the electrode potential was switched from positive to negative, consistent with electrically driven reorientation towards the standing configuration. A fraction of particles (< 5%), however, exhibited the opposite optical response (movie S3). Correlative scanning electron and optical microscopy, together with negative-stain transmission electron microscopy, revealed that these particles likely corresponded to off-target assemblies in which the AuNR was oriented perpendicular to the face of the DNA origami, rather than parallel to the long axis of the DNA origami as intended by design (figures S4 and S6). Since the scattering response depends on the orientation of the AuNR longitudinal plasmon optical dipole, these alternative attachment geometries plausibly explain the observed inverted behavior.

The electrically induced reorientation was also evident in ensemble dark-field spectroscopy. Cycling the applied potential between positive and negative values produced reversible changes in the visible scattering spectrum (figure S7). Together, the single-particle and ensemble measurements demonstrate that electrically driven reorientation of the DNA origami can be transduced through the anisotropic scattering of a single AuNR, providing a direct optical readout of the state of individual supramolecular devices.

We tested two different fabrication and measurement configurations as an alternative to dark-field microscopy of actuated AuNRs using a color camera. We fabricated variants using AuNRs with longitudinal plasmon resonance at 670 nm and used epi-illumination with laser excitation in an inverted fluorescence microscope (*49*) to track changes in Stokes shifted photoluminescence (*50*) on electrically-induced actuation (figure S8). For the other variant tested, we replaced the AuNRs with 25 × 76 nm gold nanobipyramids (AuNBP-DO), whose plasmon resonance peaks at 790 nm (movie S4). Beyond serving as near-IR (NIR) reporters, AuNBPs concentrate fields at their sharp tips, creating intense nanoscale hotspots (*51,52*) whose positions we can electrically control relative to the substrate. This capability suggests applications as a switchable nanoantenna for plasmon-enhanced luminescence (*53*) and photocatalysis (*54*), although a detailed understanding of hotspot behavior in proximity to the semitransparent gold film will require further study. To capture their optical response, we used a monochrome camera sensitive above 650 nm, bypassing the NIR cutoff of our color camera (figures S9, S10, S11). Dark-field video microscopy of actuated AuNBP-DO combined with correlative SEM (figure S12) confirms device identity and voltage-controlled reorientation. Experiments with the larger AuNRs and AuNBPs indicate that our approach is generalizable to a range of dipole-like optical reporters.

## Voltage and ionic-strength dependence of actuation

To characterize how applied electric potential controls the state of the AuNR-DO, we recorded the scattering intensity of individual AuNR-DO while repeatedly sweeping the bias from −600 to +600 mV over 5 s (Fig. 3A,B). The scattering intensity varied continuously with the applied potential and was reproducible over repeated voltage cycles. Rather than exhibiting an abrupt transition between two discrete optical states, individual devices generally displayed a broad voltage-dependent response, consistent with a continuously shifting distribution of accessible orientations (*29*).

**Figure 3:**
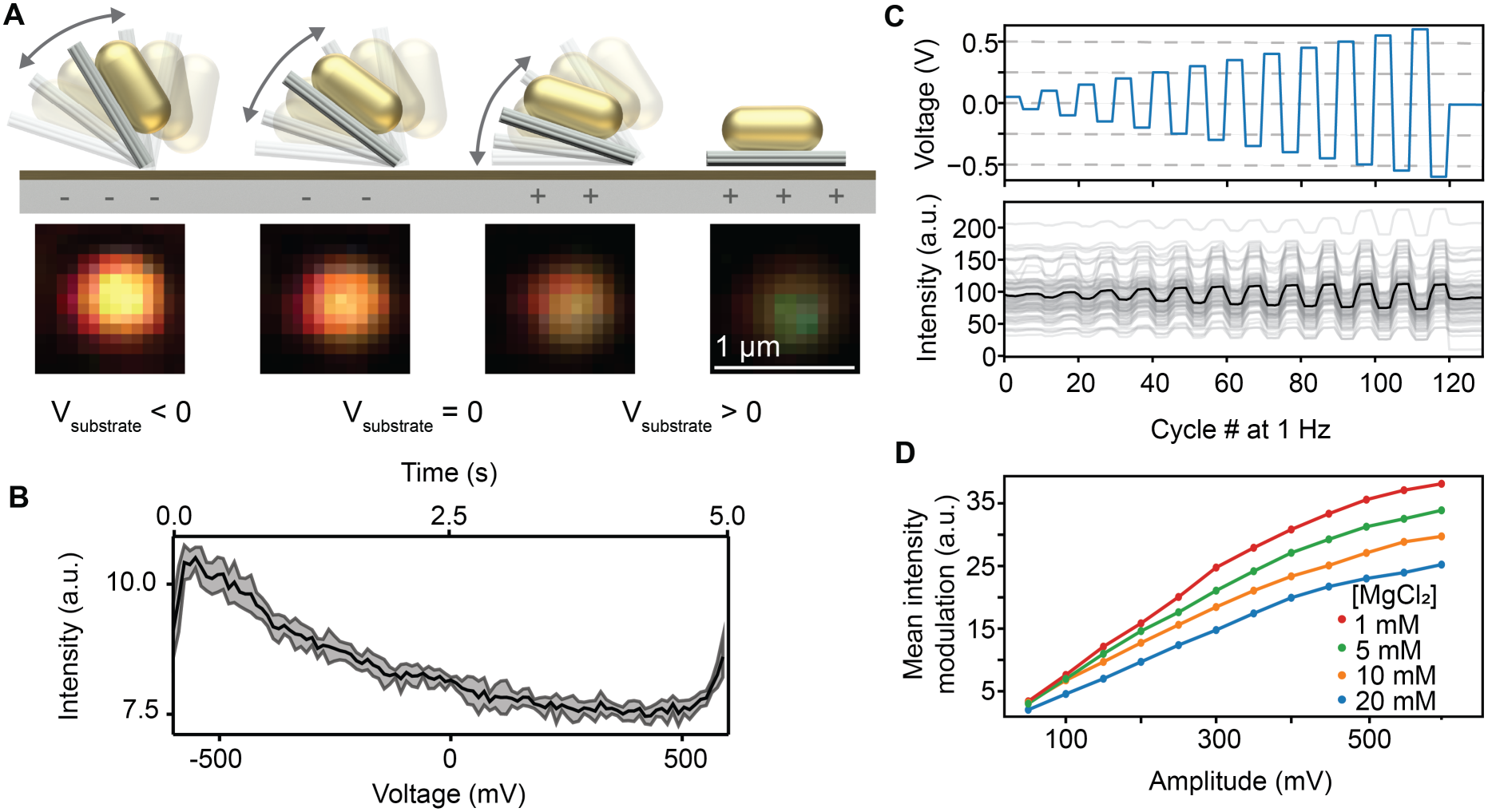
Scattering response to linear and square wave voltage ramp. (**A**) Transmitted dark-field microscopy images of a representative single particle at various stages during the actuation (scale bar, 1 µm). (**B**) Mean (black) and standard deviation (grey) over 17 cycles of scattering intensity traces from a single AuNR during a 5 s linear voltage ramp from -600 mV to 600 mV. Camera integration time: 50 ms, 20 frames s^−1^. (**C**) Upper panel: a square wave waveform with increasing amplitude was applied to the sample. Lower panel, grey: voltage-induced switching from 71 different particles in 20 mM MgCl_2_, 20 mM Tris buffer. The intensity data for each voltage amplitude is averaged over 10 square wave voltage cycles at 1 Hz. Black: the average intensity value over the 71 particles. Imaging parameters: 10 frames s^−1^, 100 ms exposure time. Upper and lower panels share the same x-axis. (**D**) Scattering intensity modulation (difference between positive and negative voltage), average over the signals from 71 particles in response to a 1 Hz square wave potential in decreasing MgCl_2_ concentration with 20 mM Tris.

We next quantified the response to square-wave potentials of increasing amplitude (Fig. 3C). At low voltage amplitudes, only weak modulation of the AuNR scattering intensity was observed. Increasing the applied voltage progressively increased the difference between the positive- and negative-bias states before the optical response approached saturation. These measurements show that the electromechanical state of the device can be tuned by the magnitude of the applied potential, while square-wave excitation at sufficiently large amplitudes (approximately ±400 mV) produces a high-contrast optical response that approximates binary switching.

Because electrical interactions at the electrode-electrolyte interface are screened by dissolved ions, we examined the dependence of actuation on buffer ionic strength. The same sample was measured during in situ exchange between buffers containing different MgCl_2_ concentrations, allowing the electrical response to be compared without introducing sample-to-sample variation (see figure S13 for encapsulated liquid cell and figure S14 for flow cell diagrams). The mean scattering-intensity modulation of 71 particles increased as the MgCl_2_ concentration was reduced (Fig. 3D). Lower ionic strength therefore increases the sensitivity of the structures to the applied electrode potential.

This trend is consistent with double layer screening of the electrode potential in the electrolyte. Increasing the ionic strength decreases the Debye length over which the surface potential extends into solution and therefore reduces the electrostatic interaction with the negatively charged DNA origami. Conversely, under lower-salt conditions, a larger fraction of the structure experiences the interfacial electric field, increasing the voltage-dependent bias on its orientation. The ionic environment therefore provides an additional parameter for tuning the electromechanical response of the device. (*25, 28, 30, 55*)

Together, the voltage-ramp and buffer-exchange measurements demonstrate that the AuNR-DO structures do not behave as ideal two-state mechanical switches. (*27*) Rather, the applied potential modifies an orientation-dependent energy landscape, leading to a continuous redistribution of accessible configurations of the tethered structure. (*56*) This observed voltage-dependent response motivates the use of a drift-diffusion model (*30*) to describe the actuation dynamics and forms the basis for interpreting the high-speed switching measurements described below.

## Sub-millisecond actuation and single-particle kinetic heterogeneity

To resolve the electromechanical kinetics of the AuNR-DO at a single-particle level, we recorded the dark-field scattering response at 20,000 frames s^−1^ with an exposure time of 50 µs. Measurements were performed under 50 Hz square-wave actuation at ±700 mV, allowing the transition between the two voltage-biased states to be resolved with sub-ms temporal resolution. A spatial map of the temporal standard deviation in scattering intensity identified individual particles that responded to the applied voltage (Fig. 4A). Representative single-particle traces show rapid and reproducible modulation synchronized with the electrical excitation (Fig. 4B). To improve the signal-to-noise ratio of the transient response while retaining single-particle information, we cycle-averaged 130 consecutive voltage periods for each particle. The resulting traces resolve the transition kinetics of 170 individual AuNR-DO structures within a single field of view.

**Figure 4:**
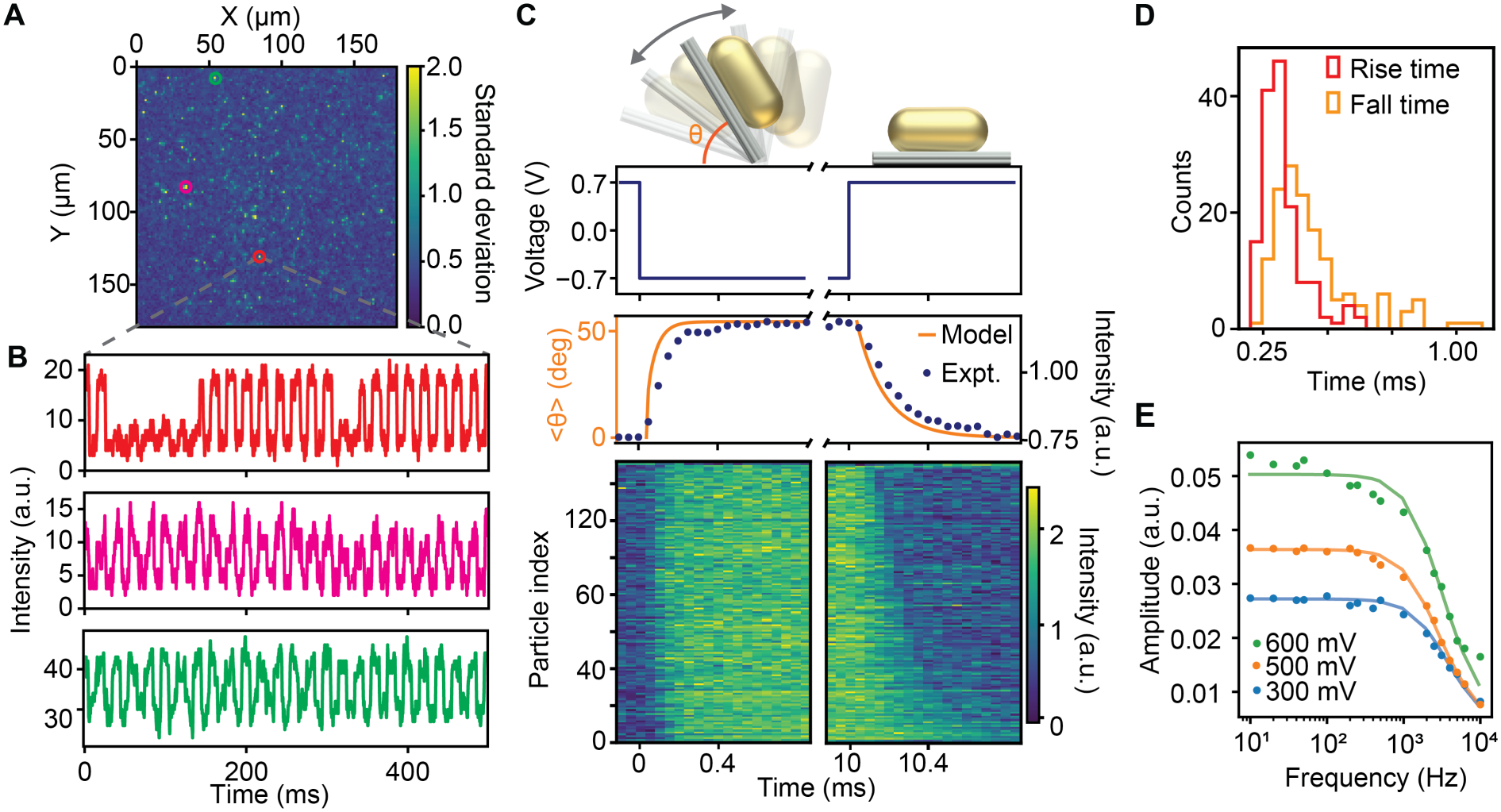
Actuation kinetics of electrically driven AuNR-DO switches. (**A**) Spatial map of the standard deviation of dark-field scattering intensity during electrical actuation, showing switching particles within the field of view (20× magnification). (**B**) Representative single-particle scattering intensity traces from individual AuNR–DO switches under square-wave voltage actuation. Traces are extracted from the pixels circled with the corresponding color from A. (**C**) High-speed camera measurement of the ensemble switching response. Top: voltage-driven reorientation between standing and lying AuNR configurations. Middle: applied square-wave voltage and cycle-averaged optical response (blue) with drift–diffusion model (orange). Bottom: cycle-averaged single-particle intensity traces from 170 particles over 130 voltage cycles, sorted by fall time. Measurements were performed using ±700 mV and 50 Hz in 20 mM MgCl_2_ and 20 mM Tris buffer. The model curve was calculated using D = 4000 rad^2^s^−1^, V = ±20 mV, and c = 30 mM. (**D**) Histograms of rise and fall times (defined as the time for intensity to change by 1/e of the full range) extracted from single-particle traces; particles switching with opposite phase were excluded. (**E**) Photodetector-measured modulation amplitude from an ensemble of AuNR-DO as a function of driving frequency for different applied voltage amplitudes. Solid lines show fits using a first-order low-pass transfer function. Photodetector measurements were acquired with a 40× objective, 100 kHz sampling rate, 30 dB gain, and 4 Mi samples at each frequency and voltage amplitude.

The optical response occurred on the order of hundreds of microseconds (Fig. 4C,D). Notably, the transition from the low-intensity to the high-intensity state was generally faster than the reverse transition. Based on the orientation-dependent scattering response established above, these transitions correspond predominantly to reorientation towards standing and lying configurations, respectively. The kinetic asymmetry indicates that the two transitions do not represent equivalent rotational motion in opposite directions, but instead occur within different voltage-dependent energy landscapes.

To interpret this behavior, we adapted a drift-diffusion description previously developed for electrically actuated surface-tethered DNA. (*29, 30, 34*) The AuNR-DO was approximated as a charged rod of length *L* containing 28 parallel DNA helices. The electrostatic potential above the electrode was described using an exponentially screened interfacial potential, and the electrostatic energy *U*(*θ*) was calculated by integrating the interaction of the effective DNA charge with the local potential along the structure. Counterion condensation was incorporated through an effective DNA charge density (see Supplementary Text section 4: drift-diffusion kinetic model of switching). (*30*)

For a fixed electrode potential, the angular distribution of the tethered structure is determined by the orientation-dependent free energy Δ*G* = *G*(*θ*) −*G*(*θ* = 0). Because the six substrate-binding strands constrain the attachment edge of the origami, we neglect free azimuthal rotation and describe the motion using a single out-of-plane angular coordinate *θ*. The equilibrium angular probability distribution is therefore given by

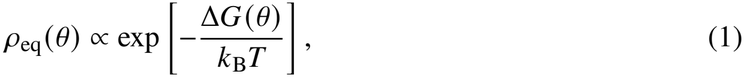

Following a change in electrode potential, the angular probability distribution evolves towards the new equilibrium according to the Smoluchowski drift-diffusion equation,

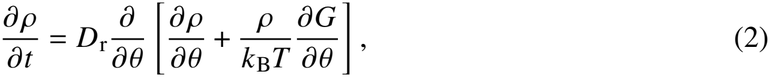

where *D*_r_ is the effective rotational diffusion coefficient. The electrode potential is treated as changing instantaneously relative to the mechanical response of the origami. (*24, 35*)

The calculated response reproduces the sub-ms relaxation times and the observed asymmetry between the two switching directions (Fig. 4C). In the model, electrostatic repulsion rapidly drives the negatively charged AuNR-DO away from the electrode following application of a negative potential. The reverse transition proceeds more slowly as the structure explores orientations towards the surface under the combined influence of electrostatic attraction and rotational diffusion. The agreement between experiment and model supports a description of the device as a Brownian electromechanical system evolving within a voltage-dependent free-energy landscape rather than as a deterministic two-state mechanical lever.

The single-particle measurements further revealed kinetic heterogeneity. Sorting the cycle-averaged traces by their response dynamics reveals a distribution of switching times among particles exposed to the same applied voltage and buffer conditions (Fig. 4C). Histograms of the extracted rise and fall times confirm this variation (Fig. 4D). Differences in origami folding, AuNR attachment geometry, substrate tethering, and local interactions with the gold surface may all contribute to the observed distribution. Importantly, this heterogeneity is directly resolved by the single-particle measurement and would be obscured in an ensemble-averaged optical signal.

To independently characterize the frequency response of the device ensemble, we measured the ensemble scattering modulation from all the particles in a single field of view using an amplified silicon photodetector while varying the driving frequency from 10 Hz to 10 kHz (Fig. 3E). The modulation amplitude decreased above approximately 1 kHz and was described using a first-order low-pass response. The frequency-dependent roll-off is consistent with the sub-ms relaxation observed by high-speed imaging and establishes a characteristic electromechanical bandwidth in the kilohertz range. The measured bandwidth is also consistent with previous measurements on DNA-based electrically actuated nanoparticle-on-mirror systems (*56*) and fluorescence measurements of electrode-tethered DNA. (*24, 25, 29–34*)

Together, the high-speed imaging and frequency-domain measurements demonstrate that AuNR-DO reconfigure on sub-millisecond timescales, consistent with limits imposed by the device geometry, energy landscape, and viscous drag with the solvent. (*24,57*) More importantly, single-particle optical readout resolves a distribution of electromechanical dynamics across an ensemble of self-assembled devices.

## Molecular binding modulates electromechanical actuation

We next investigated whether molecular binding could be transduced into a change in the electromechanical response of an individual DNA origami device. The molecular binding event is expected to alter the conformational landscape of the device through multivalent interactions across the gap defined by the device rotational degree of freedom (Fig. 5A). For this purpose, we designed a second AuNR-DO structure containing two mechanically coupled arms separated by an addressable gap. (*58*) Four 100 nt single-stranded scaffold regions crossing between arms approximately 40 nm from the hinge joint comprise an entropic spring region that provides a passive mechanism driving the hinge towards the closed state. (*59*) Biotin-modified staple extensions were positioned within the hinge gap 40 nm from the hinge joint region to provide binding sites for NeutrAvidin. Thirty staple extensions, each 10 nt in length, hybridize to complementary DNA strands immobilized on the gold electrode, and 20 polyA_10_ staple extensions hybridize to polyT_16_ DNA on a gold nanorod. The AuNR was attached to the mobile arm and served as an optical reporter of the device orientation during electrical actuation. In the absence of NeutrAvidin, the hinge can sample a broader range of configurations. Binding NeutrAvidin across the gap stabilizes the closed configurations and introduces additional constraints on relative motion of the two arms. We therefore hypothesized that the molecular bound state could be distinguished through changes in the electrically driven dynamics of the device.

**Figure 5:**
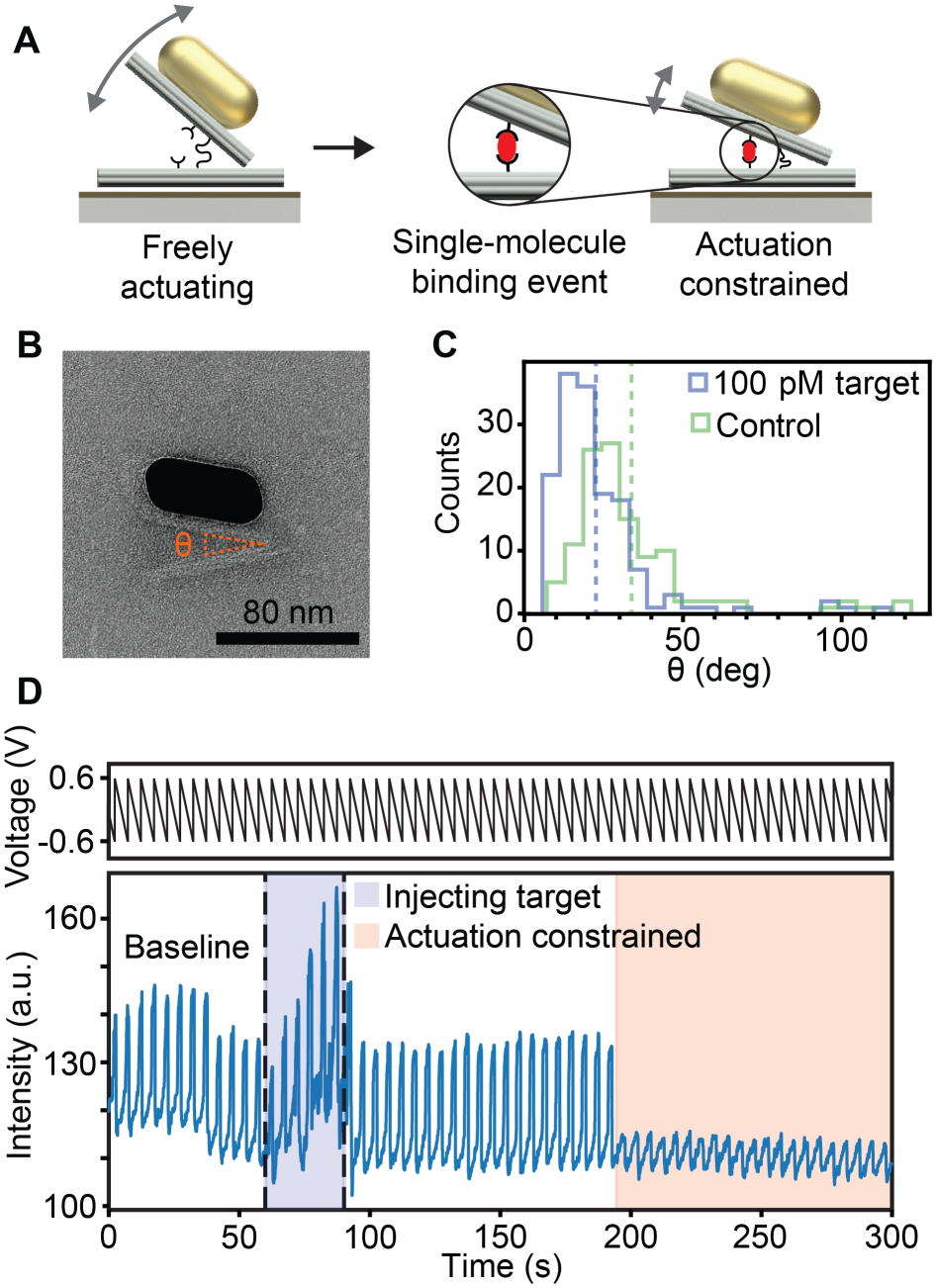
Detecting single molecules by tracking device response to applied electric fields. (**A**) Biomolecular sensing elements (biotin-modified staple extensions) are incorporated into the gap of a DNA origami hinge mechanism. Binding of a molecular target (NeutrAvidin) changes the energy landscape of the device, resulting in a detectable change in actuation kinetics. (**B**) Representative transmission microscopy image of the ”two-scaffold hinge” DNA origami structure with attached AuNR optical reporter. The internal hinge angle *θ* is marked in orange. (**C**) Histogram of hinge angle extracted from TEM images of DNA origami structures incubated with and without the NeutrAvidin target analyte that leads to closing of the switch. Control (N=117, *θ_mean_* = 34^◦^) and target (N=151, *θ_mean_* = 23^◦^) populations differed significantly (p<0.05, two-sample *t*-test). (**D**) Exemplary intensity trace over time from a single structure as the voltage is swept repeatedly in a linear ramp from 0.6 V to -0.6 V over 5 s. The NeutrAvidin target is injected into the flow cell during 60-90 s. A reduction in the switching amplitude is registered as an indication of constrained actuation after approximately 190 s.

Transmission electron microscopy confirmed successful assembly of the AuNR-functionalized sensing structures (Fig. 5B). Analysis of negatively stained TEM images following incubation with NeutrAvidin further revealed a shift in the conformational distribution. Structures exposed to NeutrAvidin preferentially adopted more closed configurations compared with structures measured in the absence of the target, consistent with the intended binding mechanism (Fig. 5C).

We then used dark-field microscopy to monitor the electrically driven scattering response of individual devices during the introduction of 100 pM NeutrAvidin. Rather than using the absolute scattering intensity as the sensing observable, we tracked changes in the voltage-driven response of each AuNR reporter over time. Following NeutrAvidin addition, a subset of individual devices exhibited changes in their electromechanical response. A representative intensity trace is shown in Fig. 5D. The fraction of devices that changed their electromechanical response over time was increased, compared to a control experiment where no analyte was added (figure S17).

The observed changes are consistent with molecular binding modifying the conformational constraints and effective free-energy landscape of the AuNR-DO. Because electrical actuation repeatedly perturbs the structure away from its instantaneous configuration, the measurement probes the dynamic response of the device rather than only its equilibrium optical state. Molecular interactions that alter the accessible configurations or mechanical compliance of the hinge can therefore be transduced into changes in the electrically driven scattering signal.

These measurements show that molecular recognition can be correlated with changes in the electromechanical dynamics of an individual plasmonic DNA origami device. The biotin-NeutrAvidin interaction serves here as a model binding system; the sensing architecture could in principle be adapted by replacing the biotin-functionalized elements with other molecular recognition motifs. More broadly, electrical actuation provides an external perturbation with which to interrogate the mechanical state of individual self-assembled nanodevices through their dynamic optical response.

## Discussion

We engineered a DNA-origami-based plasmonic switch that enables rapid modulation of scattered light intensity and color through voltage-driven structural reconfiguration of a single optical reporter, with sub-millisecond temporal resolution. Actuation is performed on semitransparent conductive substrates, allowing precise control of the angles of optical excitation and detection relative to the device. The experimental data are consistent with a drift-diffusion description of the electrostatic energy landscape. Extending the design for biosensing enabled coupling a molecular binding event to changes in the observed electromechanical actuation.

We anticipate further extending this platform. Recovering absolute orientation may require techniques such as point spread function engineering (*60*) or defocused imaging (*61*). Incorporating emitters such as quantum rods or aligned fluorophores (*62*) could enable simultaneous tracking in multiple wavelengths or polarization states. Calibration of forces in the hinge mechanism with defined stoichiometry across a tunable gap can facilitate force spectroscopy on compliant systems such as enzymes. (*63*) Installing antibodies or aptamers across the hinge could translate molecular binding events into an signal suitable for portable biosensing and diagnostics. (*64, 65*)

Our results provide a basis for engineering further addressable single supramolecular optoelectronic devices. Applying electrically-induced torque to other mechanisms (e.g., snap, (*27*) tensegrity (*66*), torsion spring (*67*), ratchet (*26*)), as well as exploiting dielectrophoretic forces or electrochemical sensing (*65*), may integrate optical, mechanical, chemical, and electrical interactions in DNA-based nanostructures. From a nanophotonics perspective, surface patterning (*43, 68, 69*) could realize more complex plasmonic surfaces, self-assembled optoelectronic circuitry, dynamic lattice resonances, and other single molecule and supramolecular optoelectronic switches where changes in spatial configuration result in modulation of photonic properties.

## Materials and Methods

### DNA origami design and assembly

A 28-helix bundle honeycomb lattice DNA origami was designed in caDNAno (*70*) and scadnano (*71*). Scaffold routing was first checked for kinetic traps (figure S18). CaDNAno autostaple was used for initial staple routing. Some staples were rerouted to increase distances between staple and scaffold crossovers. (*72*) We used pyOrigamiBreak to find staple breaks using default parameters. (*73*) The file was imported into scadnano (*71*), where we added dithymine base loopouts at staple crossovers, single thymine extensions at both ends of each staple, and staple extensions (figure S19). (*46*) Thiolated DNA was purchased from Biomers. Other chemicals were purchased from Sigma Aldrich.

DNA origami structures were assembled by combining staples (Integrated DNA Technologies, Leuven, Belgium) and p8064 scaffold DNA (10 nM) (Tilibit Nanosystems GmbH, Munchen, Germany) in a 10:1 ratio, with critical staples (rod-binding and substrate-binding strands) added at a 20:1 ratio, in 1× TE, 5 mM NaCl, and 15 mM MgCl_2_. The two-scaffold hinge structure was folded in a one-pot folding reaction with equal concentrations of CS3-L and p8064 scaffold. The mixture was annealed from 80 °C to 20 °C over 30 hours, after which the origami was purified from excess staples using PEG precipitation. (*74*)

### DNA origami UV exposure

PEG-purified DNA origami were stabilized by UV-induced thymine dimerization (*46*) via 310 nm light from an LED (Thorlabs M310L1) or Xenon lamp (Asahi Spectra MAX351, UV module) with 310 nm bandpass filter and a quartz light guide. Optical power, measured by a photodetector (S120VS, Thorlabs) at 310 nm, is 2–15 mW, depending on source-detector distance (a few cm). Gel electrophoresis and qPCR data of UV-exposed DNA origami subjected to heat and low salt buffers conditions confirm the increase in stability (figure S1). The origami were characterized using negative-stain TEM (100 kV, FEI Tecnai 12) and AFM (Bruker Dimension Icon) in 0.5× TE and 12 mM MgCl_2_ on freshly-cleaved mica to confirm structural integrity. TEM (AFM) data were processed using ImageJ (Gwyddion).

### Gold nanorod DNA functionalization

Gold nanorods and bipyramids were synthesized using established protocols (*75–77*). The 30 nm x 70 nm gold nanorod synthesis yielded particles with longitudinal and transverse plasmon resonance peaks at 660 nm and 520 nm (figure S11) and approximate extinction coefficient 4.0 × 10^9^ M^−1^cm^−1^ at 660 nm. Compared to one-pot synthesis of the 660 nm LSPR AuNRs, 670 nm LSPR AuNRs were synthesized using a multistep synthesis protocol (*78*). Nanorods were stored at 4 °C in 1 mM CTAB, at optical density (OD) 40 (1 cm path length, at the longitudinal plasmon wavelength). The nanorods were DNA-functionalized (5’-thiol-C6-16T-3’) using the freezing method. (*79*) Briefly, AuNRs in 1 mM CTAB were washed to reduce CTAB concentration to 0.1 mM via centrifugation, supernatant decanting, and resuspension. 10 µL of 1 µM DNA and 10 µL of 14 mM TCEP were incubated together for 30 minutes to reduce disulfide bonds. The DNA and TCEP, a 75 µL 10 nM AuNR solution in 0.1 mM CTAB, and 5 µL 1% SDS were mixed together and frozen. On thawing, DNA-functionalized AuNRs were mixed with wash buffer (400 µL of 0.5× TBE, 0.1% SDS) and centrifuged at 6000 g for 5 minutes. The supernatant was discarded, and the pellet was redispersed in wash buffer. Centrifugation and redispersion were repeated three times. The last time, the functionalized AuNRs pellet was redispersed to achieve an OD of 40 at 660 nm.

### DNA origami functionalization

Gold nanorods and DNA origami were assembled by combining UV-exposed DNA origami, a 15× molar excess of polyT_16_ DNA-functionalized AuNRs, and a ”master mix” (0.5× TBE, 22 mM MgCl_2_, 0.2% SDS, and 0.1% Tween-20). The solution was annealed at 40 °C for at least one hour. Target structures were purified from excess AuNRs using gel electrophoresis (0.5% agarose in 13 mM MgCl_2_, 90 V, 2 h), extracted, and filtered (Freeze-n-Squeeze, BioRad). The purified DNA origami nanostructures were imaged with TEM using protocols reported elsewhere (*80*) and stored at 4 °C in 12 mM MgCl_2_ and 0.5× TE.

### Substrate preparation and encapsulation

Substrates were fabricated by e-beam evaporation of 1.5 nm Ti followed by 10 nm Au on a clean #1.5H coverslip. Absorbance of AuNR stock and transparency of the gold film are shown in figure S11. The substrates were coated with a self-assembled monolayer of mercaptohexanol (MCH) and thiolated DNA. 100 µM thiolated DNA (5’-thiol-TCTGTCTGGTCTGTCTG-3’) was incubated with a 10-fold excess of TCEP for 30 minutes. MCH was added, and the solution was diluted with pure water to achieve 5 µM DNA concentration and a 200:1 MCH:DNA molar ratio. An adhesive spacer was attached to the gold substrate, and DNA+MCH was incubated on the gold for approximately 12 hours. After incubation, the surface was washed with pure water and dried with N_2_ gas. Buffer was pipetted into the spacer cavity, and 10 µL of the AuNR-functionalized DNA origami (50-500 pM concentration) was added and incubated for 30 minutes, after which the chamber was washed with buffer. An SEM micrograph of a representative film with attached AuNR-functionalized DNA origami reveals randomly distributed AuNRs (figure S15). Chambers were encapsulated using ITO-coated coverslips (22 mm × 26 mm, Diamond Coatings LTD, UK) mounted on a slide (25 mm × 75 mm × 1 mm) with NOA-61 adhesive (figure S13).

### Dark-field optical microscopy

The samples were imaged in a microscope (Olympus BX-51) with a motorized XYZ stage (Marzhauser Wetzlar, Tango) and stage insert (Marzhauser Wetzlar, S2900254). Light from a 150 W quartz halogen lamp (Fiber-Lite DC-950) or a 300 W xenon lamp (Asahi MAX 351, VIS module) was coupled through a liquid light guide (Newport 77634) to an oil-immersion condenser (Cytoviva Enhanced Darkfield Illuminator, NA 1.4-1.2). Scattered light was collected by an oil immersion objective (Olympus UPLFLN60XOI or PLCN100XOI-1-7) with NA 0.6 and imaged onto a sensor (Sony IMX420 7.06 MP, Pixelink M7-CYL, mono/color). For AuNBP measurements, we used the mono camera without the near-IR cutoff. For ensemble dark-field spectroscopy, we used an Olympus MPLN20XBD dry objective and used a series of lenses to focus light to a fiber-coupled (Thorlabs M92L01, F110SMA-780) spectrometer (OceanOptics FLAME-S-UV-VIS-ES). For high-speed measurements, illumination was from a 300 W xenon lamp (Asahi MAX 303, VIS module), we used lower magnification dry objectives (Olympus, MPLN20XBD, Olympus LPLN40X), and the camera (Phantom v1612) was coupled to the microscope camera port.

### Single-molecule detection experiments

Sample chambers were fabricated with inlet and outlet channels for buffer exchange (see supporting information). Prior to introducing NeutrAvidin, a cleaning procedure was followed to electrically desorb weakly-bound structures from the substrate and remove unbound structures, which contribute to background noise and drift, from the cell (*31*). In this procedure, the sample chamber was flushed with 2 mM MgCl_2_ 20 mM Tris (pH 7.8) buffer using a syringe pump at a flow rate of 200 µL/min while applying -0.6 V to the Au substrate. The illumination was provided by a dry condenser (Olympus U-DCD, NA=0.8-0.92) and the sample was imaged with a 20× objective (NA 0.4) onto an 800 × 800 pixel area on the camera sensor.

## Acknowledgments

We thank Arttu Lehtonen, Jacky Loo, and Anni Lindfors for contributions to initial work on this project and lab training. We acknowledge facilities and support from Otaniemi research infrastructure for Micro and Nanotechnologies (OtaNano). The authors thank Matti Hokkanen from Aalto Nanofab for process support, as well as Jani Seitsonen, Hua Jiang, and Aalto Nanomicroscopy Center for electron microscopy support. We thank Maxime Fauconnier and Heikki Nieminen for the high-speed camera. We thank Guillermo Acuna for discussions related to Stokes shifted photoluminescence measurements. ChatGPT was used to proofread the manuscript and translate pseudocode into source code for data analysis and modeling.

## Author contributions

Conceptualization: AbK, EK, KT, AnK. Methodology: AbK, EK, TL, LG, EH, VJ, PB, XP, KT, AnK. Investigation: AbK, EK, LG, PB, XP. Visualization: AbK, EK. Supervision: AnK, KT. Writing-original draft: AbK. Writing-reviewing & editing: All authors.

## Supplementary materials

Supplementary Text Figures S1 to S20 Tables S1 to S13

Captions for Movies S1 to S4 References (*80–82*)

Movies S1-S4

## References and Notes

1. G. M. Whitesides, B. Grzybowski, Self-Assembly at All Scales. Science 295 (5564), 2418–2421 (2002).

2. J. J. Funke, H. Dietz, Placing molecules with Bohr radius resolution using DNA origami. Nature Nanotechnology 11 (1), 47–52 (2016).

3. A. Kuzyk, R. Jungmann, G. P. Acuna, N. Liu, DNA Origami Route for Nanophotonics. ACS Photonics 5 (4), 1151–1163 (2018).

4. S. Dey, et al., DNA origami. Nature Reviews Methods Primers 1 (1), 13 (2021).

5. E.-M. Roller, C. Argyropoulos, A. Högele, T. Liedl, M. Pilo-Pais, Plasmon–Exciton Coupling Using DNA Templates. Nano Letters 16 (9), 5962–5966 (2016).

6. N. Liu, T. Liedl, DNA-Assembled Advanced Plasmonic Architectures. Chemical Reviews 118 (6), 3032–3053 (2018).

7. Q.-Y. Lin, et al., Building superlattices from individual nanoparticles via template-confined DNA-mediated assembly. Science 359 (6376), 669–672 (2018).

8. A. Gopinath, et al., Absolute and arbitrary orientation of single-molecule shapes. Science 371 (6531), eabd6179 (2021).

9. C. Sikeler, F. Haslinger, I. V. Martynenko, T. Liedl, DNA Origami-Directed Self-Assembly of Gold Nanospheres for Plasmonic Metasurfaces. Advanced Functional Materials 34 (42), 2404766 (2024).

10. H. Ramezani, H. Dietz, Building machines with DNA molecules. Nature Reviews Genetics 21 (1), 5–26 (2020).

11. M. DeLuca, Z. Shi, C. E. Castro, G. Arya, Dynamic DNA nanotechnology: toward functional nanoscale devices. Nanoscale Horizons 5 (2), 182–201 (2020).

12. S. Nummelin, et al., Robotic DNA Nanostructures. ACS Synthetic Biology 9 (8), 1923–1940 (2020).

13. Y. Mao, et al., Alternating-electric-field-enhanced reversible switching of DNA nanocontainers with pH. Nucleic Acids Research 35 (5), e33 (2007).

14. A. Kuzyk, et al., Reconfigurable 3D plasmonic metamolecules. Nature Materials 13 (9), 862– 866 (2014).

15. C. Zhou, X. Duan, N. Liu, A plasmonic nanorod that walks on DNA origami. Nature Commu- nications 6 (1), 8102 (2015).

16. E. Benson, R. C. Marzo, J. Bath, A. J. Turberfield, A DNA molecular printer capable of programmable positioning and patterning in two dimensions. Science Robotics 7 (65), eabn5459 (2022).

17. M. Centola, et al., A rhythmically pulsing leaf-spring DNA-origami nanoengine that drives a passive follower. Nature Nanotechnology 19 (2), 226–236 (2024).

18. K. Wang, et al., Control and synchronization of rapid nanoscale DNA heat engine by local heating. Science Advances 11 (31), eadx6316 (2025).

19. A. Kuzyk, et al., A light-driven three-dimensional plasmonic nanosystem that translates molec- ular motion into reversible chiroptical function. Nature Communications 7 (1), 10591 (2016).

20. J. Ryssy, et al., DNA-Engineered Hydrogels with Light-Adaptive Plasmonic Responses. Ad- vanced Functional Materials 32 (37), 2201249 (2022).

21. M. Lin, et al., A magnetically powered nanomachine with a DNA clutch. Nature Nanotechnol- ogy 19 (5), 646–651 (2024).

22. L. J. K. Weiß, et al., Magnetic DNA Origami Nanorotors. Advanced Materials 38 (52), e74245 (2026).

23. E. Kopperger, et al., A self-assembled nanoscale robotic arm controlled by electric fields. Science 359 (6373), 296–301 (2018).

24. F. Kroener, A. Heerwig, W. Kaiser, M. Mertig, U. Rant, Electrical Actuation of a DNA Origami Nanolever on an Electrode. Journal of the American Chemical Society 139 (46), 16510–16513 (2017).

25. F. Kroener, L. Traxler, A. Heerwig, U. Rant, M. Mertig, Magnesium-Dependent Electrical Actuation and Stability of DNA Origami Rods. ACS Applied Materials & Interfaces 11 (2), 2295–2301 (2019).

26. F. Rothfischer, M. Vogt, E. Kopperger, U. Gerland, F. C. Simmel, From Brownian to Determin- istic Motor Movement in a DNA-Based Molecular Rotor. Nano Letters 24 (17), 5224–5230 (2024).

27. F. Rothfischer, et al., A high-endurance DNA origami snap-through switch for functional nanoscale control. Science Robotics 11 (115), eaec7796 (2026).

28. U. Rant, et al., Dynamic Electrical Switching of DNA Layers on a Metal Surface. Nano Letters 4 (12), 2441–2445 (2004).

29. U. Rant, et al., Electrical manipulation of oligonucleotides grafted to charged surfaces. Organic & Biomolecular Chemistry 4 (18), 3448 (2006).

30. A. Langer, W. Kaiser, M. Svejda, P. Schwertler, U. Rant, Molecular Dynamics of DNA–Protein Conjugates on Electrified Surfaces: Solutions to the Drift-Diffusion Equation. The Journal of Physical Chemistry B 118 (2), 597–607 (2014).

31. U. Rant, et al., Switchable DNA interfaces for the highly sensitive detection of label-free DNA targets. Proceedings of the National Academy of Sciences 104 (44), 17364–17369 (2007).

32. U. Rant, et al., Detection and Size Analysis of Proteins with Switchable DNA Layers. Nano Letters 9 (4), 1290–1295 (2009).

33. J. Knezevic, et al., Quantitation of Affinity, Avidity, and Binding Kinetics of Protein Analytes with a Dynamically Switchable Biosurface. Journal of the American Chemical Society 134 (37), 15225–15228 (2012).

34. A. Langer, et al., Protein analysis by time-resolved measurements with an electro-switchable DNA chip. Nature Communications 4 (1), 2099 (2013).

35. P. Porragas Paseiro, et al., A protein friction biosensor for screening binding-induced confor- mational changes. ChemRxiv 2026 (0617).

36. W.-S. Chang, J. W. Ha, L. S. Slaughter, S. Link, Plasmonic nanorod absorbers as orientation sensors. Proceedings of the National Academy of Sciences 107 (7), 2781–2786 (2010).

37. S. Biswas, D. Nepal, K. Park, R. A. Vaia, Orientation Sensing with Color Using Plasmonic Gold Nanorods and Assemblies. The Journal of Physical Chemistry Letters 3 (18), 2568–2574 (2012).

38. K. Chaudhari, T. Pradeep, Spatiotemporal mapping of three dimensional rotational dynamics of single ultrasmall gold nanorods. Scientific Reports 4 (1), 5948 (2014).

39. Z. J. O’Dell, M. Knobeloch, S. E. Skrabalak, K. A. Willets, High-Throughput All-Optical Determination of Nanorod Size and Orientation. Nano Letters 24 (24), 7269–7275 (2024).

40. Y. Sekizawa, et al., Dynamic Orientation Control of Gold Nanorods in Polymer Brushes by Their Thickness Changes for Plasmon Switching. Advanced Materials Interfaces 11 (11), 2301066 (2024).

41. S. Nakamura, DNA-based arrangement and assembly of gold nanorods. Polymer Journal 57, 1323–1330 (2025).

42. A. K. Adamczyk, et al., DNA Self-Assembly of Single Molecules with Deterministic Position and Orientation. ACS Nano 16 (10), 16924–16931 (2022).

43. A. Xu, et al., DNA origami: The bridge from bottom to top. MRS Bulletin 42 (12), 943–950 (2017).

44. A. Kuzyk, M. J. Urban, A. Idili, F. Ricci, N. Liu, Selective control of reconfigurable chiral plasmonic metamolecules. Science Advances 3 (4), e1602803 (2017).

45. P. Zhan, et al., DNA-assembled nanoarchitectures with multiple components in regulated and coordinated motion. Science Advances 5 (11), eaax6023 (2019).

46. T. Gerling, M. Kube, B. Kick, H. Dietz, Sequence-programmable covalent bonding of designed DNA assemblies. Science Advances 4 (8), eaau1157 (2018).

47. A. Al-Zubeidi, L. A. McCarthy, A. Rafiei-Miandashti, T. S. Heiderscheit, S. Link, Single- particle scattering spectroscopy: fundamentals and applications. Nanophotonics 10 (6), 1621– 1655 (2021).

48. J. J. Mock, et al., Distance-Dependent Plasmon Resonant Coupling between a Gold Nanopar- ticle and Gold Film. Nano letters 8 (8), 2245–2252 (2008).

49. J. W. Ha, K. Marchuk, N. Fang, Focused Orientation and Position Imaging (FOPI) of Single Anisotropic Plasmonic Nanoparticles by Total Internal Reflection Scattering Microscopy. Nano Letters 12 (8), 4282–4288 (2012).

50. Y.-Y. Cai, et al., Photoluminescence of Gold Nanorods: Purcell Effect Enhanced Emission from Hot Carriers. ACS Nano 12 (2), 976–985 (2018).

51. Q. Ke, L. Chen, B. Fang, Y. Chen, W. Zhang, Simulating electric field intensity distribution of LSPR based on gold nanobipyramids. Materials Today Communications 26, 101953 (2021).

52. W. Rao, Q. Li, Y. Wang, T. Li, L. Wu, Comparison of Photoluminescence Quantum Yield of Single Gold Nanobipyramids and Gold Nanorods. ACS Nano 9 (3), 2783–2791 (2015).

53. C. Kaur, V. Kaur, S. Rai, M. Sharma, T. Sen, Selective recognition of the amyloid marker single thioflavin T using DNA origami-based gold nanobipyramid nanoantennas. Nanoscale 15 (13), 6170–6178 (2023).

54. R. Zhang, L. Li, Plasmon-assisted and electrostatic-driven photocatalysis at the sharp tips of au nano-bipyramids in aqueous phase. Spectrochimica Acta Part A: Molecular and Biomolecular Spectroscopy 364, 128650 (2027).

55. M. Vogt, et al., Electrokinetic Torque Generation by DNA Nanorobotic Arms Studied via Single-Molecule Fluctuation Analysis. The Journal of Physical Chemistry B 127 (50), 10710– 10722 (2023).

56. M. M. A. Al Hussain, et al., Active Plasmonic Surfaces via Electrically Driven Actuation of DNA-Tethered Nanoparticles. ACS Nano 20 (24), 17663–17673 (2026).

57. L. K. Bruetzel, P. U. Walker, T. Gerling, H. Dietz, J. Lipfert, Time-Resolved Small-Angle X-ray Scattering Reveals Millisecond Transitions of a DNA Origami Switch. Nano Letters 18 (4), 2672–2676 (2018).

58. L. Grabenhorst, et al., Engineering modular and tunable single-molecule sensors by decoupling sensing from signal output. Nature Nanotechnology 20 (2), 303–310 (2025).

59. P. C. Nickels, et al., Molecular force spectroscopy with a DNA origami–based nanoscopic force clamp. Science 354 (6310), 305–307 (2016).

60. V. Curcio, L. A. Alemán-Castaneda, T. G. Brown, S. Brasselet, M. A. Alonso, Birefringent Fourier filtering for single molecule coordinate and height super-resolution imaging with dithering and orientation. Nature Communications 11 (1), 5307 (2020).

61. K. Hubner, et al., Directing Single-Molecule Emission with DNA Origami-Assembled Optical Antennas. Nano Letters 19 (9), 6629–6634 (2019).

62. C. Chen, et al., Ultrafast dense DNA functionalization of quantum dots and rods for scalable 2D array fabrication with nanoscale precision. Science Advances 9 (32), eadh8508 (2023).

63. E. Weinreb, et al., Enzymes as viscoelastic catalytic machines. Nature Physics 21 (5), 787–798 (2025).

64. Y. Huang, et al., Measuring the Affinities of RNA and DNA Aptamers with DNA Origami- Based Chiral Plasmonic Probes. Analytical Chemistry 94 (50), 17577–17586 (2022).

65. B.-j. Jeon, et al., Modular DNA origami–based electrochemical detection of DNA and proteins. Proceedings of the National Academy of Sciences 122 (1), e2311279121 (2025).

66. T. Liedl, B. Högberg, J. Tytell, D. E. Ingber, W. M. Shih, Self-assembly of 3D prestressed tensegrity structures from DNA. Nature nanotechnology 5 (7), 520–524 (2010).

67. M. Vogt, et al., Storage of mechanical energy in DNA nanorobotics using molecular torsion springs. Nature Physics 19 (5), 741–751 (2023).

68. M. B. Scheible, G. Pardatscher, A. Kuzyk, F. C. Simmel, Single Molecule Characterization of DNA Binding and Strand Displacement Reactions on Lithographic DNA Origami Microarrays. Nano Letters 14 (3), 1627–1633 (2014).

69. I. V. Martynenko, et al., Site-directed placement of three-dimensional DNA origami. Nature Nanotechnology 18 (12), 1456–1462 (2023).

70. S. M. Douglas, et al., Rapid prototyping of 3D DNA-origami shapes with caDNAno. Nucleic Acids Research 37 (15), 5001–5006 (2009).

71. D. Doty, B. L. Lee, T. Stérin, scadnano: A browser-based, scriptable tool for designing DNA nanostructures, in DNA 2020: Proceedings of the 26th International Meeting on DNA Com- puting and Molecular Programming, C. Geary, M. J. Patitz, Eds. (Dagstuhl, Germany), vol. 174 of *Leibniz International Proceedings in Informatics (LIPIcs)* (2020), pp. 9:1–9:17.

72. J. M. Majikes, J. A. Liddle, DNA Origami Design: A How-To Tutorial. Journal of Research of the National Institute of Standards and Technology 126, 126001 (2021).

73. T. Aksel, E. J. Navarro, N. Fong, S. M. Douglas, Design principles for accurate folding of DNA origami. Proceedings of the National Academy of Sciences 121 (48), e2406769121 (2024).

74. E. Stahl, T. G. Martin, F. Praetorius, H. Dietz, Facile and Scalable Preparation of Pure and Dense DNA Origami Solutions. Angewandte Chemie International Edition 53 (47), 12735– 12740 (2014).

75. X. Ye, et al., Improved Size-Tunable Synthesis of Monodisperse Gold Nanorods through the Use of Aromatic Additives. ACS Nano 6 (3), 2804–2817 (2012).

76. A. Sánchez-Iglesias, et al., High-Yield Seeded Growth of Monodisperse Pentatwinned Gold Nanoparticles through Thermally Induced Seed Twinning. Journal of the American Chemical Society 139 (1), 107–110 (2017).

77. A. Sánchez-Iglesias, M. Grzelczak, Expanding Chemical Space in the Synthesis of Gold Bipyramids. Small 21 (2), 2407735 (2025).

78. G. González-Rubio, et al., Disconnecting Symmetry Breaking from Seeded Growth for the Reproducible Synthesis of High Quality Gold Nanorods. ACS Nano 13 (4), 4424–4435 (2019).

79. B. Liu, J. Liu, Freezing Directed Construction of Bio/Nano Interfaces: Reagentless Conjugation, Denser Spherical Nucleic Acids, and Better Nanoflares. Journal of the American Chemical Society 139 (28), 9471–9474 (2017).

80. A. Karthick Natarajan, J. Ryssy, A. Kuzyk, A DNA origami-based device for investigating DNA bending proteins by transmission electron microscopy. Nanoscale 15 (7), 3212–3218 (2023).

81. T.-T. Châu, G. Zocchi, The Debye Layer as a Transmission Line in the 4 Hz–100 kHz Frequency Range. The Journal of Physical Chemistry B 129 (26), 6694–6700 (2025).

82. V. Holubec, K. Kroy, S. Steffenoni, Physically consistent numerical solver for time-dependent Fokker-Planck equations. *Phys*. Rev. E 99, 032117 (2019).

