## Supplementary Material for "Electrically actuated DNA origami-based plasmonic switch"

### Supplementary Materials for
### Electrically actuated DNA origami-based plasmonic switch


Abraham Kipnis, Elsa Kankkunen, Luis G. García-Arísco, Taru Lautamatti,
Elina Heikkilä, Anurit Dey, Pierre Bléteau, Ville Jokinen, Xuan-Hung Pham,
Kosti Tapio, Francisco Bevilacqua, Luis M. Liz-Marzán, Anton Kuzyk

*Corresponding author. Email: abraham.kipnis@aalto.fi, anton.kuzyk@aalto.fi


**This PDF file includes:**

Supplementary Text

Figures S1 to S20

Tables S1 to S13

Captions for Movies S1 to S4

### Supplementary Text

#### AuNR photoluminescence measurements

For photoluminescence switching measurements, we encapsulated the sample as shown in figure S13; the sample was then imaged using a custom fluorescence setup built around an Olympus IX83 inverted microscope. Illumination was provided by a 640 nm laser (Oxxius LPX-640L-500), filtered (Thorlabs, Filter BP 640 nm x 10 nm OD4 12.5 mm), expanded with a beam expander (Thorlabs GBE05-A) and a Pi-shaper (6_6 series, AdlOptica GmbH), focused at the back focal plane of the microscope, and sent through a dichroic beamsplitter (Chroma 532-640 dual band set) to the objective. We used a 60× NA 1.42 oil immersion objective (UPLXAPO60XO) and immersion oil (Olympus F30CC) between the objective and the sample. This illuminates an approximately 50 µm radius circle on the substrate (area 7853 $µm^2$). The power delivered to the sample plane was measured using a slide power sensor (Thorlabs P100D and S170C). A CMOS camera (Hamamatsu ORCA-Fusion BT) was used to measure the photoluminescence during the switching from the voltage source (figure S8). Measurements of a single switching spot were made with increasing excitation laser powers. The background signal was taken from a blank $7 \times 7$ pixel area with no particles and which did not exhibit switching signal when driven by the electric field.

#### Gold nanobipyramid switching

For the fabrication of the gold nanobipyramid (AuNBPs) functionalized structures, we carried out the same protocol as for the AuNR-functionalized structures (i.e., we used the freezing method for AuNBP-DNA functionalization, purified from excess DNA by centrifugation, then annealed an excess of DNA-functionalized AuNBPs with DNA origami at 40 °C). For immobilization of AuNBP DNA origami devices onto the substrate, we did not gel purify the sample first but deposited the unpurified sample directly onto the substrate. Then, we washed with the actuation buffer (12 mM $MgCl_2$, 0.5× TE) for about 10 minutes while applying -500 mV to the substrate to remove weakly bound structures and excess AuNBPs.

#### Sample encapsulation and flow chamber assembly

Electrical contacts are made to the Au and ITO using copper tape (3M 1181), silver paste (MG Chemicals 8331D) and 28AWG wire. (figure S13) To fabricate chambers for in-situ buffer exchange (figure S14), we used a diamond bit rotary tool to etch channels (approximately 250-500 µm × 1 mm × 2 cm) into the carrier slide. Then, we bonded a 25 mm × 50 mm × 170 µm cover glass to the carrier slide over the channels with NOA-61 adhesive (UV cured), ensuring the channels were not filled with adhesive. We bonded the ITO-coated coverslip to the cover glass (using NOA-61, UV cured) as the top layer and then drilled inlet and outlet holes using diamond-coated bits. Finally, we plasma-bonded (PIE Scientific TG100) pre-cured PDMS blocks with pre-punched holes (WellTech, RapidCore, diameter 1.0 µm) to the carrier glass. As inlets to the PDMS holes, we used PTFE dispensing needles with a Luer connection (McMaster-Carr, 75175A692). Voltage was applied between electrodes using a USB wavefunction generator (Analog Discovery 3, Digilent).

#### Substrate fabrication for correlative SEM

For correlative optical-SEM images, we etched alignment marks in thin fused silica before Ti/Au thin film deposition. 100 mm double-sided polished, 200 µm fused silica (MicroChemicals GmBH, JGS-2) wafers were HMDS primed (YES-5 Vapor Prime Oven), and photoresist (AZ 5214E, MicroChemicals GmBH) was spun at 4000 RPM to achieve a 1.4 µm thick film. We used a maskless aligner (Heidelberg Instruments MLA150) with 405 nm 200 $mJ/cm^2$ dose to expose the mark pattern, developed for 60 s in AZ 351 B (MicroChemicals GmBH) and stopped by rinsing with water. We etched the pattern into silica using RIE (Oxford Instruments, Plasmalab 80 Plus) (200 sccm $CHF_3$ flow rate, 20 sccm Ar flow rate, 200 W RF forward power, 3 minutes, approximately 90 nm etch depth as confirmed by AFM) and removed the photoresist by sonicating in acetone and washing with IPA/DIW before depositing 1.5 nm Ti and 10 nm Au. The wafer was diced into 25 mm × 50 mm chips using a dicing saw (DAD3220, Disco).

Thin PDMS spacer was fabricated by running a polymer growth RIE recipe to grow hydrophobic fluorocarbon on a silicon wafer. We mixed PDMS base/initiator (Sylgard 184, Dow) in a 10:1 ratio, poured it onto the wafer, spin-coated the layer at 800 RPM, and baked it at 80 °C. We spin-coated and baked twice to achieve PDMS thick enough for manual handling. The PDMS film was detached from the wafer and cut using a blade and a 6 mm hole punch. Due to the increased thickness of the PDMS compared to double-sided adhesive spacers (Grace BioLabs), we used 0.7 mm thick carrier slides (UQG Optics), instead of the typical 1 mm × 25 mm × 75 mm, to remain below the 1.5 mm working distance of the dark-field condenser. In contrast to double-sided adhesives, the PDMS spacer allows for deconstruction of chambers for correlative optical-SEM measurement (see figure S6). During optical measurements where the aim was to carry out correlative SEM, the particles were actuated in pure water to prevent formation of salt crystals during substrate drying. This also ensures that only the most strongly bound particles remain on the substrate for SEM.

##### Drift-diffusion kinetic model of switching

The electric field, as a function of the substrate surface potential and the distance from the substrate, may be obtained from Gouy–Chapman theory, with the Debye length set by the electrolyte’s ionic strength. The electrostatic free energy $G(\theta)$, where $\theta$ is the angle between the rod and the substrate, is computed by integrating the interaction of the DNA origami charges with the electrostatic potential along the length of the structure: $G(\theta) = \int_0^L \lambda(l)V(z(l,\theta))dl$, where $L$ is the length of the DNA origami and $\lambda(l)$ is its linear charge density, assumed to be uniform. Earlier work attaches DNA structures to the substrate through a single double-stranded DNA linker. (*24, 28, 30, 32–35*) This coupling produces azimuthal symmetry in the energy landscape, and the associated entropy favors configurations where DNA lies flat on the substrate. In contrast, AuNR-DO have six staple extensions that hybridize to DNA strands on the gold surface, eliminating the azimuthal degree of freedom. $G(\theta)$ is calculated by treating AuNR-DO as a charged rod at an angle $\theta$ with respect to the substrate, with a gap $d$ between the bottom of the rod and the substrate. The potential at a distance $z$ from the electrode is $\phi(z) = \alpha\phi_0 exp(-\lambda_D^{-1}z)$, where $\phi_0$ is the applied potential, $\alpha$ is a phenomenological constant that accounts for the potential drop across the gold-mercaptohexanol layer, (*30*) $\lambda_D = \sqrt{\frac{\epsilon_0\epsilon_r RTI}{F^2}}$ is the Debye length, and $I = \sum_i z_i^2 c_i$ is the ionic strength. We treat double stranded DNA as a linear charge density $\rho = 0.48$ electrons per base pair (screened according to Manning counterion condensation theory in a monovalent electrolyte), and the DNA origami as a 28-helix bundle with 283 base pairs (approximately 96 nm) per helix. The change in free energy, $\Delta G = G(\theta) - G(\theta = 0)$, yields the equilibrium angular distribution by Boltzmann inversion $\rho(\theta) = e^{-\frac{\Delta G}{k_b T}}$. In absence of an external field, using simulation bounds $[0, \pi/2]$, the probability distribution of angles $\rho(\theta)$ is uniform, the expected value of the rod angle $\bar{\theta} = 45\,\text{deg}$, and the system diffuses according to $\frac{\partial \rho(\theta,t)}{\partial t} = D\frac{\partial^2 \rho(\theta,t)}{\partial \theta^2}$, where D ($rad^2/s$) is the rotational diffusion constant. Following a change in electrode potential and neglecting electrode capacitive charging ($< 10$ µs) and Debye layer relaxation ($\approx 1$ ns) which are orders of magnitude faster than the DNA origami motion, (*24, 30, 81*) the relaxation of the ensemble to the new equilibrium probability distribution is governed by the drift–diffusion equation $\frac{\partial \rho(\theta,t)}{\partial t} = D(\frac{\partial^2 \rho(\theta,t)}{\partial \theta^2} + \frac{1}{k_B T}\frac{\partial}{\partial \theta}(\frac{\partial G}{\partial \theta}\rho(\theta,t)))$.

The master equations and time-evolution of the system in 1D were solved using the python package fplanck. (*82*) We used a $\theta$ grid from 0 to $2\pi/3$ with a resolution of $2\pi/600$ and reflecting boundary conditions, along with a time step of 10 µs. The ensemble trajectory of the system from $+v_0$ to $-v_0$ (and vise versa) was calculated using the initial probability distribution from Boltzmann inversion of the free energy at the initial voltage.

##### Single-particle molecular binding detection

We tracked molecular binding with an algorithm that detects sudden changes in the intensity traces of individual particles. A baseline intensity was determined and the oscillation peaks were identified for each particle. An expected peak amplitude was then estimated from preceding oscillations and used as a reference for evaluating subsequent oscillations. A particle was classified as non-actuating when several consecutive oscillation peaks fell below an actuating threshold determined from the expected amplitude. Conversely, particles classified as non-actuating were reclassified as actuating when several consecutive oscillation peaks returned to within the expected amplitude range. An example showing the classification of timeseries data is shown in figure S16.

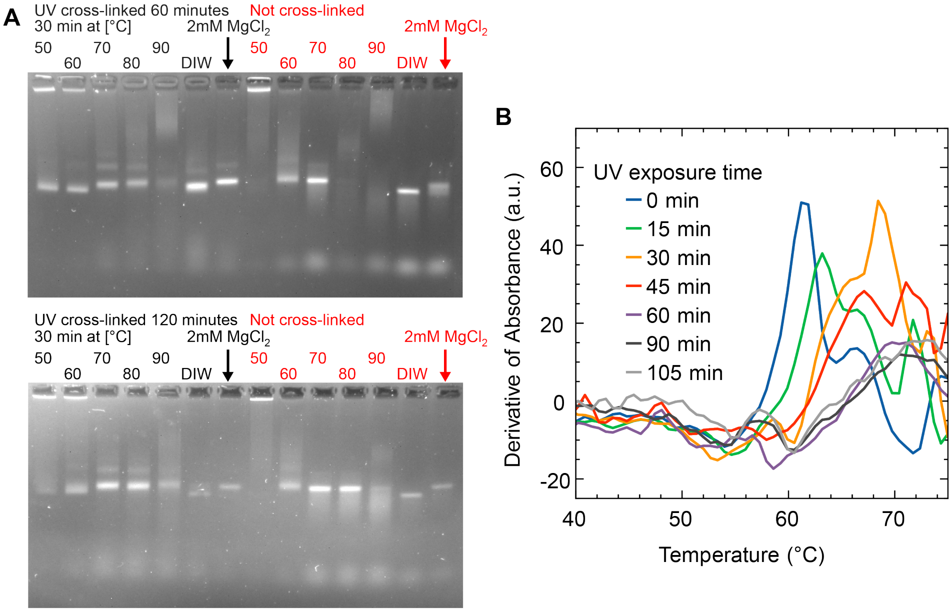


**Figure S1**: **Crosslinking by UV-induced thymine dimerization, effect on DNA origami temperature stability and stability in low-salt buffers.** (**A**) The DNA origami were electrophoresed in 0.5% agarose with Sybr-safe stain at 80 V for 2 hours in 11 mM $MgCl_2$ 0.5× TBE buffer and imaged with a blue light transillluminator (Bio-Rad Molecular Imager Gel Doc XR+). UV-exposed structures (*46*) were heated to 50, 60, 70, 80, or 90 °C for 30 minutes, or exchanged to DIW or 2 mM $MgCl_2$ using a spin-column filter (Amicon 100 kDa). (**B**) qPCR measurement of DNA origami melting temperature after UV exposure. UV-exposed DNA origami (9 nM) and EvaGreen Dye (250 nM) were incubated for 20-30 minutes at room temperature, then subjected to a thermal ramp from 10 °C to 75 °C over 5 hours in a BioRad CFX Connect qPCR device.

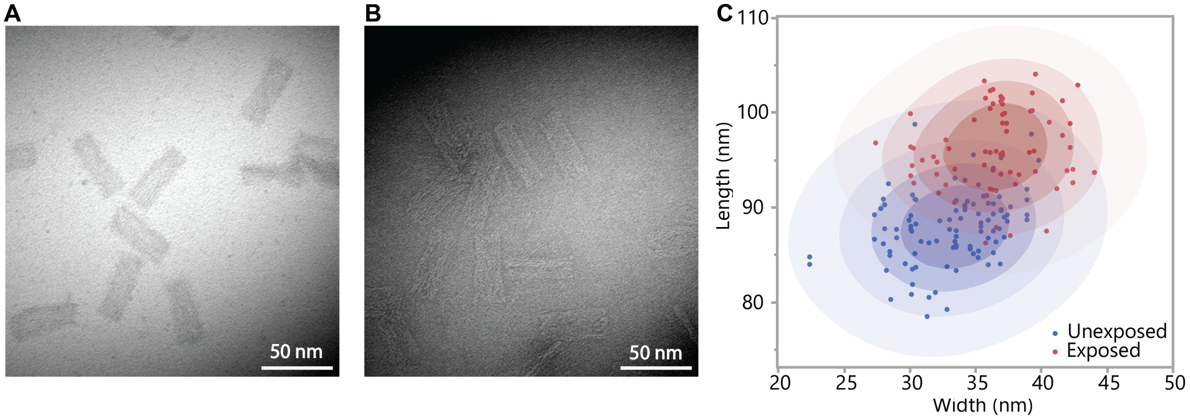


**Figure S2**: **TEM used to compare UV-exposed vs. unexposed DNA origami.** (**A**) Representative negative-stain TEM image of unexposed DNA origami. (**B**) Representative negative-stain TEM image of UV-exposed DNA origami. (**C**) Length and width statistics from TEM micrographs of unexposed (blue) and UV-exposed DNA origami structures. Dimensions were measured manually in ImageJ. Points are individual measurements, the solid colors are nonparametric density estimates of the joint width-height distribution. UV exposure results in swelling of DNA origami structures. N=100 (unexposed), N=75 (UV-exposed).

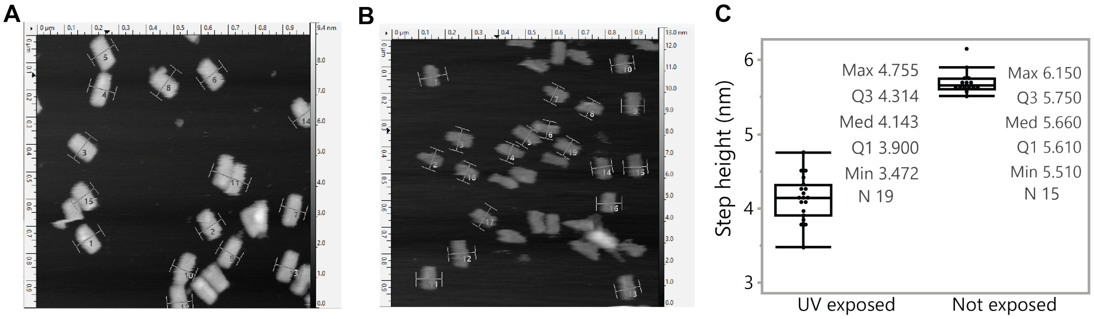


**Figure S3**: **AFM used to compare UV-exposed vs. unexposed DNA origami.** AFM micrographs of (**A**) unexposed and (**B**) UV-exposed DNA origami structures (1.5 hour exposure time) in 0.5× TE 12 mM $MgCl_2$ on freshly-cleaved mica. Measurements were carried out using a Bruker Dimension Icon in PeakForce tapping (ScanAsyst) mode with Scanasyst Fluid AFM tips. (**C**) Statistics of step height measurements from the AFM micrographs in (**A**,**B**).

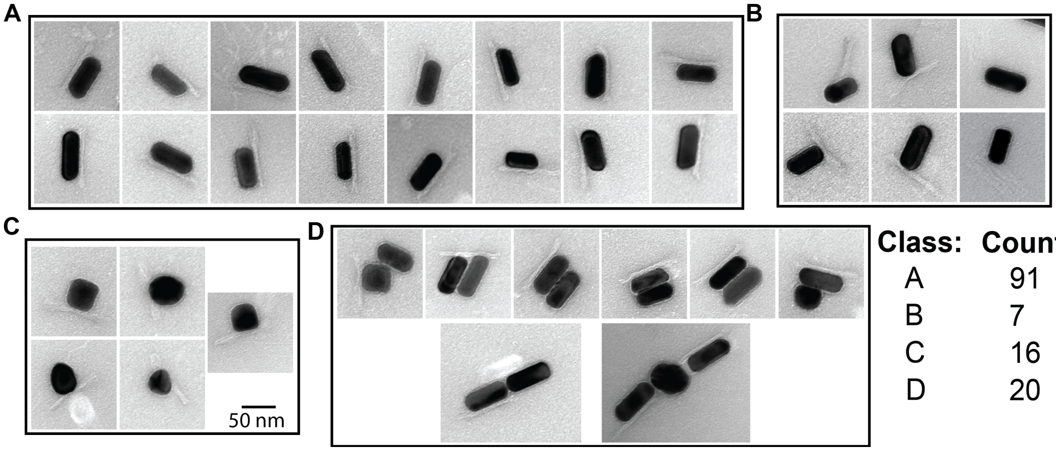


| Class: | Count: | % of total: |
| --- | --- | --- |
| A | 91 | 67.9 |
| B | 7 | 5.2 |
| C | 16 | 11.9 |
| D | 20 | 15.0 |

**Figure S4**: **AuNR functionalized structures classified using TEM.** (**A**) Target structures containing a single AuNR in intended orientation, with the long axis aligned with the DNA origami, (**B**) structures containing a single AuNR oriented off-axis, (**C**) structures containing a single gold nanoparticle, non-rod, and (**D**) structures containing particle aggregates. Estimates for percentages of the total particle population may skew towards off-target structures due to selection bias during TEM imaging.

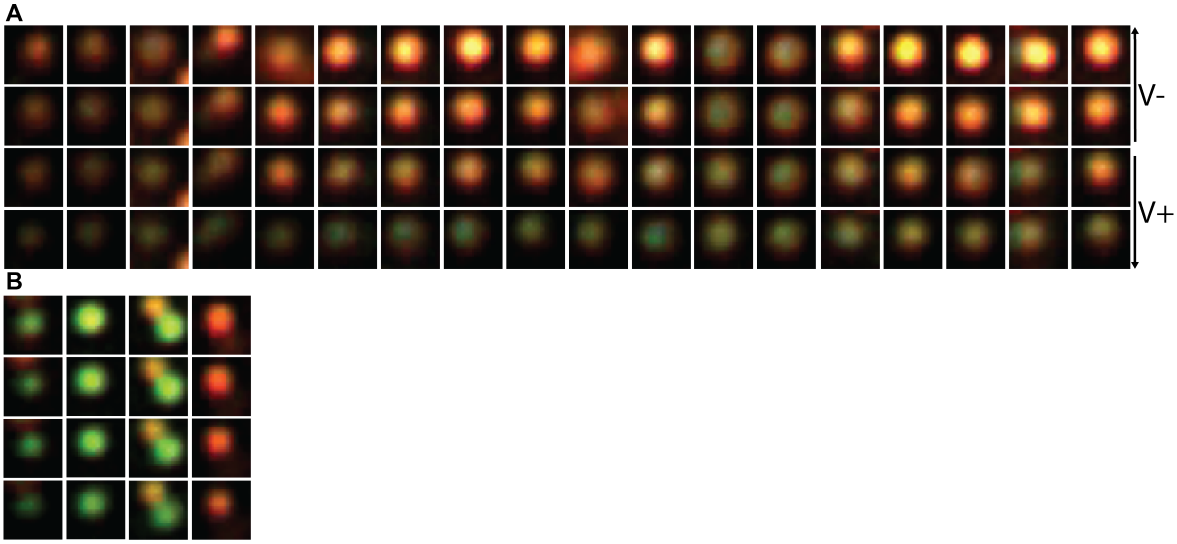


**Figure S5**: **Homogeneous color and intensity response to applied electric potential from various particles.** (**A**) Four different frames from 18 different particles showing an apparent green-red transition during voltage cycling, with varying intensity change. (**B**) Four frames from four different particles showing intensity change during voltage cycling, but no apparent color change. Each region is $1.125 \times 1.125$ $\mu m^2$. Frames were selected for each single particle by sorting the spatially-averaged intensity values to calculate the range of intensity for a given particle and then selecting frames that equally span the intensity range for the given particle.

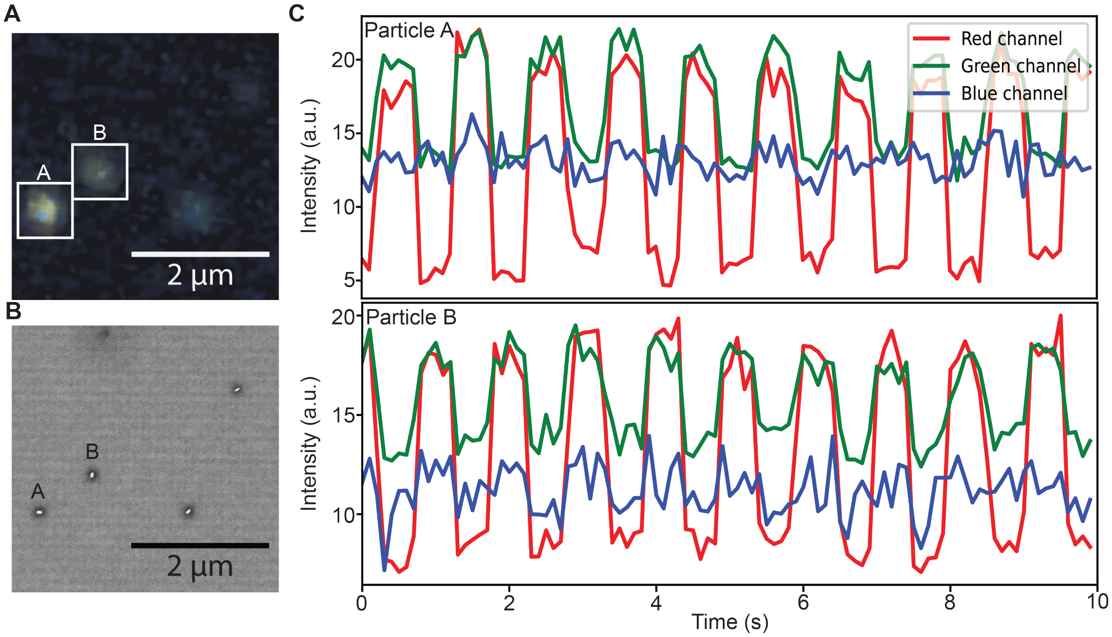


**Figure S6**: **SEM and optical overlay indicate out-of-phase actuation originates from single AuNR-DO.** Overlay between SEM and optical data of gold nanorods actuating out of phase with respect to each other. (**A**) Dark-field microscopy image of four DNA-origami functionalized AuNRs on a 10 nm Au + 1.5 nm Ti film on fused silica substrate with etched alignment marks. (**B**) Scanning electron micrograph of the same region from (a) after chamber deconstruction and substrate drying. (**C**) Red, green and blue channel traces, averaged over the regions marked in (**A**). The two particles are actuating out of phase with each other in the same applied voltage and buffer conditions. 60× objective, 10 frames $s^{-1}$, 100 ms exposure time. Buffer: DIW, applied voltage: ±600 mV, 1 Hz.

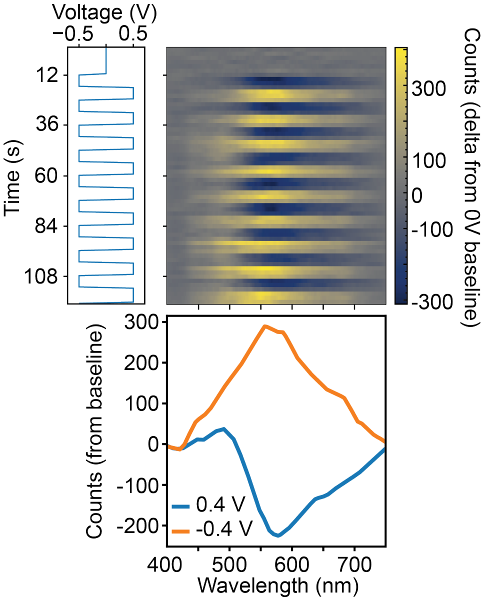


**Figure S7**: **Ensemble dark-field spectroscopy performed on AuNR-DO sample.** Modulation of the spectrum of scattered light from an ensemble of AuNR structures as they are cycled from -0.5 V to 0.5 V with a 12 s period. Data was collected using an OceanOptics Flame S spectrometer. Integration time 2 s. The upper and lower panels share the same x-axis.

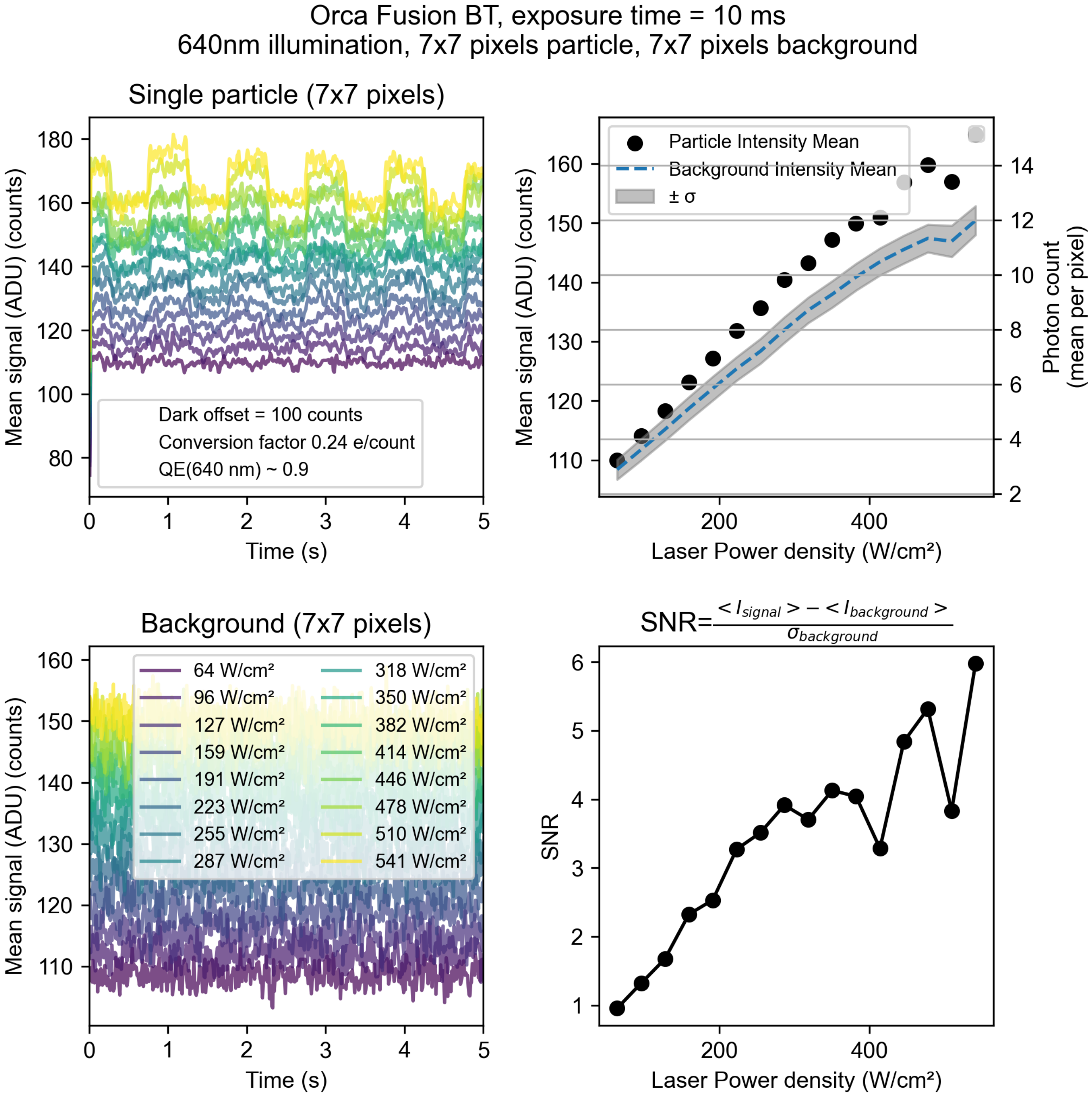


**Figure S8**: **Photoluminescence microscopy signal-to-noise ratio from actuating AuNR.** Calculation of the signal-to-noise ratio for the detection of an actuating AuNR using photoluminescence in an inverted fluorescence microscope. Photon count = (Mean signal (ADU) - Dark offset) / Conversion factor / QE. Nanostructures were actuated with 400 mV peak amplitude square wave at 1 Hz, in 4 mM $MgCl_2$ buffer.

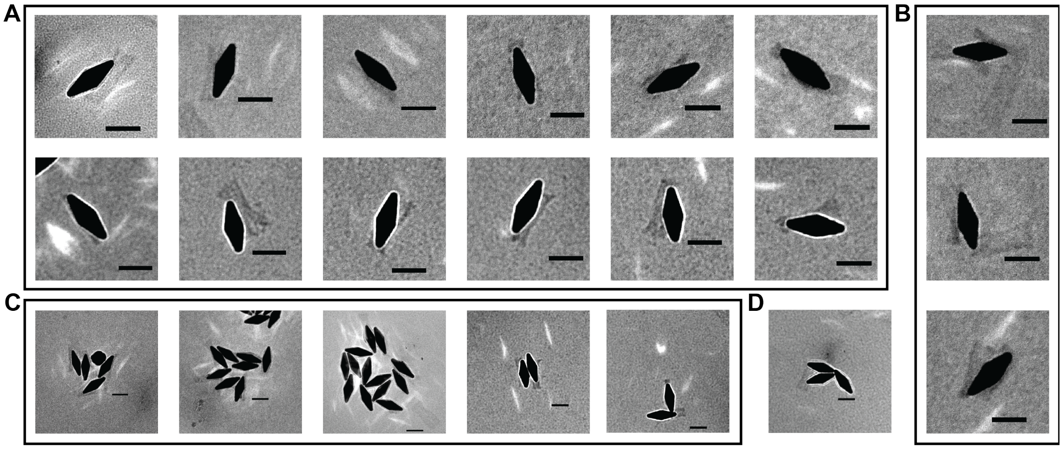


**Figure S9**: **AuNBP-functionalized structures classified using TEM.** We defined four classes: (**A**) target structures containing a single AuNBP in the intended orientation, (**B**) multiple structures sharing a single AuNBP with mixed orientations, (**C**) aggregates containing several origami structures and several nanoparticles, and (**D**) structures containing particle aggregates. Scale bars: 50 nm.

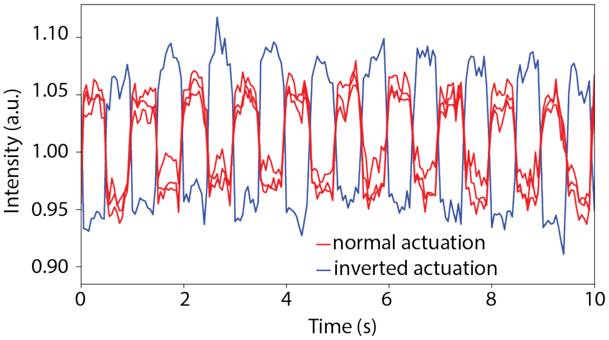


**Figure S10**: **Subset of AuNBP-functionalized structures also exhibit inverted actuation.** Red: normalized scattering signal from three different AuNBPs in response to 600 mV 1 Hz square wave potential in 12 mM $MgCl_2$ 0.5× TE buffer. Blue: signal from an 'inverted' particle on the same substrate, where the phase of the actuation response is shifted 180 degrees with respect to the majority of other particles.

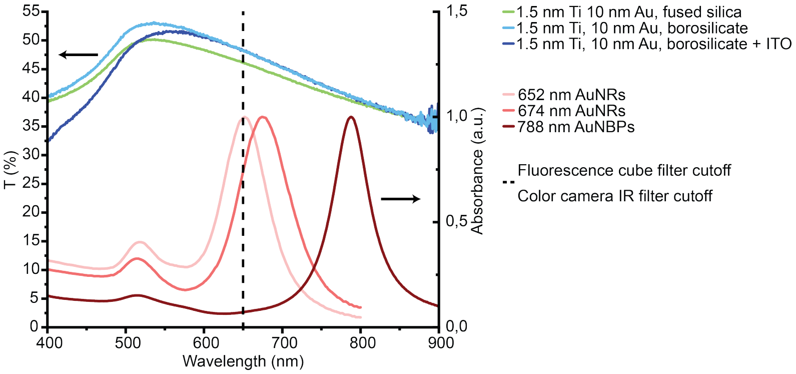


**Figure S11**: **Transmission and absorption spectra of substrate and particles.** Blue, green: transmission spectrum of the gold coated glass substrates, measured using a JASCO UV-Vis spectrophotometer (V-770) with absolute reflectance measurement unit (ARSN-917). Red, pink: Absorbance spectrum of the AuNRs and AuNBPs measured using an Eppendorf BioSpectrometer. The dashed line is the approximate wavelength of the filter cutoff in the Pixelink M7-CYL color camera and the fluorescence microscope 532/640 nm dichroic filter cube.

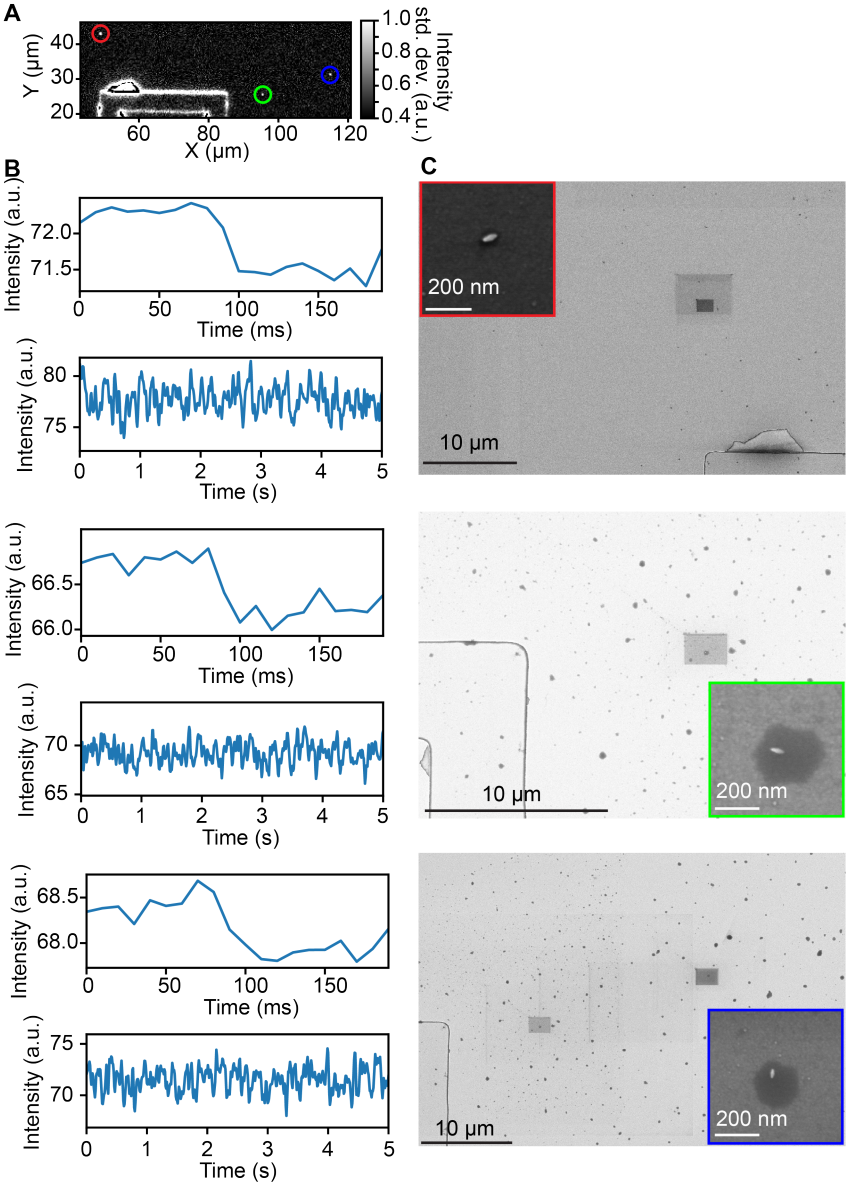


**Figure S12**: **SEM and optical overlay of AuNBP-DO structures**. (**A**) Dark-field microscopy of DO-AuNBP on 10 nm Au + 1.5 nm Ti film on substrate with alignment marks. Particles are circled in red, green and blue. The brightness represents standard deviation of intensity from that pixel over time. Optical data was acquired with a high-speed camera at 100 frames $s^{-1}$ at $100\times$ magnification while actuating the DO-AuNBP with 5 Hz 700 mV square wave in DIW. (**B**) Top: signal averaged over 200 cycles. Bottom: raw signal over 5 s. (**C**) SEM images showing charging from high magnification scan and alignment mark region for correlating with optical image. Insets: high magnification SEM (50kX magnification) of single AuNBPs from (**A**). SEM parameters: 3 kV acceleration voltage, 7 mm working distance.

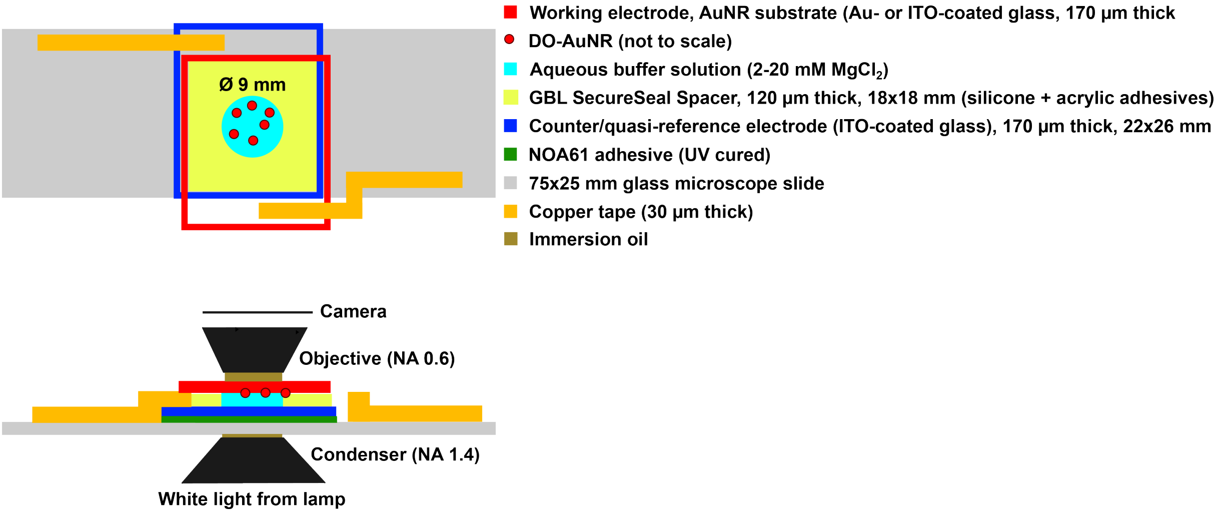


**Figure S13**: **Cell encapsulation enables transmitted dark-field imaging.** Side (top) and top view (bottom) of encapsulated liquid cell. The cell consists of a carrier (1 mm thick, 25 x 75 $mm^2$ glass microscope slide) to which an ITO-coated coverslip (Diamond Coatings) is attached using UV adhesive (NOA-61). Between the ITO-coated coverslip and the Au-coated coverslip is a 120 µm thick double-sided adhesive spacer (9 mm diameter, Grace Bio-labs). Carrier substrates were reused by soaking in acetone to dissolve spacer tape adhesives.

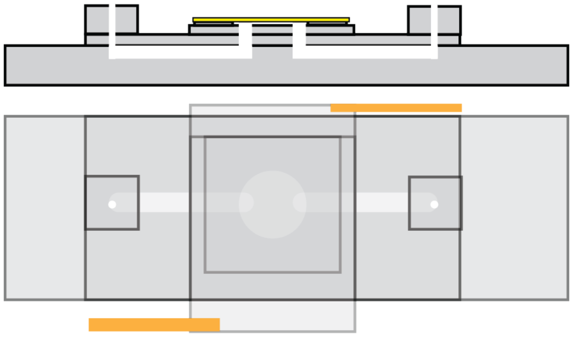

**Figure S14**: **Microfluidic chamber enables in-situ buffer exchange.** Side view (top) and bird-eye view (bottom). Copper tape is shown in orange. Gold-coated substrate is shown in yellow in the side view. For samples where we performed collected correlative optical/SEM data, we used a thin PDMS spacer instead of a double-sided adhesive spacer, which allows us to deconstruct the chamber without using solvents or heavy force.

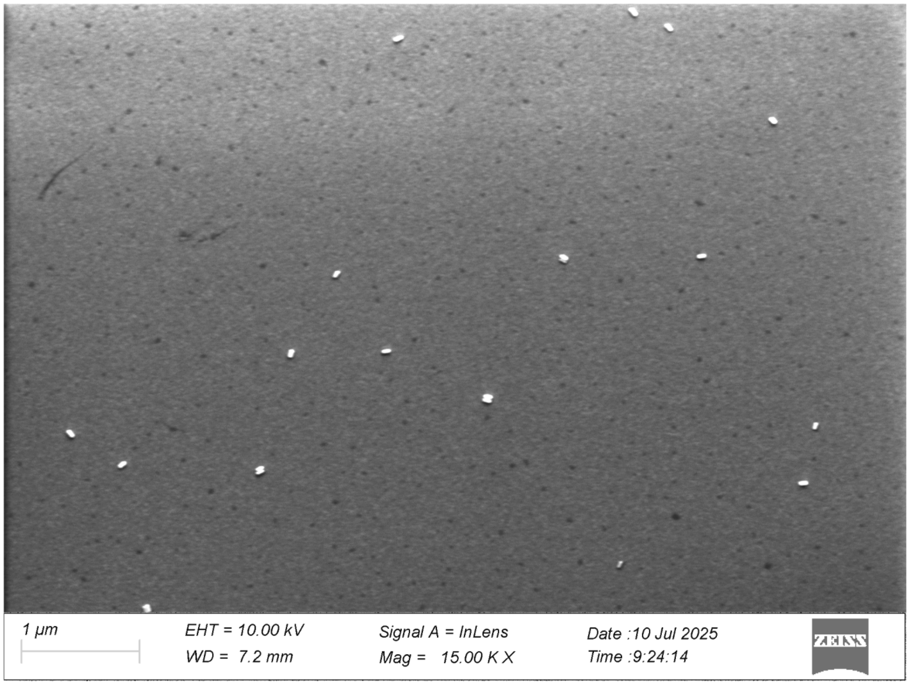


**Figure S15**: **Scanning electron microscopy shows of a representative polycrystalline gold substrate on glass with AuNR-functionalied DNA origami structures.** The nearest neighbor distance between structures is larger than the optical resolution limit $\frac{\lambda}{2NA}$, so they appear as diffraction-limited spots when imaged in the optical microscope. Also observed here are some structures with rod dimers/aggregates and non-rod nanoparticles.

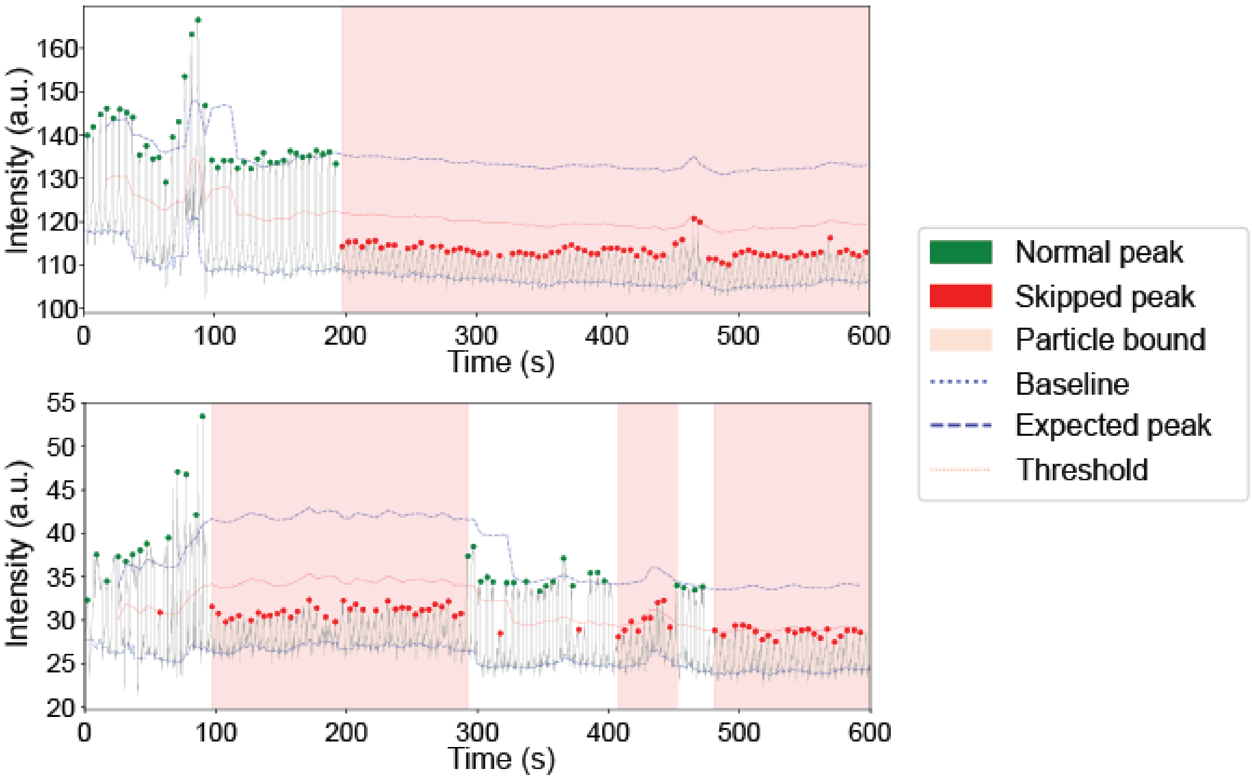


**Figure S16**: **Discrimination between freely actuating and NeutrAvidin bound states.** Example single-particle intensity traces tracked with the described algorithm. Upper trace: after 200 s, the actuating DNA origami structure enters a state where the algorithm determines that NeutrAvidin has bound, and the structure remains in this configuration for the remaining 400 s. Lower trace: The algorithm determines that NeutrAvidin has bound to the device, constraining the actuation. Later, due to an increase in actuation amplitude, the algorithm classifies that an unbinding event has occurred.

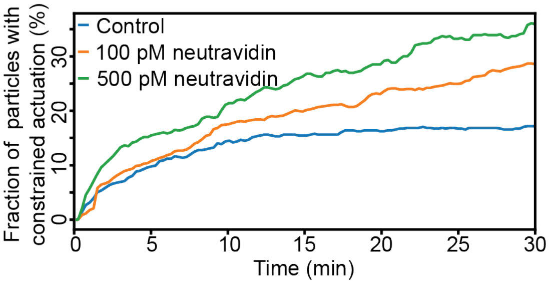


**Figure S17**: **Experiment showing sensitivity to NeutrAvidin concentration.** The fraction of particles in constrained actuation states was tracked over time on three independent samples after injecting either Neutravidin at fixed concentration or a control buffer with no Neutravidin. The number of particles N in each field of view for the experiments was N = 634 (control), N = 962 (100 pM), N = 593 (500 pM).

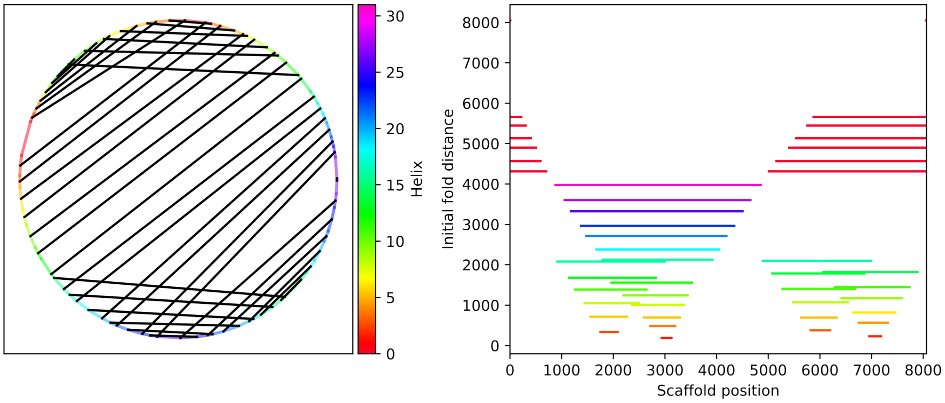


**Figure S18**: **Kinetic traps and cooperativity of scaffold routing.** Analysis of the single-scaffold structure design. Left: the p8064 scaffold is represented by the colored circle, where color represents the helix index in the scadnano design file. The black lines show locations where there are scaffold double crossovers. Black line intersections then represent prototypical ’kinetic traps’ to folding, where a structural reconfiguration must take place for both crossovers to form correctly. The alignment (i.e. parallelism in the above diagram) between scaffold crossovers in proximity results in cooperativity to the folding process, and kinetic traps can be mostly avoided. Right: each horizontal line represents a scaffold crossover, where the horizontal length represents the distance (in base pairs) between the regions of the scaffold on either side of the double crossover. (*72*)

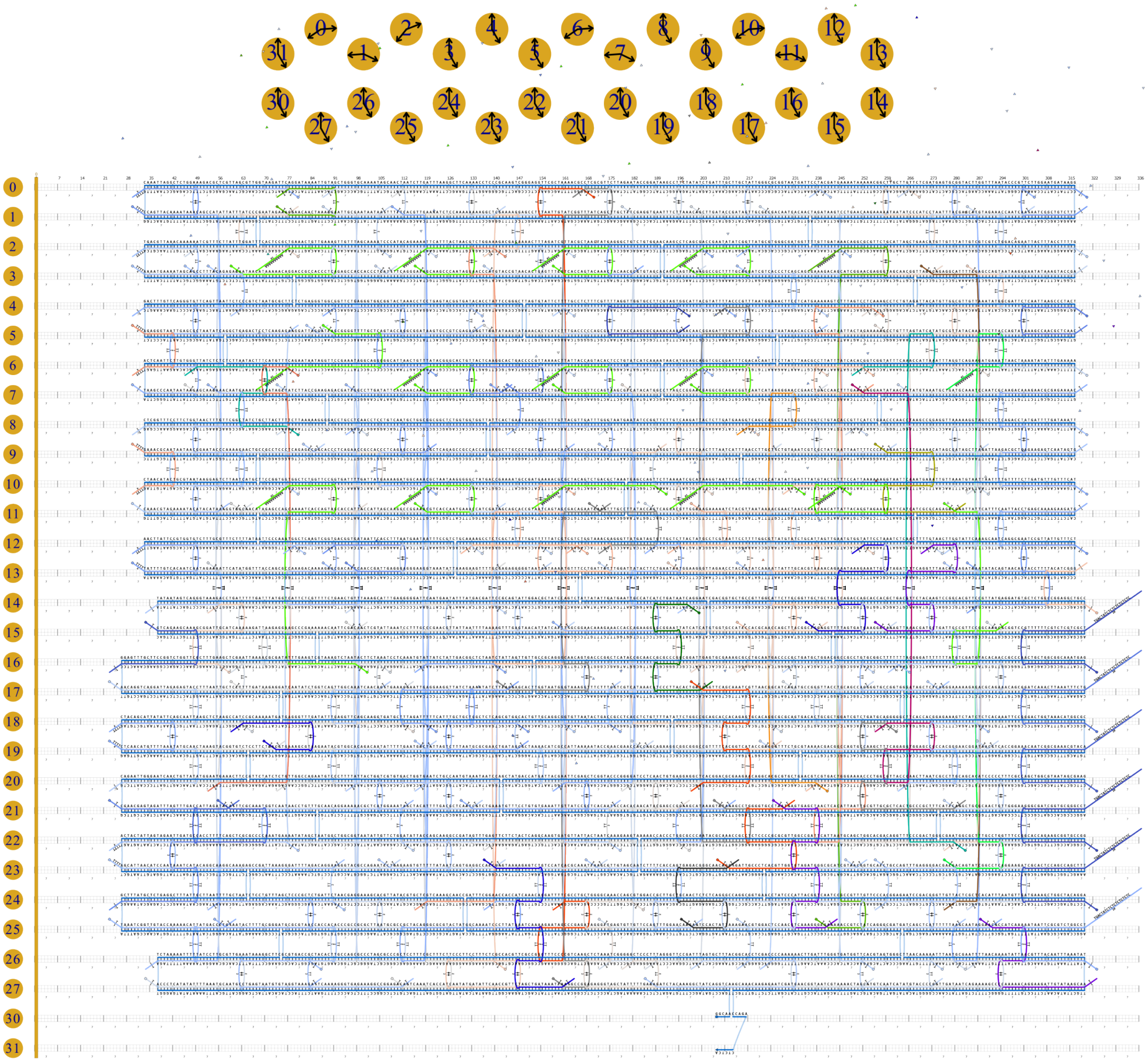



**Figure S19**: **scadnano layout of the hinge design.** polyA staples that extend from the origami structure (from helices 2, 6, and 10) to bind to the AuNR are in bright green. The staple extensions that bind to the substrate are in dark blue (bottom left). DNA origami design files are uploaded to Nanobase (https://nanobase.org/structures/294).

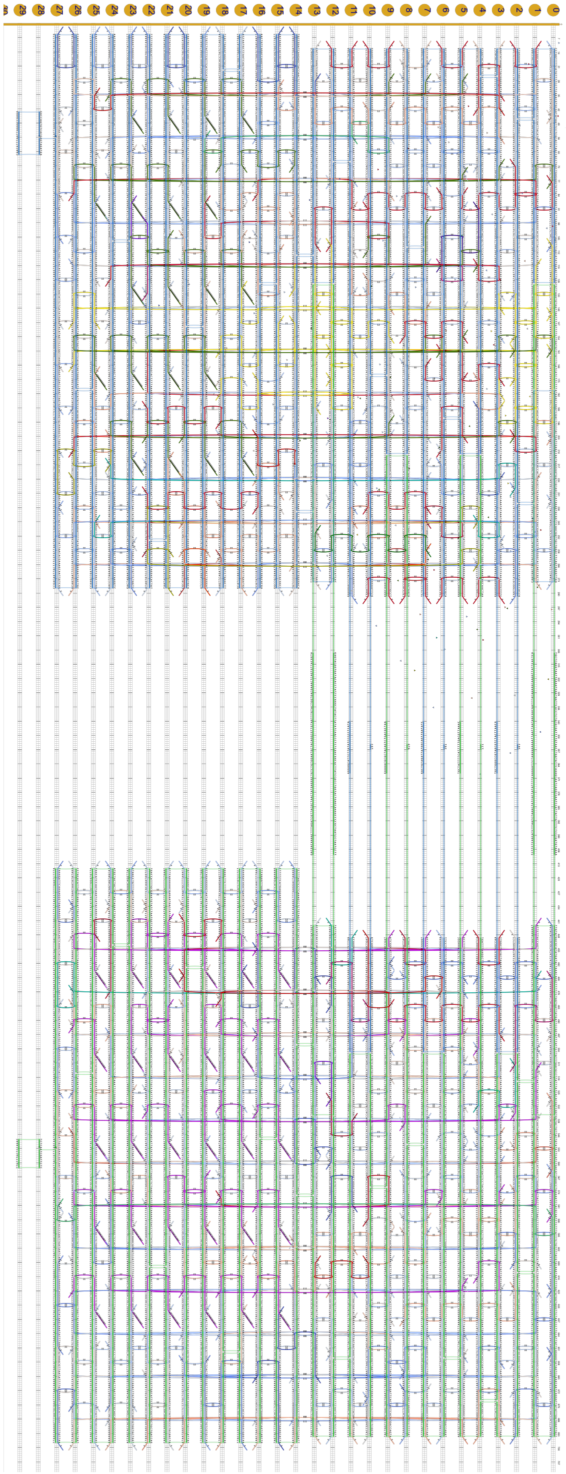


**Figure S20**: scadnano layout of two-scaffold DNA origami hinge. The two scaffolds are connected via 14 single-stranded scaffold regions. Four of the connections are 100 base pairs long and act as entropic springs driving the hinge towards the closed state. The 10 remaining single-stranded regions connect the bundle ends. DNA origami design files are uploaded to Nanobase (https://nanobase.org/structures/335).

**Table S1**: Single scaffold plate sequences

| Type | Sequence Name | Sequence |
| --- | --- | --- |
| AuNR binding | H6_77_10A | TGCGGGGTTTTGCTCTTCCTGCCTATTTCGGAACCTATTATTCTGAAAAAAAAAA |
| AuNR binding | H10_77_10A | TATTAGACTTTACGACTTCAAATTCAAAATCACCAGTATTCGGAACCAGAGCCAAAAAAAAAAA |
| AuNR binding | H2_119_10A | TGCAAGCCCAATAGGTTCGTTAGTAAATGAAAAAAAAAAAA |
| AuNR binding | H2_161_10A | TTCACCAGTACAAACTTCATAGTTAGCGTAAAAAAAAAAAA |
| AuNR binding | H6_119_10A | TTAAATCCTCATTAATTACAGTGCCCGTATAAAAAAAAAAA |
| AuNR binding | H6_161_10A | TTTTACCGTTCCAGTTTGTGTACTGGTAATAAAAAAAAAAA |
| AuNR binding | H10_119_10A | TCGTCACCAATGAAATTCCCCCTTATTAGCGAAAAAAAAAA |
| AuNR binding | H10_245_10A | TACAGTACTTCAACATTATTACAGGTAGAAATTCTTTTTTAATGGAAAAAAAAAAAA |
| AuNR binding | H10_161_10A | TACTGGCTCATTTAGCGTCAGACTGTAGCAAAAAAAAAA |
| AuNR binding | H10_203_10A | TAATATATGTGAGTGAAGTGAATTACCTTAAAAAAAAAA |
| AuNR binding | H2_77_10A | TATAACATAAAAACAGGACCGCCACCCTCTTTTTCAACAGTTTCAAAAAAAAAAA |
| AuNR binding | H2_203_10A | TAAGGCCGCTTTTGCGGTTCCGATATATTCGGTAAAAAAAAAA |
| AuNR binding | H2_245_10A | TAAAAACCGTCTTTAAACGGCTTCATCGGAACGAGGGTTAGAACGCGCCTGTTAAAAAAAAAA |
| AuNR binding | H6_203_10A | TGAGGCGCAGACGGTTTCGAAATCCGCGACCAAAAAAAAAA |
| AuNR binding | H6_267_10A | TACAGTATCGGCCTCTTCAGGCAATTATTCTTATTTTTCATCAAAAAAAAAA |
| substrate binding | H15_substrate_attach_AGAC | TCTCATTTGCCGCCAGCAGTTTGTTTTTTCGTCTCGTCGCTAGACAGACCAGACAGAC |
| substrate binding | H17_substrate_attach_AGAC | TGCGCCATGTTTACCAGTCCTTGATCAAACTTAAATTTCTGAGACAGACCAGACAGAC |
| substrate binding | H19_substrate_attach_AGAC | TCTTCGCTATTACGCCAGCTTTACAATCGGCGAAACGTACAAGACAGACCAGACAGAC |
| substrate binding | H21_substrate_attach_AGAC | TCCGGCACCGCTTCTGGTGCTTGGGCGATCGGTGCGGGCCTAGACAGACCAGACAGAC |
| substrate binding | H23_substrate_attach_AGAC | TTCCTGTAGCCAGCTTTCATTTTCGCACTCCAGCCAGCTTTAGACAGACCAGACAGAC |
| substrate binding | H25_substrate_attach_AGAC | TATATTTAAATTGTAAACGTTTAATAATTCGCGTCTGGCCTAGACAGACCAGACAGAC |
| substrate thiol | substrate_thiol_17nt | 5’ thiol-C6-GCTGTCTGGTCTGTCTG |
| origami core staple | ST17[26]20[26] | TAACAGGTCAGGATTAGAGAGTACTTAATTGCTTTTATGCAATTATAACAGTTGATTCCCAATTCTGT |
| origami core staple | ST7[33]4[33] | TTAAGCCCAATAATAAGTTCCCACAATTTTGAGCGTTCACCCTGAACAAAGTCT |
| origami core staple | ST16[55]14[56] | TTCAAAGCTTGCGGATTGCATCAATTATCAGGTT |
| origami core staple | ST11[63]15[97] | TCAACATAGAGCCAGTTTATCGCGTTAAGAGGAAGCCCGAAAAAACAATTCGACT |
| origami core staple | ST22[76]20[98] | TTTCATTTTTGGTCAATAACCTGTTTGCAACAGGAAAAACGCTCATTCCAGTAAT |
| origami core staple | ST1[91]3[106] | TAATTGCGTTGCTGGCATTACCCGCCGCGCTTATTTGCTTTCTTCCACCCTCAT |
| origami core staple | ST2[104]23[107] | TTTTTGCTAAACAACTTAGAGCCATTCTCGTTATTACGGTACGCCAGAATCCT |
| origami core staple | ST2[118]0[91] | TTTTTCTGTATGGGATTATTTTTTTTAGTTGCTATTTTGCACCCAGCT |
| origami core staple | ST4[132]20[119] | TATCACCGTACTCAGGAGGTTTTTGGCGGATTTGTAATATTTACCTACATTTTGACTTGCAGATTT |
| origami core staple | ST5[140]22[140] | TTATAAGTATAAACACTCATCTTTTCACTTGCCTGAGTAGAAGAAT |
| origami core staple | ST4[160]23[139] | TAAGAATACACTAAGCCCGGAATAGGTGTTTGGGTTGATTCTCAAACTATCGGCTTTCAGTGAGGCCACCT |
| origami core staple | ST12[164]12[165] | TACGACGATAAATTAGTAAAATGTTTCCTGATTGTTTCGTTTACCAGT |
| origami core staple | ST19[26]18[26] | TTTTCTCAACATGTTTTAAATTGAATATAATGCTGTAGTTTT |
| origami core staple | ST9[33]10[33] | TTTTGAAACGCAATTGTATGTTAGTTTT |
| origami core staple | ST3[56]5[76] | TAGAGAGATTGAGAATTAACTGAATTCTAATATCAGGCTGAGACTCCTCAAGAGT |
| origami core staple | ST17[63]20[77] | TTTTGATAAGAGGATCAATATCTGGTCAGTTAAATATCTTAAGAATATTGACATTCTGGCCAAT |
| origami core staple | ST1[77]0[77] | TGGAACAACTAAAGGTTTACAATTTTATCCTT |
| origami core staple | ST16[104]17[111] | TTAGAAGTTTTACCATTAGCAAGGCCGGAAATTTACATTTGAGGATTTTGTTGAAAT |

**Table S2**: Single scaffold plate sequences continuation 2

| Type | Sequence Name | Sequence |
| --- | --- | --- |
| origami core staple | ST6[118]4[91] | TAACAGTTAATGCCCTTAGTACCATTAGTACCGCCACCCTCAGAACCT |
| origami core staple | ST12[132]14[98] | TTTGCAGACGGAAATTATTCATTTAGGGAAGTTAATCCCCCTCAAATGCTTTAAT |
| origami core staple | ST23[140]27[160] | TGAGTAAAAGAGTCTTTTGTTTGATTAATCAAATTCCGGCGATTTAGCTGATAAATTAT |
| origami core staple | ST6[160]19[184] | TAGTTTTATTCTCTGAATTTCGTAATTTACATCGCCATTAAAAATACCGAACGAACCACT |
| origami core staple | ST0[166]24[161] | TGCGTTTTAGCGAATTTAATTGTTTGGGAAAGTTAGAATAGCCCGAGATTGCAGGCGT |
| origami core staple | ST21[26]24[26] | TCGAACGAGTAGATTTAGTTTGACTTGCATCAATTAAATCATTTAATAAAGCCTCAGAGCATAAAGCT |
| origami core staple | ST11[33]8[33] | TCAAACGTAGAAAATACTTTTACGCATTTAATAACTTCCAGAAGGAAACCGAGT |
| origami core staple | ST7[56]11[55] | TAACAATGTTGCCGAACAAAGTTATTGGAATACCCAAAAGTTATTAAGACTCCTTATTATACATAT |
| origami core staple | ST19[73]18[63] | TCCTGAAAGCGTTTAAACCCTCATCATTTTTGCGGT |
| origami core staple | ST7[77]19[118] | TATCTTACCGAAGAGACGATTGTTTAAAAGGTTCGTGGCACAGACAATATTTTTGAATGGCT |
| origami core staple | ST13[91]12[79] | TCGACATTTTACAGTTCAGAAAACGAGAATGTTCAAAGACAAAAGGGTTACCGACTTGAGCT |
| origami core staple | ST3[107]1[104] | TTTTTCAGGGATATTGAGCACGTATAACGTTATGCGCCTTGCGGGCGCTAGGGCTTAATAATAT |
| origami core staple | ST10[118]8[98] | TTTTGCCATCTTTTCTTCCTCAGATTTTGACAGGAGGTTGT |
| origami core staple | ST21[133]20[161] | TCGTCTGAAATGTTTCCTGTGTGAAATTGTTATCCGTTCTCGAATT |
| origami core staple | ST7[142]9[118] | TGGAAATTTCAGTGAATAACCACCACCAGAGCCGCCGCCAGCATTGCCACCAT |
| origami core staple | ST10[160]12[133] | TGCGTTTTTTTCAGTAGTTCCCTGCGGCAACAACTAATAGTTTAGCAGCTTATAGCGAGAGGCTTT |
| origami core staple | ST23[171]25[199] | TACCGTTGTAGCAATCTTTTCACCAGTTAGCAAGCTTTTTGGAACAAGT |
| origami core staple | ST23[26]22[26] | TTTTAGCATTAACATCCAATTTTTCTACTAATAGTAGTTTTT |
| origami core staple | ST13[33]12[33] | TTTTTATTTTGTCACAATCATTCACCACGGAATAAGTTTTTT |
| origami core staple | ST13[56]16[63] | TATTCATATGGTTTACCAGCGCTTACCATAAATCAAAATTAAAGATTTTTTTTAATT |
| origami core staple | ST0[76]25[57] | TGAATCTTACCAACGCTAACGAGCGTCTTTTCAGCCATTTAAGGATATTTATGACCCTT |
| origami core staple | ST12[78]14[37] | TCATTTGGGAATTATAAAAGAAACGCAAAGATTATAGAAATTCTTTACCCTGACTATTATAT |
| origami core staple | ST8[97]8[77] | TAGGCAGGTCCCCTTTTTAAGAT |
| origami core staple | ST23[108]5[132] | TTGAGAAGTGTTTTTATAATTCTTGCTGTTAAGTGCCGTCGAGAT |
| origami core staple | ST18[118]19[146] | TAATCTAATTGGAATTGAGGAAGGTTATCTATTAGCAGCATTCTTTAATGCGCGAACTGATAGT |
| origami core staple | ST2[139]24[119] | TTTCCAGATTAACCCATTTTCCGAAATCGGTTGCTTTGACT |
| origami core staple | ST17[144]11[171] | TGGAGCACTTGGTAATGGGTAAAGGTTACTGTTGTTCGACAGAATCAT |
| origami core staple | ST18[160]21[132] | TCGCCTGCAACAGTGTTCCCTAAATTCATGGTCATAGCTGGATTATTTACATTGTTGCTCAATT |
| origami core staple | ST11[172]12[175] | TAGTTTGCCTTATACCAGTTACTATCATAACCCTT |
| origami core staple | ST25[26]26[37] | TTAAATCGGTTGTACCAAAAACATTTAAAATTTTTAGAT |
| origami core staple | ST15[37]16[26] | TGTCAGAAGCAAATTGAACCAGACCGGAAGCAAACTCCT |
| origami core staple | ST25[58]24[56] | TGTAATACTTTTGCGGGATGCGCGTAATTAGCGGGAGCTAAACAGGAGATTAGCAAAT |
| origami core staple | ST2[76]1[76] | TGCGGAGTGAAATCCTTATCCCGAATAGAAAT |
| origami core staple | ST26[83]27[83] | TCGGTCACGCGAAGCCTTTATTTTCTGAGTAATGTGTAGGTAAAGT |
| origami core staple | ST18[111]11[97] | TAGCATCACCTTGCTTTCCGCCACTTATAATCAAAATCACTTGCACCATT |
| origami core staple | ST14[139]13[153] | TAATCGTCATAAATATTTTATTAATTTTAAAAGTTTGATTACTGCGGTTCCAGAGGGGGTAATT |
| origami core staple | ST18[146]17[143] | TCCACGCTGAGAGCCTTAAATATCTTTAT |
| origami core staple | ST18[174]9[160] | TGTCAGTATTAACACTTCCAGAACGAGTAGTTTCCCAAATCAACGTAACAAAGCTTAGAAACAT |

**Table S3**: Single scaffold plate sequences continuation 3

| Type | Sequence Name | Sequence |
| --- | --- | --- |
| origami core staple | ST1[33]0[33] | TTTTCCAGTTACAAAATAAATTTCCAGAGCCTAATTTGTTTT |
| origami core staple | ST27[37]2[49] | TACCCTCATATATTTTAAATGCAATGCTTTCAACGCTTATTATTTTTAAATAAGAAACGATT |
| origami core staple | ST21[59]21[58] | TATTTCGCAAATTTGGGGCGCGAGCTGAAAAGGTGTTCATTAGATACT |
| origami core staple | ST6[76]20[56] | TAAACATGTTAATAGCTTTCAGAGATAGAACGGAAGTTTCT |
| origami core staple | ST9[85]17[104] | TGCCACCCTCAGAATTGAACCTCTTTTGGCAAATCAACAT |
| origami core staple | ST7[98]21[111] | TGCCTTGATATTCACAAACAAATTCACCAGTCACACGATTTGGAAATT |
| origami core staple | ST22[111]5[85] | TCCAGAACAATATTACCGCCAGCCATTAGCTATATTTTAAGGATTAGT |
| origami core staple | ST16[139]16[119] | TATTAGAGCCGTCAATAGATAAT |
| origami core staple | ST7[147]7[141] | TGCGCAGTTTACGGGGTCAGTGCCTTGAGTATTAGCCAGAATT |
| origami core staple | ST22[174]4[161] | TGATTAGTAATAACATTTTGACCCCCAGCGATTAACGAAAGAGGCAAT |
| origami core staple | ST3[33]2[33] | TTTTAAAATGAAAATAGCAGTTTTTTTGTTTAACGTCATTTT |
| origami core staple | ST3[49]23[90] | TCCTTTACTTATTAAGCTTACAGGCAAGGCAAAGAGCCGATTAAAGGGATTTTAGACAGGAT |
| origami core staple | ST18[62]11[62] | TATGGCTTAGAGCTTTTCTTTAATTGCTCCTTTTCGAGCTTTAAGGTGGT |
| origami core staple | ST8[76]6[49] | TAAAGTAAGCAGATATTAAATAGCTTAAAGTATTAAGAGAGAGATAAT |
| origami core staple | ST5[86]4[63] | TGATTATTGCCACCCTCAGAGAAGCGCATTAGACGGT |
| origami core staple | ST13[98]12[91] | TCAACCGATTGAGGGTTTAAAGGTGAATTATCACCGTCT |
| origami core staple | ST1[112]24[140] | TCACGTTGTTGAAAGGATTGCTACAGGGCGCGTACTATGGCAAAATCCCTTATATTTGGTGGTT |
| origami core staple | ST26[139]2[140] | TGAGAAAGGAAGGGATTCAATATGATATTCAACCGTTCTTACGTGGCTTCCAAAAGTTGTCGTCTT |
| origami core staple | ST12[153]11[139] | TAACCAAATTACCGTAATTCATCGGCATTTTCGGTCATAGTTCCATCGAT |
| origami core staple | ST15[161]12[189] | TTTGCGGAACAAAGAAACCACCAGAAGGATTTGATGGCTTATACTTCTGAATAATTGAGCAACT |
| origami core staple | ST9[175]17[174] | TAAATTGGTTTGAGGCGTTGCTCGTCATAAACATTGGTTGCGGTATGAGCCGGGTCTTTTTCTTTT |
| origami core staple | ST5[33]6[33] | TTTTAGAGGGTAATTGAATTGAGTTTTT |
| origami core staple | ST7[49]19[72] | TAGCAAGATTATTCCATTTCTAAAGTACGGTGTCTCCTTCTGAT |
| origami core staple | ST10[76]9[84] | TCCACCGGAAGCATGTTAACTGCCGCCTCCCTCAGAGCCT |
| origami core staple | ST24[90]27[111] | TGAATCAGTTCCACCACTTAGTGTAGTTATTCAAAAGGGTGAGAAAGGCCGGAGACT |
| origami core staple | ST15[98]13[139] | TAACTCGTATTAAATCCTTTGCCCGAACGTTTTCATTGTTGTAAATATTAAAGAAGTTTTGT |
| origami core staple | ST27[112]0[112] | TAGTCAAATCACCATTTAGAAAGCTTAAAATCTCCAAAAATTTTGAAGCCTTAAATCAAGATTT |
| origami core staple | ST19[119]8[147] | TTATTAGTTTAATGAAATTCCCTCAGAGCCGCCACCAGAAGGCTTGCCCTGACGTTTGCTCATT |
| origami core staple | ST3[140]1[139] | TGTACCGTAACACTGTTAAGTTTTTTGAGCCTTTTCCTCCCGACTTGCGGGAGGTTTTAAAGGCTT |
| origami core staple | ST2[160]23[170] | TCGATCTATTAGTTTCGTTAAAATCCTTGTCCATCACGCAAATTAT |
| origami core staple | ST27[161]0[167] | TATGCCGGTTCTTGACGTTATCGGTTTATCAGCTTAACGCGAGT |
| origami core staple | ST13[175]15[160] | TTTGGATTTTAATTCATCAATATAATAGACTGGATAGCGTCCAATTTGTAACATTATCATTT |
| origami core staple | ST0[238]26[217] | TAGGAATCATTACCGCGCCCAATTTTTGCGCCTTGTCGAGGT |
| origami core staple | ST0[265]3[272] | TCAAGCAATTATAATATCCCATCCTTTGTTCAGCTAATGCTTTAGCAACGGTTAGGT |
| origami core staple | ST0[300]25[290] | TACGGGTATTAAACCAAGTACCTTCGAGCATTTAATTCGCTTACCAATAGGAAT |
| origami core staple | ST0[316]1[316] | TCCTTATCATTCCAAGATTATAATCGGCTGTCTTTT |
| origami core staple | ST1[182]26[175] | TCGAGGTGAATTTCTTTAGGCTTATCCGGTATTCTAAGTTTTGCTTTTTCCCCCGAT |
| origami core staple | ST1[203]26[189] | TCTTGATACCGATAGTTAGCAAGCAAATCAGATATAGATTTAAACAGTTAAATCGGAACCCTAT |
| origami core staple | ST1[224]27[251] | TGACAATGACAACTAGATAAGTTTACCCAAATCAAGTTTTGAACGGTAATCGTAAAACTAGT |
| origami core staple | ST1[287]0[266] | TGTAGAAATTAGACGACGACAATAAACAACATTTAATTTATTGCACTCATCGAGAAT |

**Table S4**: Single scaffold plate sequences continuation 4

| Type | Sequence Name | Sequence |
|---|---|---|
| origami core staple | ST10[202]16[203] | TATGCGATTTGTTGGGATTAATCCGCTTTATCATCATGTGGTGCCATCCTTGCGCTTTCGCACTCT |
| origami core staple | ST10[286]8[250] | TTTACATTTAACAATTTCATAGCGTTTAACCTCCGGCTTAGGTTGGGTTCAGATGAT |
| origami core staple | ST10[316]7[316] | TATGAAACAAACATCAAGAAAACATTGACGCTGTTAGGTCTGTTCAAGACAAAGAACGCGAGAAAACT |
| origami core staple | ST11[189]8[175] | TTCAGGACTTTTTAAGATTATGGTTTTTACAAGAACCGGATATTCATTAT |
| origami core staple | ST11[203]12[196] | TAGAAAAATTACGAGGCATAGTAAT |
| origami core staple | ST11[280]15[292] | TGAATTATTTCATCGACTTCCGTTCCGGCAAAT |
| origami core staple | ST12[251]15[237] | TACCACATTCAACTATTAAACAGATTGTCAGCAGCAACCGTTACGGCTGT |
| origami core staple | ST12[272]15[258] | TCAAAAGTTGAGATTTTGTAGATTTTCGTCAGCGTGGTGCTTGAAGGGTT |
| origami core staple | ST12[316]14[287] | TAGAAACAATAACGGATTTTACCTTTTTCCAGAGCACATCCTCATAACGT |
| origami core staple | ST13[196]16[217] | TTGGAAGGGTTAGAACCTACCATTAGGAATTTTTCTACGTTAATAAATTATTGCAGT |
| origami core staple | ST13[217]14[199] | TTATCAAATTGCCAACGGCAGCACCGTCGATTCCTT |
| origami core staple | ST13[280]16[263] | TCAGATGATTGAACGTGCCGGACTTTCTGATTGTTATAAAAAAATCCCGTAAT |
| origami core staple | ST13[287]11[316] | TATATACAGTAACAGTTTCGCCTGTTAATTACCTGAGCAAAAGAAGATGT |
| origami core staple | ST14[198]17[202] | TGATTATCAGATTGCGGAATTTCGGGCGCTTTCCCTTACACTGGTT |
| origami core staple | ST14[319]13[316] | TGGCAGCCTCCGGTTTACATCGGGT |
| origami core staple | ST15[217]10[231] | TCACGCAACCAGCTTTTCAAGAATTTATTATTTGCACGTATTATGCAGATTAACGGAATTATAAATCT |
| origami core staple | ST15[238]12[252] | TGAGGTTTTAGTGATTTTGGTCTGTTAATAAAGAAATTGCTTTAGGAATT |
| origami core staple | ST15[259]12[273] | TAAAGTTAAACGATGTTTGTAGAATTTTCAGGTTTAACGTTTCAAGTTAT |
| origami core staple | ST15[293]10[287] | TCGCGGTCCTTTGGGCGGTTAACAGCGTTCGGAATTTGTGAGATTAGATTAATTAAATTAAT |
| origami core staple | ST16[251]16[231] | TCAGGCGGCCGTCCAGCATCAGT |
| origami core staple | ST16[262]17[274] | TAAAAAGCCGCATTGCGGTGCCGGTGGGATAGCTCTCT |
| origami core staple | ST17[203]20[203] | TGTGTTCAGCAAATCTTCTCTGTGTTACGGTCATTTCTTCGCGTCCGTGT |
| origami core staple | ST17[231]7[237] | TATGCCGGTTGTGTCACTGCGCGCTTTTCTGTAAATCGTCTTCCAGGCGTTCCGAACTT |
| origami core staple | ST17[275]12[280] | TACGGAAAAAGAGACGCAGATTTTGTGTATTTCATTTCTTATTGCTTTGAATACT |
| origami core staple | ST18[223]12[217] | TCTGTGCATTGTTAACGGCATCAGTTCGGGGTCTTACGAACTTTTACATAACGCCAAAT |
| origami core staple | ST18[258]21[279] | TTGCATCATTCAAGCTTTTGCCAGGGTTGCGTTGCGCTCACTGCCCGCTTTCATTCT |
| origami core staple | ST18[286]20[266] | TGATAGACTTTCTCCTTGCCACGGTTAAGGCGATTAAGTTT |
| origami core staple | ST19[185]9[223] | TCAGCAGAAGGCGGCGGGCCGTTTTCTTGTGCTGCTTACTTTAATCATTTAACCTTGCT |
| origami core staple | ST19[224]9[258] | TGGTTTCTGCGTAAAACGACGGCCAGTGCTTGACGATCTTATTAATTTTCCCTTT |
| origami core staple | ST19[290]24[287] | TCCTCACCGGAATTGGCGAAATTTTGGGAATTCGGAAACTTAGGAAGATTCAACATTAAATGTGT |
| origami core staple | ST2[202]3[181] | TCGCTGAGGCTTGTTCCACAGACAGCCCTTTTACAACGT |
| origami core staple | ST2[244]2[217] | TTATCAACAAAACCATCGCCCACGCATAAT |
| origami core staple | ST2[316]1[300] | TCAAAAGGTAAAGTAATTCTGTCCTTCCAATCAT |
| origami core staple | ST20[237]8[217] | TACGTTCAGCACGCGTTAAGGGAATTCATAGGCTGGCTGAT |
| origami core staple | ST21[210]4[210] | TAAAGCCTTTGGCGGTTTGCGTATTTGGAGATTTGTATCATTACGGGTAT |
| origami core staple | ST21[228]25[240] | TTGAGTGAGCTTTATCGGCCTTGTAGATGTTCCGTAATTTTCAAAGGGCGT |
| origami core staple | ST21[280]9[286] | TAGGCTGCGCAACTGTTGGGGGATTTCCAATCGTTAGAGACTACCTTTTTTATAGCTTT |
| origami core staple | ST22[195]20[182] | TCAGGGTGGTTTTTACTTCTTTTTTTCCACACAACATATTTGAGGATT |
| origami core staple | ST22[279]6[252] | TTTCGCCCAGTCGGGTTAGTATCATTTAATGGTTTGAAATACCGACCT |
| origami core staple | ST23[211]21[227] | TCTGATTGCCCTCACGTTGGTTTAACGCGCGGGGAGATTGGGGTGCCTAAT |
| origami core staple | ST23[250]24[259] | TCCGTGCATCTTTGGGAACTTATCAGGGCGATGATCAGCTCATTCGTCGGATTCTCCGT |

**Table S5**: Single scaffold plate sequences continuation 5

| Type | Sequence Name | Sequence |
|---|---|---|
| origami core staple | ST23[259]25[279] | TTGCCAGTTTGAGGGGACGACGTTAACAACCTTTTTTTTAT |
| origami core staple | ST24[181]26[182] | TGCTGGTTTGCCCCATTTAGGGTTTTTTTAGAGTTAGAGGGTAGCTATTTTTGAGATTAAGGGAGT |
| origami core staple | ST25[175]3[200] | TGAGTGTTGTTCCAGTTGGTCCACTTCCTGTAGCACAGGGAGTTAT |
| origami core staple | ST25[200]23[210] | TAGTCCACTATTTCCTGAGAGAGTTGCTTTGAGACGGGCAACAGT |
| origami core staple | ST25[217]26[203] | TCGTGGACTCCAACGTTGGGATAGGTTCACCGCCTGGCTTTAAAGAATTTGCCGTAAAGCACTT |
| origami core staple | ST25[291]27[319] | TCGCCATCAAATTTAATATTTTCAAAAACAGGAAGATTGTATAAGCAAT |
| origami core staple | ST26[251]0[239] | TAACCATCTTCCTGAACAAGAAAATTGCCGTTTTTATTTTCATCGTT |
| origami core staple | ST26[272]27[272] | TTTTTGTTAAGCCCACTACGTGTTCATGTCAATCATATGTACCCCT |
| origami core staple | ST26[279]26[287] | TATTAAATTTGGTTGATAATCAGAAAAGCCCTTTTGTTAAT |
| origami core staple | ST27[189]26[224] | TGATCTACAAAGGCTATCAGGTCAAGCAAACAAGAGAATCGATTTTTTTGGGT |
| origami core staple | ST3[217]5[237] | TGATCGTCACCCTCATTGAAGTTTCCATTAATTTCGCCTGATAATAAACACCGGT |
| origami core staple | ST3[273]24[280] | TCAGAGGCATTTTCGTTAGCGAGTT |
| origami core staple | ST3[287]22[280] | TAGCCAGTTTCATATTTAACAACGTTTATACAATTAGCGCCAT |
| origami core staple | ST4[195]5[195] | TACTACGAAGGCACCAACCTAATTTTATACCAAGCGCGAAACAAAT |
| origami core staple | ST4[209]21[209] | TAAATACGTAATGCCTTGTACAACTTTGGGCGCTTGAAGCATAAAGTGTT |
| origami core staple | ST4[237]23[249] | TTCATGAGTTGCAGCGAAAGACAGTTGGATTGATTGGCGCATCGTAAT |
| origami core staple | ST4[254]7[251] | TGAGGACTAAAGACTTTTTTAATCATATTTTAATGATTAACTCACATTAATTTTTTTTCCCTTTTTGAAAT |
| origami core staple | ST4[316]5[316] | TAGTAGGGCTTAATTGATTAAAGCCAACGCTCAACT |
| origami core staple | ST5[259]4[255] | TCCTGTTTTTAAACCTGTCGTGCCAGCTGCATTATTACTAGAAAAAGTTCTTTT |
| origami core staple | ST6[202]21[174] | TTGCTCCATGTTATTTTGATGATACAGGATTAAGCGTCTTCCCCGGGTACCGAGTTCTCACAAT |
| origami core staple | ST6[237]19[223] | TGCGTTAAATAAGAAATTGTGTTTCAATCATTTTGCCTGTTTTACCGGGT |
| origami core staple | ST6[251]20[238] | TGTGTGATAAATAAGTTGACCAACTTAGTCACGT |
| origami core staple | ST6[286]4[259] | TTTCTGACCTAAATTTTTATGCGTTTCCAACATGTAATCTACAGAGGT |
| origami core staple | ST6[316]3[316] | TTTTTTCAAATATATTTTAGTTAATTCCAGTATTTGAATCGCTTAATAAGAGAATATAAAGTACCGAT |
| origami core staple | ST7[182]21[195] | TATACATGGCCTTAGCCGGAACTTAGCCTCCTCACAGTTTCGAGCCGT |
| origami core staple | ST7[252]18[259] | TGAGGAATATAACTATTGGGTAACTTTCAGAGGTGGAGCCTTGTGGTGAAGCCCCCT |
| origami core staple | ST7[266]19[289] | TTATGTAAATGCTGATGCAAATTTGTGCTGCTTGAACGGATAAT |
| origami core staple | ST8[216]9[188] | TCCTTCATCAAGAGTAATCTTGTTAATTTCATTGGCCAGAATATAAAACAGAGGTTGCTTGAGT |
| origami core staple | ST8[249]17[251] | TACGGTGTACAGATTGCTATTATTCAGCGCATTGTTACCTGCAGCCAT |
| origami core staple | ST8[316]9[316] | TAATTTATCAAAATCATTTAGAAGAGTCAATAGTGT |
| origami core staple | ST9[259]11[279] | TAGAATCCTTGAAAATTTTCATTTGAATTACTTGATTCATCATCGCGCAGAGGCT |

**Table S6**: Two-scaffold hinge (orthogonal scaffolds) sequences

| Type | Sequence Name | Sequence |
| --- | --- | --- |
| CS3L AuNR binding | H21_OS45_AuNR | TGCGAGACTTCAAAAACTTATGGCTTCATTCAGCTCCTAAAAAAAAAA |
| CS3L AuNR binding | H19_OS45_AuNR | TAATCCGCTTGCAACGTTTGTTGCCTGACTCCCCGTCTAAAAAAAAAA |
| CS3L AuNR binding | H17_OS45_AuNR | TATTGAGGTTCCGCATCTTTGGATACGAGCCCTTAGGTAAAAAAAAAA |
| CS3L AuNR binding | H23_OS45_AuNR | TAAGCGTTTTTGTTGAATACTCATACTCTAAAAAAAAAA |
| CS3L AuNR binding | H19_OS87_AuNR | TGAAACTGTTACGGGAGGGCTTACCATCTGGCCCCTAAAAAAAAAA |
| CS3L AuNR binding | H23_OS87_AuNR | TAACTGCGTTGGGTTCCTTATTTATCAGGGTTATTGTTAAAAAAAAAA |
| CS3L AuNR binding | H21_OS87_AuNR | TCACTTGATCTTCTTACATGATCCCCCATGTTGTAAAAAAAAAA |
| CS3L AuNR binding | H25_OS87_AuNR | TTTCTCAGCTTCGCGCCGTTGACGGGGTTCAAAAGAATAGACCGAGATAAAAAAAAAA |
| CS3L AuNR binding | H19_OS129_AuNR | TAAAGACGGCGGAGGCATTCGATTGTCCTGCTTCCACGCTCACCGGCTCCATAAAAAAAAAA |
| CS3L AuNR binding | H23_OS129_AuNR | TCTCCTTCTTATCCAGTTTATCCATCTGATGTTTGGTTAGCTGGTAAAAAAAAAA |
| CS3L AuNR binding | H17_OS129_AuNR | TCGTTTCCTTAGGCCAGGAACCGTTTCTCGGGGTTTCCATTCGGATGAGATACTAAAAAAAAAA |
| CS3L AuNR binding | H21_OS129_AuNR | TTCCAATGTTCGGAAGGTTTGTTGAGTTGGTCCTCCGATCGTTGTCTAAAAAAAAAA |
| CS3L AuNR binding | H21_OS171_AuNR | TGCAGGACTTGAAAACGTTTCACTCATGGTTATGGCATAAAAAAAAAA |
| CS3L AuNR binding | H0-1_scaffold_linkers/H25_OS171_AuNR | TACATCAATTGGAAACATTCATCACCTTAAGGGCGAAAAACCGTCTTAAAAAAAAAA |
| CS3L AuNR binding | H23_OS171_AuNR | TACCCTACTTGTAACGATTTCCCCGCTTAGCTTATCTAGTTGTCACTAAAAAAAAAA |
| CS3L AuNR binding | H19_OS171_AuNR | TTAACTGATTTTTCTCCTTAGGTGAATTGTGGGCTTACATACTGACTAAAAAAAAAA |
| CS3L AuNR binding | H17_OS213_AuNR | TGATGATATTCAATTAATTATATATCTGTTCGTGCTATAAAAAAAAAA |
| CS3L AuNR binding | H23_OS213_AuNR | TAGAATTCTTGACTAAGTTACTTGCATTTCTGTCGCACTATAGGACTAAAAAAAAAA |
| CS3L AuNR binding | H19_OS213_AuNR | TTCTGAGTTTGACCTCGGGTCCCCTGCTTAAAAAAAAAA |
| CS3L AuNR binding | H21_OS213_AuNR | TATACCGCTTATGCCATCCGTAAGATGCTAAAAAAAAAA |
| CS3L edge outer | AuNR_plate_edge_staples | TAACAAACCACCGCTGGTTAGCTCTTGATCCGGCAT |
| CS3L edge outer | AuNR_plate_edge_staples | TACCAATGCTTAATCAGTGATGCGTTGATTGAGGCACCTATCTCAGCGAT |
| CS3L edge outer | AuNR_plate_edge_staples | TTCTGTCTATTTCGTTCATCCATATTTGTTGCCTTGTTTGGTT |
| CS3L edge outer | AuNR_plate_edge_staples | TTGGTGTCACGCTCGTCTTATTGCTACAGGCATCGT |
| CS3L edge outer | AuNR_plate_edge_staples | TAGGGAATAAGGGCGACTTCAAAATGCCGCAAAAAT |
| CS3L edge outer | AuNR_plate_edge_staples | TAAATTTTTGTTAAATCTTTGTTAAAATTCGCGTTT |
| CS3L edge outer | AuNR_plate_edge_staples | TCAAGTGTAGCGGTCACTTGGCGCTAGGGCGCTGGT |
| CS3L edge outer | AuNR_plate_edge_staples | TTTTGGCAACTTTGTTTCTAGT |
| CS3L edge outer | AuNR_plate_edge_staples | TAGGTGTAAGTTTTGTACCGGT |
| CS3L edge outer | AuNR_plate_edge_staples | TTCAAGACGCTTCTATCCTGCT |
| CS3L edge outer | AuNR_plate_edge_staples | TCCTCACAGTTTTGTCCTTAGT |
| CS3L edge outer | AuNR_plate_edge_staples | TAACCGAGCGTTGGCGCTTTCT |
| CS3L edge outer | AuNR_plate_edge_staples | TTCATAGCTCTTGGTAACTATT |
| CS3L edge outer | AuNR_plate_edge_staples | TCGTCTTGAGTCCAACCTTCTTATCCTTACGCTGTTTGAAGCGTTTGATGCACTTGAAATAAT |
| CS3L edge outer | AuNR_plate_edge_staples | TCGGTAAGTTGAAAAAGAGTTGGTTTTAGCGGTTTTGAGTAAACTTGGTCTGACAGTTT |
| CS3L edge outer | AuNR_plate_edge_staples | TGGGAAGATTCGCTGAGTTCAATTGGAGCGACTGCTAAAATTGGTCTCCTTAAACATGAAAACTAGGT |
| CS3L inner edge | AuNR_plate_hinge_edge_staples | TGGGCCAGTTAGATCCCGCGATTTGAAGGCACACACT |
| CS3L inner edge | AuNR_plate_hinge_edge_staples | TGCTTACGACTTGAAGCCATTCCCTATTTTGCGCAGGTTTAATCAGTTGAATTAGTTACTCAGCT |
| CS3L inner edge | AuNR_plate_hinge_edge_staples | TGTTTTGGAGTGATTACCCCTGTTCGTATAATTATTATTAACACGAAAGCAATTGTCGGT |
| CS3L inner edge | AuNR_plate_hinge_edge_staples | TCTCCGCATTATAAATGTTGCTAAACACTACCTGGGATT |
| CS3L inner edge | AuNR_plate_hinge_edge_staples | TGTTAAGATTCGGCGTATTAGTCTAGCATTTCGCGGCCT |
| CS3L inner edge | AuNR_plate_hinge_edge_staples | TACTTTGTATAGTACTGTTGGATGCT |
| CS3L inner edge | AuNR_plate_hinge_edge_staples | TACCCAGCTTATCCAAATTCGGAGCATTATCGCTTCGAACGGTATTAT |
| CS3L inner edge | AuNR_plate_hinge_edge_staples | TTTAACCTCACTGAAGCTTCGGGCACTTGATGAAGTTAGAGCATGGATCGGCTTGGT |
| CS3L inner edge | AuNR_plate_hinge_edge_staples | TGTGATGAGGCCTTACCTTGGATGGCT |
| CS3L inner edge | AuNR_plate_hinge_edge_staples | TTGTCCCCACGAATTGTTTCTGAAT |
| CS3L inner edge | AuNR_plate_hinge_edge_staples | TTCGTGTCCGTATTTCGTCACAGGGTCTTTCT |
| CS3L inner edge | AuNR_plate_hinge_edge_staples | TAAGTTCAGATCGTTAGAATCATTACCACTGGAGGGTAT |
| CS3L inner edge | AuNR_plate_hinge_edge_staples | TCGCACTGAGTCGTTCTCCATATTCTTGAGCCATTTGGTTTAGCGACTTTGTGT |

**Table S7**: Two-scaffold hinge (orthogonal scaffolds) sequences continuation 2

| Type | Sequence Name | Sequence |
| --- | --- | --- |
| CS3L inner edge | AuNR_plate_hinge_edge_staples | TATAGTGTCCTGATTTAAGAAATTACGACCGGGCAATAGATTGAGTTTATCCCATTTACAATTTTATTT |
| CS3L inner edge | AuNR_plate_hinge_edge_staples | TGACCTTGGAAGATTCTTTCACTTATTTTGCT |
| CS3L inner edge | AuNR_plate_hinge_edge_staples | TGCAGTGATTCCCTTCAGCCGCTGT |
| CS3L inner edge | AuNR_plate_hinge_edge_staples | TCGGTGGCGTATGAAAGTAGGAGTTTGTGGCAGTTCGAAGCATTTGACATACCTGTTCTAGTCT |
| CS3L inner edge | AuNR_plate_hinge_edge_staples | TTTAGTTGCTTTCCTTCTTTCT |
| CS3L inner edge | AuNR_plate_hinge_edge_staples | TTGCGAGCCATTCGATTTTTTT |
| CS3L inner edge | AuNR_plate_hinge_edge_staples | TCGTCACCGATTACAGGGAGAT |
| CS3L inner edge | AuNR_plate_hinge_edge_staples | TCGAATTCCGTTAGTTTGCCTT |
| CS3L p8064 xlink | H0-1_scaffold_linkers | TGAACAAACCATTTCTTTAACACCCAAGTTCCATATGCTGAT |
| CS3L p8064 xlink | H12-13_scaffold_linkers | TCAAGCAGAGTGGTTCGGGTAAACTCAGATTCACCCAACCCAGCGTCAGCTGTCGT |
| CS3L p8064 xlink | H12-13_scaffold_linkers | TCCATCGAATTGAAGCAATTGCATCCTTTACGCCCGTTACCCTCAGAACCGCTTGCCACCAT |
| CS3L p8064 xlink | H12-13_scaffold_linkers | TCCCTCATTTTCAGGTTAACCGCCTTAACACTGTTGTCAGAGTTATAGGCTT |
| CS3L p8064 xlink | H0-1_scaffold_linkers | TTAATTACATTTTATTTGAATTTGGGGTCTTAGAACGTGGACTCCT |
| CS3L p8064 xlink | H0-1_scaffold_linkers | TAGTTTTTTTTTACCTTTTGGTCTCAAGTATGCTTTTGGTGAT |
| CS3L p8064 xlink | H12-13_scaffold_linkers | TGGGATTATCCGCGTCTGCTGGTTAAGTGGATTAGCCCAATAGGAACCCATGGCCTACGTTT |
| CS3L p8064 xlink | H0-1_scaffold_linkers | TTGTCGTATTTTTTAATTTGAAAACAAAATT |
| CS3L p8064 xlink | H12-13_scaffold_linkers | TCCCTCAGTTGATAGCATTTGTCGAGCAGATTAT |
| CS3L p8064 xlink | H12-13_scaffold_linkers | TACGGCGTTTTTAAGCTGGCGTCCTTGCCAGATTTGCCTCTTTTACCGCCAT |
| CS3L p8064 xlink | H0-1_scaffold_linkers | TCGTGAACTTGTACATATTTGACGCGT |
| CS3L p8064 xlink | H0-1_scaffold_linkers | TCACAGGTTTAATCAATATATGATGGGGGCATTCTAGCTTTTTCTTGTTCGTATGGT |
| CS3L p8064 xlink | H12-13_scaffold_linkers | TGTTTAGTTTTGGTGTTGGCACTCTTTCGTCAGT |
| CS3L p8064 xlink | H12-13_scaffold_linkers | TTTAGGCTTTTTTTCGGTCCAATCTTGATACTCTTGACTACCTTTGTGGGTGCAGGAGT |
| CS3L p8064 xlink | H0-1_scaffold_linkers | TTCCCGCATTAGCTCTTTTTAGATATTTAGTCGACCTGGTTTATAAAGAAGATGATGAAACAAT |
| CS3L sensing region | H6_OS161_sensing_middle_AuNR | TAGAAATCTTAATTCATGCGGCGTTAAAAAA/3BioTEG/ |
| CS3L core | ST7[21]5[27] | TCGTTTCGTTTGCTCACTTAACCCGCT |
| CS3L core | ST22[27]27[41] | TAGGAAGGTTACGGAAATTAATATTTTTAGCTCATTTAGGAGCGTTGCTGCGCGTAACCACCACACCT |
| CS3L core | ST15[31]10[42] | TTTTTTTGTTTGTTACCTTCGTTACACGACTTATCGCTTCGTTCAGTTGGTGTAGTTTGTCCGCT |
| CS3L core | ST5[35]6[28] | TAGTGTAATTTACGTGCCAGTGCCT |
| CS3L core | ST7[35]8[28] | TCTCAGTATTGATCTTAAAGGACTT |
| CS3L core | ST25[35]3[41] | TCCAATAGTTAAATTGTTTGCTTGAAT |
| CS3L core | ST4[41]3[34] | TATAGCGGACGCATAATACAACTTGTTACGGGGAATAGT |
| CS3L core | ST9[42]3[55] | TACTCTGGTTTACGGGATTAATTTCTTTGGTTGATTTTGTGTGATTGAAGTCATTCGCCTGGCTATCGGT |
| CS3L core | ST15[42]12[28] | TCAAGCAGTTTAAATCAATCTAAATTTCAGTTCTTCCCGACCGCTGCGCT |
| CS3L core | ST0[45]25[34] | TTATCGCACGTTTGAAGGATTCAACGCGTTAAGCGAATTTTTTTAAT |
| CS3L core | ST17[46]11[76] | TGAAAATTCCCTGACCTGTTTAAAAATTTGCTCCAAGCTGGTCATAAACTT |
| CS3L core | ST19[46]20[35] | TGTGTAGATAATTGTTCGCCAGTTAATAGTTTGCT |
| CS3L core | ST21[46]9[55] | TGGTTCCCAACGATCAAGTTGTAAGTATTCGCGGGGTTACGTGAGGCTTCTATTATAACTGT |
| CS3L core | ST23[46]7[55] | TTTCCTTTTTCAATATTATTTTTACTTTTGGATGCGTTCGGGTGAGTCCGTTTTGCGCCCAT |
| CS3L core | ST27[50]0[46] | TTTAATGGGGTGTTTTGCGAACGTTGCCCGCATCGAAACTTTAGGCGGCTAGGTGCGAGGAATTAT |
| CS3L core | ST16[55]14[70] | TGAAGTTTTTCAGATTACGCGCAGTTTGCGCTCTTAGCAGCCACTGGTAACAGGATTTCAGTATTT |
| CS3L core | ST18[55]15[30] | TGCAGATGCAATCTGACCATGTTTTATCCTATTCTTTCTCCCTTCGGTTAGGTATCTTGTATATATTGGTT |
| CS3L core | ST24[55]27[49] | TGAAAAGTGCCACCTTTGCCGAAATTAAAGGAATTCGCCGCGCT |
| CS3L core | ST26[55]25[62] | TTGGCGAGTTTCGGCAAAATCCCTT |
| CS3L core | ST19[56]11[55] | TCTACGATTTTTCCTACTTGCCTCTGTTGCTTACCGGATACCTTGTCGTTCT |
| CS3L core | ST24[62]22[35] | TTTTCCCCTTGTTTTCTTTCGCGAGGGTCCAGCTTGAGGAGGTTTCACCAGCGTTTCTGGGTGAGT |
| CS3L core | ST23[63]27[83] | TTTGAAGCTTGCGCACATTTATAAATTTAAAGCCGTTAGCATCTTACTCTGAGCGAATT |
| CS3L core | ST4[69]1[55] | TCCGACTCTTCTACTAATTATAGCCTGAGTAAAGGTTCGCGAGGTATTTGTCGTCGATTACATT |
| CS3L core | ST14[69]17[69] | TTGGTATCTTAAAAAAATTTTTAAATTTCTAGGACT |
| CS3L core | ST16[76]12[78] | TAGATCCTTTGGATCTCAAGAAGATTAGAAGAATTTAGCAGAGCGAGGTTTTTGAATTAGCTACT |
| CS3L core | ST20[76]22[63] | TGCCGGGAAGCTAGATTGCGAGTTTTAGCATCTT |

**Table S8**: Two-scaffold hinge (orthogonal scaffolds) sequences continuation 3

| Type | Sequence Name | Sequence |
|---|---|---|
| CS3L core | ST3[77]5[73] | TACTAACGTTTATGTTATTTGTCGTTATTTT |
| CS3L core | ST12[77]14[42] | TGATTCACTCTGCTGTGTGCACGAACCCCCTTCACTGGCTTTGCTGAAGCCAGTTT |
| CS3L core | ST8[83]17[83] | TGTGAAGGCACGGCGTTTGCGGCTTTCCGCAACTTAGAGAATGTCGCGGT |
| CS3L core | ST10[83]5[69] | TCTCTCCTGTTCCGACCCTGCCTTGTCGTCGTTCCCCCTATTGAAGCGCTTCTGCACATTACCATCCT |
| CS3L core | ST16[83]6[84] | TTTCACCTTTATAATGCCATGATGTTTCGTGCGTTAGTGAGCTTGGAGGGCTTTAGGGCTTTCTTCGAGT |
| CS3L core | ST26[83]2[70] | TAGAGCTTTTGGAGTCATTGGTTATGCCGCTTTT |
| CS3L core | ST5[84]0[78] | TCGAACATTTTATCCTCTTCTCGAGATTTACAACTTTTCGACAATTACCTATATAACACT |
| CS3L core | ST19[88]10[91] | TAGTGCTGCAATGATACCTTTATGGTGTTCAGCAAATTCCCTGGAAGCTCCCT |
| CS3L core | ST21[88]20[98] | TTGCAAAAAAGCGGTTAGTTTCCGCCTT |
| CS3L core | ST23[88]22[98] | TCTCATGAGCGGATACATTTTCGATGTT |
| CS3L core | ST25[88]26[119] | TTAGGGTTGAGTGTTGTTCCAGTTTTTTCGGAACTTTAAAGGCTGGCTGACACCTTATTCGTAAAGT |
| CS3L core | ST5[91]7[76] | TGCATCATTTAACCCACTCGTGCACCCAACTTTAAGTACTTTGGCTGTTTTTAGGCTTCACATCGT |
| CS3L core | ST11[91]14[96] | TGGCAGCCTTTATCAAATTATCTTTTCTACGGGTTTGGCCTAACT |
| CS3L core | ST17[91]11[111] | TGCTGAAGGGGCCTATTATGAGATTTGGAATCTGGTAGCTT |
| CS3L core | ST14[95]9[83] | TTACGGCTACACTTTTCCTTTGTTAAGGATCTTTATAATCTTCAAGCGGTTCCTTGTTCTTGCTAT |
| CS3L core | ST3[98]25[125] | TCAGCTTCCGAGTTGTTAGAGAACTTCGTTACCGCATAGCTTCACTAAATTGGAACAAGAGTCCAT |
| CS3L core | ST5[98]7[83] | TCTGGGAGTTCATATCCAAGTGCCTTACTGAATTTCCATCCAGTCTATTAATTGTTTTTAATGCAT |
| CS3L core | ST26[104]24[77] | TCCTAAAGTTGGGCACGTTTGTATTCTGTTAGTTTGGTCATATTTTTAGAAAAATAAACAAATAGT |
| CS3L core | ST17[105]20[105] | TCCAACTGTTATCCAAATTGCGTGACTTAACTTTAT |
| CS3L core | ST0[108]27[104] | TACCTACTCTTTTCAAGTGTTGTCAGAGTTGGAGCCCCCGATTTTTAGACCTGATCTGCCTCAAGGAT |
| CS3L core | ST12[108]13[108] | TGCTATGAACGTTACTGCCTTATGTAGGCGGTGCTACAGT |
| CS3L core | ST13[109]16[105] | TAGTTCAATTATTAGAAGTTGAAGTGGTTGTCTGACTTTTTGGTCT |
| CS3L core | ST15[112]10[126] | TGCTCAGTGGAACGAAAGTCAATTGGTTCACTCACGTTTTTCATGGACGTACCGTTCAGGACTT |
| CS3L core | ST6[118]4[91] | TCAAGTGGGTTCATTTTTTTCTCATTGAGAGCGCTATCCCGTGACGAT |
| CS3L core | ST7[119]18[91] | TCCGTCGGTTAGGAATCGAAGAACCCGACAAGGTATTCCTAAATGTTAAAAGGCTTTGATCCGT |
| CS3L core | ST24[125]4[119] | TAAAAGACTTCATCGCATTGTACAATT |
| CS3L core | ST9[126]22[133] | TCCGCGTTTTAATAAACTTAGTTGAATTTCCACGATTAGGCCGTTCCACCTTTAACTCTCT |
| CS3L core | ST19[130]20[140] | TGATTTATCAGCAATAAACCCCATGTTGACCTAGCCAGCCGT |
| CS3L core | ST21[130]23[153] | TAGAAGTAAGTTGGCCGCAGTGTTATTTTCTTCGTTAGGATCGT |
| CS3L core | ST23[130]22[140] | TGGGAGTGTGCGCAAGTATTGGGCGAAT |
| CS3L core | ST2[132]24[98] | TTATTTTGTAGTTGCCGTTGAGTTTTATCTGTTTAGTGTACAGGTTTGAATGTAT |
| CS3L core | ST22[132]6[119] | TAAGGATCTTACCGCTTTACCCCTTTGTCAAAAT |
| CS3L core | ST11[133]14[131] | TTAGAACGTTAGTATCCTTTCCTACCTATTTCCTTAGGGGTCCTCACCGCTT |
| CS3L core | ST18[139]16[112] | TCCTCTAACCCAAGAAGACTTGTTAAAAAGGTTATAAAGATACCAGGTTGCTGCCGTTAAGGGATT |
| CS3L core | ST24[139]27[146] | TAGGTTCTCCTAGGTTTCTATTAATTGAGGTGCTTTGCTCAATATTCTCATATAGAT |
| CS3L core | ST5[140]20[119] | TAACAAAATTAATAAAACCACGCCTTGTTTGAGTTGAAGGGCCGAGCGCAGAAGTGT |
| CS3L core | ST7[140]9[139] | TCCCGCCCTTAGAGCGTGCGTCGCTTGCTGGCGT |
| CS3L core | ST24[146]3[132] | TATAAACGTTACGGGTCTTGTTCGGCAGTCCAACTCTCATTTAATGCGAT |
| CS3L core | ST8[153]5[153] | TAGCAAATTTAATATCATTGCACAGTTTAGATACTT |
| CS3L core | ST24[153]27[167] | TTAATAAGTTAACGTCATTCTAATCATTCTACATAGTTCCCGGTTAAGCT |
| CS3L core | ST16[160]10[133] | TCTACGCCCCGTAGGTTCCGCCTTTTGCTTCTTACGTATGTTTTTTTCCTTGTGGCGAAACCCGAT |
| CS3L core | ST19[172]9[188] | TCGACTGACAAAAGTTTATTTGCCAGGTTTTTAGACT |
| CS3L core | ST21[172]8[168] | TGCACTGCATAATTCTCTTTCATCCGGTTGCTGATCTTCGTATATTAGGCGATTCGGTGT |
| CS3L core | ST23[172]7[181] | TCTCATTGTCTATGGTCTTTAGCAGAATTAGTGCAGTTGGTGATCAGAGCTATTAGCACGGT |
| CS3L core | ST25[172]4[175] | TATCAGGGCAACCTAAACTTGCTAGTGTTCTAAGTTTTAAACCTTCGTAGTCT |

**Table S9**: Two-scaffold hinge (orthogonal scaffolds) sequences continuation 4

| Type | Sequence Name | Sequence |
| --- | --- | --- |
| CS3L core | ST18[174]9[181] | TCGAAAGTCGCGCAATTCCTGACGAGCATTCATGGGACT |
| CS3L core | ST5[175]3[174] | TCATGTCTTTCTTTAAAAGTGCTCATCATTGTTTTAAATGCCCACAATTCCCGGGTTTACCAAGTT |
| CS3L core | ST15[175]17[174] | TGAGTGGTTCTGGACTTAGCGTTGTCGTCCTACATGGATTCCGTCCGTTAAGCGGATTAAAGTCAT |
| CS3L core | ST20[181]9[160] | TCACGATAATGACGTAGCAGCATTCCAACAATTAATGCAGGTAATCCTTCCGCCCCT |
| CS3L core | ST24[181]3[153] | TGCATCTATAGCTCGTTGTTGCTTTAGGCAATTGCTTGGCTGCTCCACCCATGCTTGTACGCTT |
| CS3L core | ST10[188]11[160] | TAATTAATCATCGTGGCCACAAAAATCGACGCTCAATTGGCTAGAT |
| CS3L core | ST26[188]27[188] | TGGACATAATGATGGCCCACTATTAAAGATCGACCAAATTAGTGTT |
| CS3L core | ST13[189]17[195] | TTTTGAAATTGGGTCTTTATTGGATTGTCCATTTTGACACTTCAATTATTTACGTGCAT |
| CS3L core | ST23[189]27[209] | TTGGCGTGTTGGGCCACTTGCGATGTTTTGCCGTGTTGGAAGTGCAAAGGTCTGGCGGT |
| CS3L core | ST18[195]22[189] | TGAAACCCTTAAGTTCGTTTACGGAATTTACTGTCTTGCCACATT |
| CS3L core | ST15[196]12[204] | TACAGCCTACAAGCCTTATCTAACTTGGCATCAGTACGAATTAGAGCAATACATAT |
| CS3L core | ST0[203]24[203] | TCAGTGGGATTGGCCTGGTTTTGGCCATTATATCCGTGCGCGCTTTCGAATAT |
| CS3L core | ST3[203]0[204] | TCCAGTATTTAACCATTGGTCTGTTTAAGGGACTTTTATTGGTTCGATT |
| CS3L core | ST9[203]18[203] | TGTATACCAGGCCGGAAACGTCTTTTCCAGATAGAGTACATCAAAT |
| CS3L core | ST11[203]16[196] | TTGTACTGCGGTTACTTCTAGCCACCTCCCCTTGGTGCTTGGCCCGTTTACAAGGCT |
| CS3L core | ST12[203]7[202] | TAATAAGTACCTCGCCTTATCTTCATTATACCAATTCACCCTGTTGATTAGATTCTGATTGAACACCGT |
| CS3L core | ST6[209]5[202] | TTCCGAAAGAGCGAGATCTTACTTTTACCCCACCGACCT |
| CS3L core | ST26[209]2[203] | TAACTCATTTGTCATGCTTAATTATCT |
| CS3L core | ST17[214]11[237] | TTACAATAACGAGTTTGTTTGCGCCTTTTGTCAAATACGAAAAT |
| CS3L core | ST19[214]11[223] | TGTAGTAACTTCCGCAGCTTCACGAATTTACCAATGTTCTCGGCTCGGATCGTTCACTAAGT |
| CS3L core | ST21[214]20[224] | TTTTTCTGTGACTGGTGATTGTTGGCGT |
| CS3L core | ST23[214]6[217] | TCTAAGTGTCACTCATGATTTGCTCTTTTCAGTTACTTTGTAGCATGAGGAGT |
| CS3L core | ST14[216]16[203] | TACTAGCTTTACTTCGGTTACTTACAGGATGTAT |
| CS3L core | ST22[216]22[217] | TGTCAATACGGGATATTTTCTCTTCGAGCCTAATTTGCTTGCCCGGCT |
| CS3L core | ST24[216]26[224] | TTGACATCTTCTCTCCTTTACTCAAGTTGGTAATTGCAGTCTCGATGTTTTGTGCACCT |
| CS3L core | ST7[217]6[210] | TCTTCTAATTGAATAATAGCTTCTCGGTAGTTTCCACTGCATATATATTTATGAGCT |
| CS3L core | ST16[223]15[230] | TAGCTTAGTTGACAACCGACGTCCT |
| CS3L core | ST1[224]25[244] | TACGCCTATAAGTAGGCTAATCTTGGCACCGTTTGCAACAT |
| CS3L core | ST3[224]4[189] | TTTTGTCTTTCTAACGAGCGTCTTTCCAGGCTGAAAGGTAACACATGCGCGTT |
| CS3L core | ST7[224]8[196] | TCGACACTTTCACCATTACCATTAGCAAGGATTAAATTGACAGGTT |
| CS3L core | ST2[228]24[217] | TAATCGGTGTATGTTTACTAACTTGGTTGCCT |
| CS3L core | ST23[231]27[237] | TCACGTTGTTGCTCTCGTTACTTTTATTGGGTCTCTTAGACAGCT |
| CS3L core | ST0[234]24[224] | TATGGGCTGCGATCATTCCTTACCACTTTTTTTTGCTTTTAAGAGTTTTGGAGTTCAACAGAT |
| CS3L core | ST12[234]14[217] | TCGAGGCGAAGGCTTATACTTTGACAGATTAAGTCCGT |
| CS3L core | ST6[237]23[255] | TTTAACATTTAAAATAATTACCAACGTTTACAAATGTAAATATTGCAGCGATTACTATGCTTGCCTTATCGT |
| CS3L core | ST10[237]7[237] | TGACGCAGTTAAACCATTTCCAGTAGTTGCTTTGCT |
| CS3L core | ST16[237]22[231] | TTCTCCTGTTGCGTTATTTGGCATATTTACAACCATTACGAGGGTTGTACTCATTACCGAGTT |
| CS3L core | ST17[238]12[235] | TCATGTGAATATAAGTTGCACACCTTAGGTCGCTTAAGCGCTGCTTAGGACTT |
| CS3L core | ST27[238]2[229] | TACCGTTACGTCGAATTAATCTTATTGACGAGGTTCCTGTCGACGCTCACTCGGGGTTT |
| CS3L core | ST4[244]21[258] | TGAATCTTTTACAGCCATTTGCGGCGTTACCAAGTCATTCTGAGGATCTT |
| CS3L core | ST16[244]15[237] | TTACCCCATTTAGGAGCCGTATGTTTATGATTCTAGGGGTTTAGATCTTCAGCCATT |
| CS3L core | ST20[244]11[244] | TAGACTCTTTCAAAACGAATATCCTTGGCCGGGTTAGCACCGTTTGTTTCCAACCGGTTTCGGATCTT |
| CS3L core | ST25[245]4[245] | TCGGACCCTTGTGGGGTTTGTAATTTTTTTATCCTT |
| CS3L core | ST3[255]0[235] | TTTCTTTTAAAGCTTTCAATGTATTTCAGCAATCGTTGAACCGTACTTTT |
| CS3L core | ST20[258]18[238] | TTCTCTTGATCCCTCTTCATTAGCTTAGCCAGCAAAATCATTCGATAGCTTCCGCTCTT |
| CS3L core | ST22[258]7[244] | TCCATTAATAGTGTATTTATTATTTTTCAGGTTTTGCGTTTTGGGGCAAT |
| CS3L core | ST14[265]19[258] | TGTAGCGAGTGGCCTTTTCTTATGTTCCAGTAATTAGATTAGTTAATCCGGTTCTACACGT |
| p8064 substrate binding | H23_OS465_substrate | TTCAAAAATTGTTTGACTTTGGGGCGCGAGCGATCAAACTTAAATCTGACGAGGT |
| p8064 substrate binding | H25_OS465_substrate/sub_plate_hinge_edge_staples | TATTCTTACCAGTTTCCTCATATTAATTAGCAAAATTAAGCATCTGACGAGGT |
| p8064 substrate binding | H21_OS465_substrate/sub_plate_hinge_edge_staples | TGCCTTTTTAGATTTATTTCAGGTCTTTACCCTGACTCTGACGAGGT |
| p8064 substrate binding | H19_OS465_substrate/sub_plate_hinge_edge_staples | TACCCCGTTTCATAAATTGATAGCGTCCAATACTTTTCTGACGAGGT |
| p8064 substrate binding | H17_OS465_substrate/sub_plate_hinge_edge_staples | TATCGGCTTAAAAACCTTATAGGCTGGCTGACCTTCTCTGACGAGGT |
| p8064 substrate binding | H15_OS465_substrate | TGACGGTCTTAAATACGTAATGCCACTATCTGACGAGGT |
| p8064 substrate binding | H23_OS506_substrate | TAAGCGGATTCATATAATTCCAGCAGTTGGGCGGTTGTGTACATCTGACGAGGT |
| p8064 substrate binding | H19_OS506_substrate | TAACACTATTTCCTCACAGTTGAGGATCCCCGGGTCTGACGAGGT |
| p8064 substrate binding | H25_OS506_substrate | TAGCTTAATCGGTTGTACCAAAATCTGACGAGGT |
| p8064 substrate binding | H17_OS506_substrate | TGGAGGGATTTCTTTTCTTTAAGAGCTTCGGATATTCATTACCCATCTGACGAGGT |
| p8064 substrate binding | H15_OS506_substrate | TATCCGCGTTGAGGCAAAAGAATACACTCTGACGAGGT |

**Table S10**: Two-scaffold hinge (orthogonal scaffolds) sequences continuation 5

| Type | Sequence Name | Sequence |
| --- | --- | --- |
| p8064 substrate binding | H21_OS506_substrate | TGCGAGGCGTTTTAGTTAGACGGGTTTTCATTCTTTTGCATCAAAAAGATTATCTGACGAGGT |
| p8064 substrate binding | H25_OS549_substrate | TCATGTAATTTAATGGTTTGAAATGTTTTGGTGTATTTTGAGGGGACGACGACAGTCTGACGAGGT |
| p8064 substrate binding | H19_OS549_substrate | TAGATACATTAATCATGGTCATAGCTGTTTCCTGTTCTGACGAGGT |
| p8064 substrate binding | H15_OS549_substrate | TACGTTCGATTATACCAAGCGCAGTCTGACGAGGT |
| p8064 substrate binding | H21_OS549_substrate | TTGTTTATCGCGTTTTAATTCGAGTCTGACGAGGT |
| p8064 substrate binding | H23_OS549_substrate | TTCATTTTAAAGTATTGTTTACCTTAAGCCGCACAGGCGGCCTTCTGACGAGGT |
| p8064 substrate binding | H17_OS549_substrate | TTTTACCAGCTTAACCGCCTTCTAATGCTTCAGTGAATAAGGCTTGCCTCTGACGAGGT |
| p8064 substrate binding | H21_OS591_substrate | TTCACAATTTCGATCCATTCCGGAAGCAAACTCCAACAGGTCAGTCTGACGAGGT |
| p8064 substrate binding | H23_OS591_substrate | TACAATAATTGATAACCTTCGATGCTGATTGCCGTTCTCTGACGAGGT |
| p8064 substrate binding | H17_OS591_substrate | TAAGTTAGTAAATTGGGCTTGAGATCTGACGAGGT |
| p8064 substrate binding | H19_OS591_substrate | TACTCTTAACAGAGTTCATCAGATTTCCACACAACATACGAGCTCTGACGAGGT |
| p8064 substrate binding | H15_OS591_substrate | TTATAAATTTTCCACTATTAAAGAACGTTCTGACGAGGT |
| p8064 substrate binding | H25_OS591_substrate | TTGCGTAGATTTTTTACTACCTTTTGGGAACTTCCAGCCAGCTTTCCGGCATCTGACGAGGT |
| p8064 substrate binding | H23_OS633_substrate | TTACCGCATTCCTGTTTATCAACATTGGCCAGTTTTCTCGTCGCTGGCAGCCTCTGACGAGGT |
| p8064 substrate binding | H21_OS633_substrate | TATCTTGGAGGTGTTGCGGGGTCATTGCAGGCTCTGACGAGGT |
| p8064 substrate binding | H15_OS633_substrate | TAAAATCCTTAACCGTCTATCAGGGCGATCTGACGAGGT |
| p8064 substrate binding | H17_OS633_substrate | TCTACGTTTTTGTGAATTACCTTATGCTCTGACGAGGT |
| p8064 substrate binding | H19_OS633_substrate | TAGATGCCTTGGGTGCCTAATGAGTGATCTGACGAGGT |
| p8064 substrate binding | H25_OS633_substrate | TCAACATTTTCAAAGCGCCATTCGCCATCTGACGAGGT |
| p8064 inner edge | sub_plate_hinge_edge_staples | TCTTTTTCATGAGTTACCAACTTTGAAT |
| p8064 inner edge | sub_plate_hinge_edge_staples | TAGAGGACAGATGTTAAAAGAAGTTTTT |
| p8064 inner edge | sub_plate_hinge_edge_staples | TGCCAGAGGGGGTTTATGCTTTAAACAT |
| p8064 inner edge | sub_plate_hinge_edge_staples | TGTTCAGAAAACGTTCGCAAATGGTCAT |
| p8064 inner edge | sub_plate_hinge_edge_staples | TATAACCTGTTTATTTAGTAGTAGCATT |
| p8064 inner edge | sub_plate_hinge_edge_staples | TTAACATCCAATATTGTAATGTGTAGGT |
| p8064 inner edge | sub_plate_hinge_edge_staples | TTAAAGATTCAAAAGGGTGAGAAAGGCTTAATGCAAT |
| p8064 inner edge | sub_plate_hinge_edge_staples | TCGAACTGTTGAAGTTTCCATTAATTGCTACAGAGGCTTTGAGGACTAAAGAT |
| p8064 inner edge | sub_plate_hinge_edge_staples | TACCATCGCCCACTTCGAGGGTAGCAACGTTACGGGTATTAATCATATTCAGGCGCT |
| p8064 inner edge | sub_plate_hinge_edge_staples | TTATTTTATTCGGAGACAGTCAAATCACCATTTTTAGAACTTATAAAGCTTGTCAATGAAGTCTT |
| p8064 inner edge | sub_plate_hinge_edge_staples | TTTGGCTACGCTAATTAAGCCTTAAATCAT |
| p8064 inner edge | sub_plate_hinge_edge_staples | TCCAAGAGGTAGCCTTTGCGCCGACAATGACAACAT |
| p8064 inner edge | sub_plate_hinge_edge_staples | TCTTCGCGTCCGTGAGCCTTTCAT |
| p8064 inner edge | sub_plate_hinge_edge_staples | TCCTGGCGGAATCGTTTTTCCTCTTAAAGGTGAATTATT |
| p8064 inner edge | sub_plate_hinge_edge_staples | TGGTTTTGTTGACTCGCTTATACGTGTTCAACGCTTTTGTTTAGTATCATATGCGTTATACAAT |
| p8064 inner edge | sub_plate_hinge_edge_staples | TTTCCCAATTCTGCGAACGAGTTTACAGAGATTGCAGAAGGAGGAAT |
| p8064 inner edge | sub_plate_hinge_edge_staples | TTAACTTATTAGCGTTTGTCTTGCGTGTACGTAGACCCGGACAAGCTGATT |
| p8064 edge outer | sub_plate_edge_staples | TACCCTTTATTTACATTGGCGGTTTTGCGCCAGGGTGGTTTTTCTTTTCACCAGTGAGACGGGCAAT |
| p8064 edge outer | sub_plate_edge_staples | TGAGTTGCTTCAAATCAAGTTTTTTGGGGTCGAGGTGCCGTAAAGCACTAT |
| p8064 edge outer | sub_plate_edge_staples | TCAAATATTTAATCAACTTTATCTTTAGGAGCATTAACCGCATTCACTGTTGCCCTGCGGCTGT |
| p8064 edge outer | sub_plate_edge_staples | TAATAGGATTTAAAATTCGCATTAAATTTTTGTTAAT |
| p8064 edge outer | sub_plate_edge_staples | TTGCTGCATTACGTCAGCGTGGTGCTGGTT |
| p8064 edge outer | sub_plate_edge_staples | TGGCAATTCATCAATATTTCTGATTATTTTTAACCTTCGCTATTACGCCAGCTGGCT |
| p8064 edge outer | sub_plate_edge_staples | TGATTTAGAAGTATTAGACTTTACTTCATATTCTTAATCCTGATTGTTTGGATTATACTTT |
| p8064 edge outer | sub_plate_edge_staples | TAATAGATTAGAGCCGTCAAGAAATTCATGTATAGATAATT |
| p8064 edge outer | sub_plate_edge_staples | TATCTGGTCAGTTGGCATTCAAACCCTTGGTTTCTTTGCTCGTCATAAATTTGAACCTTTAGAGATAGAT |
| p8064 edge outer | sub_plate_edge_staples | TATAAAAGGGACATTCTTTAGTCACATTATCGGCCTTGGGAAACCTGTCGTGCCAGT |

**Table S11**: Two-scaffold hinge (orthogonal scaffolds) sequences continuation 6

| Type | Sequence Name | Sequence |
|---|---|---|
| p8064 edge outer | sub_plate_edge_staples | TCCACCGAGTAAAAGAGTTTTTATAAT |
| p8064 edge outer | sub_plate_edge_staples | TAACAGGAGGCCGATTATTATCAGAGT |
| p8064 edge outer | sub_plate_edge_staples | TAATCGGAACCCTTTCGGGAGCTAT |
| p8064 edge outer | sub_plate_edge_staples | TCAGCTGATTGCCTTTCAGTGAGGT |
| p8064 edge outer | sub_plate_edge_staples | TCTGCATTAATGATTCGACCAGTAT |
| p8064 edge outer | sub_plate_edge_staples | TGTAATGGGTAAATTTCAATCAATT |
| p8064 edge outer | sub_plate_edge_staples | TCTGGTCAGCAGCTTCTAACAACTT |
| p8064 edge outer | sub_plate_edge_staples | TGAAAGGGGGATGTTACATTTGAGT |
| p8064 edge outer | sub_plate_edge_staples | TATCAGCTCATTTTTTCAGATGATT |
| p8064 sensing region | H6_OS560_sensing_middle_substrate | /5BiotinTEG/AAAAAATATGTTAGCAAACGTATTTATCAGATTCAATAGCT |
| p8064 core | ST18[433]16[434] | TCTTTTGCTTAACGGTGTACAGACTTAGGGAACT |
| p8064 core | ST20[433]18[434] | TCCCTCAATTAATAGTAAAATGTTTTCGAGAGGT |
| p8064 core | ST22[433]20[434] | TTACATTTTTAGAATGACCATAAATTTGAATCCT |
| p8064 core | ST24[433]22[434] | TCTACTAATTGCTATATTTTCATTTTCATTAGAT |
| p8064 core | ST26[433]24[434] | TTGCCTGATTAATCATACAGGCAATTATCAATTT |
| p8064 core | ST18[447]20[441] | TAAAATAGTTTAGACTGTTTATTCATT |
| p8064 core | ST9[462]5[468] | TGTCATAGTTATTCATTTTTGCAAATTTGATTGGGTTGAATAACT |
| p8064 core | ST15[466]12[483] | TCGAAGGCACCAACCTAATTCCCTCAGTTGCTGAGGCTTGCAGTTATTTCTTT |
| p8064 core | ST17[466]16[455] | TATCAAGAGTAATCTTGATTCCATGTTACTTAGCCGGAACGAGGCGCAT |
| p8064 core | ST21[466]8[469] | TTATTATAGTCAGAAGCATTCTGCCAGTTACGTCGCTTTATTGACGGAAATTT |
| p8064 core | ST23[466]6[476] | TTTTCTGCTCATTTGCCGTTCAGTTGATTCAGGGAATTTCTCAGTT |
| p8064 core | ST25[466]24[476] | TATAAAGCCTCAGAGCATTTTCTCACGT |
| p8064 core | ST12[468]10[483] | TCGATAGTTTTCGCTTATGTTGGTGGACATCGGACGAATTTGAAATCT |
| p8064 core | ST1[469]26[476] | TCAACAGTTTAAGGATAAAAATTTTTCAATATGATATTCAACCGTTCTTTCAACGCT |
| p8064 core | ST9[469]9[461] | TCCCCCTTTTCCTCGTTTACCAGACGACGATTTATTTTCGT |
| p8064 core | ST6[475]20[468] | TCATGTCGTTCTAAGTCTTCACGCGTGT |
| p8064 core | ST24[475]25[447] | TGAAAAAGAGACGCAGAAACAGCGTGAAAAGGTGGCTTGGCAAAGT |
| p8064 core | ST1[476]5[475] | TAGGGCTTTTACAAGGAGTCTCAGTTGATAACCGTGATCGTTCCCGACTTGCGGGATTATAAAAAT |
| p8064 core | ST12[482]13[468] | TAAACAGCTTGATACTTTTCGGTCTTCAGCGAAAGACAGCATCGGAATTGCATAACCGATATAT |
| p8064 core | ST9[483]3[496] | TTTTGCCATTAGGTAAATTTAAAGATTTAAGCGCATTGCGCATTTTCGAACCTTTGATAGAACTTCTTCT |
| p8064 core | ST15[483]17[489] | TAACGAAATTACCTGCTTTCAAGAACT |
| p8064 core | ST27[483]1[503] | TTAGCTGATAAATTAATGCCGGTTTTTGCGGTTATATTTAT |
| p8064 core | ST0[496]26[493] | TACCGGAATTAATCGCCTTGAGAT |
| p8064 core | ST10[496]16[497] | TGGTATGATTATATAGTCTCTAAGAAAGGTTGAGGCAGTTCGCCTGATAAATTGTGTCGAAT |
| p8064 core | ST12[496]14[483] | TGAGGTGATTGGAGTTATTTTGCGGGATCGTCAT |
| p8064 core | ST24[496]26[483] | TGGTGAAGGGATAGCTTAAAGCTATTCTTTATTT |
| p8064 core | ST3[497]24[497] | TAAGATTGTTATTTTCGAGCCATTTGAGAGATAGACTTTCTCCGTT |
| p8064 core | ST5[497]20[483] | TAGAATTATTTGGTCATTGCTATCTTGAATCTATTCATACCGGGGGTTTT |
| p8064 core | ST1[504]0[497] | TACAACGCTTAAATAAGAATAAACT |
| p8064 core | ST9[504]20[508] | TAAATCACTTTTCAACCTTATCAAAGACACCACTTGCGGCGGGCCT |
| p8064 core | ST15[507]14[525] | TTAAAACACTCATCTTTGATTTAAAGGATTCTCCAAAAAAAAGGCTCCATTTTTAGAAAGGAACAACT |
| p8064 core | ST17[507]16[518] | TAATCAACGTAACAAAGCTTTGTATCATT |
| p8064 core | ST19[507]10[497] | TTACCGAGCTCGAATTCGTTTTAACGCCTTAGAGCCATTCGCCGCCAGCATTGACAGGTCCCCAGGGT |
| p8064 core | ST20[507]8[497] | TGTTTTCACGGTTTGACGACTTTGATTGAGT |
| p8064 core | ST21[507]9[517] | TAGAGGAAGCCCGAAAGACTTCCAGAATTTGGAATAATTACAAAAGGGCGACATTCGGAACCT |
| p8064 core | ST23[507]22[518] | TTCGACATAAAAAAATCCCTTATGCAACT |
| p8064 core | ST25[507]4[511] | TACATTATGACCGTGCATCTTGAATTTGTTGTAATAATTCTTATCCGGTATTCT |
| p8064 core | ST2[511]0[469] | TAGAGGCGATGGAGCTGGAGTAGTCAGTTTTTAATTGAGTTTCATAATTACTAGAAAAAGCCT |
| p8064 core | ST5[511]22[497] | TACCCTGATTTAAAGTACGGTGTCTGGAAGTT |
| p8064 core | ST14[517]12[497] | TATTGCGAATAATAATTCGCTTTTAAGGCTTTTCACGTTTATCAGCTTGCTTTCT |
| p8064 core | ST18[517]9[503] | TAAAAGGAATTACGAGGCATAGTTATAATCAT |
| p8064 core | ST5[518]4[504] | TACAAAGTTTGCAACATATAAAAGAAACGCTTTACTGAACTTTAAGAACT |
| p8064 core | ST11[518]5[531] | TGTCAGACGATTGGCTTCCAGAGCTTCCACCGGTTGCCAAAGTTGTTTATTTTAAAGGTGTTCAGAGGGT |

**Table S12**: Two-scaffold hinge (orthogonal scaffolds) sequences continuation 7

| Type | Sequence Name | Sequence |
| --- | --- | --- |
| p8064 core | ST26[524]27[524] | TGCATCGTAACCCTGTAATACTTTAGAGGGTAGCTATTTTTGAGAT |
| p8064 core | ST15[525]17[531] | TCCCCCAGTTGAGATTTTTGCTCATTT |
| p8064 core | ST23[525]26[539] | TGTAAAAATTAGTCCCGTTTGCCAGTTTGATGGGCTTGATCTACAAAGGCTATCAGGTTTGTCACGTT |
| p8064 core | ST0[528]1[513] | TTGTGATAAATAAGGCGTTTTCAAT |
| p8064 core | ST12[528]13[517] | TCTTTAATTGTATCGGTTTTTTGAAAATT |
| p8064 core | ST4[531]2[512] | TTAGAAGGTTGAGAATATTCTTCTGACCTAAATTTAGGCT |
| p8064 core | ST1[539]2[536] | TCAATAGTTTTTAGTTAATTT |
| p8064 core | ST3[539]22[535] | TCCGACAATTAAGCAAATCAGATATTTAATTGATTAACAT |
| p8064 core | ST7[539]20[539] | TAATCAATAGAAAAACGAACCATTGTCACTGCGCGCCTGTGCACTT |
| p8064 core | ST9[539]16[535] | TTCCCTCATTCACCAGAACCACCATTCTTGATATTTACAT |
| p8064 core | ST11[539]12[529] | TTTCACAATTCCTCAAGAGAAAGGAGCT |
| p8064 core | ST6[545]22[525] | TGAAAATACATACATTTTTGTCACTTCTGTGGTGCTGCGGTTTTCAAATTTTTTAAATT |
| p8064 core | ST3[546]0[529] | TAAGGTAATTATATATTTTGAATTTATTATACAGTAACAGTACCACCGACCGT |
| p8064 core | ST27[546]2[553] | TCATTGCCGAACGGTAATCGTATTGGATTGATTCATAGGTTTGAAAACTTTTTCAAT |
| p8064 core | ST15[550]14[560] | TTGTTGTTCCAGTTTGGATTACTTTCAT |
| p8064 core | ST17[550]12[560] | TCTGACGAGAAACACCAGTTATAGCCCTTATTAAAGTTAAGTATTT |
| p8064 core | ST19[550]18[560] | TGTGAAATTGTTATCCGCTTAGTTGAGT |
| p8064 core | ST21[550]8[541] | TCTTCAAAGCGAACCAGATTGCGCAGTTTCCAGCAGTTGCCATTAAAAATACCGATTCATATGGT |
| p8064 core | ST23[550]22[560] | TTTAGTGATGAAGGGTAATTTTAATTGT |
| p8064 core | ST25[550]24[560] | TTATCGGCCTCAGGAAGATTAAACAATT |
| p8064 core | ST12[552]18[539] | TTGAGACTTTACAAATATTGAGCCGCTTGAGCCGCCACCCTCTTATTTAGGAATACCACATTCAAT |
| p8064 core | ST3[553]24[539] | TAGTAATTTTCGGCGAAACGTACAGCGCCATT |
| p8064 core | ST5[553]5[545] | TGAGATAATTCTGAATATAATGCTGTAGCTCTTGCGCTAAT |
| p8064 core | ST12[559]13[552] | TAAGAGGCTTAATGAATTTACAGTTTCAGCGGAGTGAGAATTTCCAGACGTTAGTAT |
| p8064 core | ST3[560]0[564] | TCTGTCCAGACGACGTTAACGCGATTCTGAGAGTTCAGGTTTAACT |
| p8064 core | ST5[560]6[561] | TCCCACAATTCGCAGTT |
| p8064 core | ST9[560]16[539] | TAGAACCGTTAGCCACCACCCTCATTAATCCTCTTGAGATAGGGTTGGAAACAAAGT |
| p8064 core | ST13[560]12[585] | TTTTCTGTATGGGATTTCACGCTGCGCGTAACCACCTTTTTCGGAACCT |
| p8064 core | ST0[563]26[546] | TGTCAGATGAATTTTCAAAATTTCCGTAATGGGATAGT |
| p8064 core | ST7[567]4[553] | TAAGATAATTCTTATTATTGAATTGATTCGTAGGAATCATTACCGCGCCT |
| p8064 core | ST25[567]27[580] | TTCGCACTTTAAACGGCTTAAACTAGCATGTCAT |
| p8064 core | ST3[581]24[567] | TACAACATTTGTTTTTATTTTCATTTGTTAAGCTTGGATGGCTTAGAGCTTAGTTAAATTTCACCGGT |
| p8064 core | ST5[581]6[578] | TCCAATAATTCATGATTAAGT |
| p8064 core | ST27[581]0[586] | TATCATATTTTTCTCCGTTTTTTAACCTCCGGCTTTAAAGAAATT |
| p8064 core | ST12[584]11[580] | TTATTATTCTGAAACATGATTCCAGAATGGAAAGCT |
| p8064 core | ST10[587]18[577] | TCTTGCTGGTAATATCCCTCAGTTCCACCAGAACAATATTTAGAT |
| p8064 core | ST7[588]2[574] | TGGTCAGTTTGAACTGGTTTAAGAGCTTGCAAGCCTTGTTCAGCTTAAATCCAATCGCAAGACAAAGT |
| p8064 core | ST27[588]1[608] | TGTACCCCGGTTGATAATCAGATTAGCGAGTTTGGGTTATT |
| p8064 core | ST15[592]13[608] | TGGACTCCAACGTCAAAGTTAGCGGGCTTCCGCGCTT |
| p8064 core | ST17[592]14[599] | TTGGTTTAATTTCAACTTTTTGGTGGTTTCCAGTAATTATGCCCCCTGCCTATTACACCCGTTGCTT |
| p8064 core | ST19[592]11[601] | TCGGAAGCATAAAGTGTATTCGAACTATTGGAAAAATTAGAAGAACTCAAACTTTACCGTTT |
| p8064 core | ST21[592]5[615] | TGATTAGAGAGTACCTTTAACATCATTTCCAGTTGCTCCTTTTAATGAAATAGCAATT |

**Table S13**: Two-scaffold hinge (orthogonal scaffolds) sequences continuation 8

| Type | Sequence Name | Sequence |
| --- | --- | --- |
| p8064 core | ST23[592]26[609] | TCGGCAAACGCGGTCCGTTTTTTCGTTGCCAAGCTTAACCAGGTTAAATGTGT |
| p8064 core | ST25[592]24[602] | TCCGCTTCTGGTGCCGGATTTTTCAGAT |
| p8064 core | ST7[595]8[567] | TATTAACATTCAGCGGTGCCGGTGCCCCCTGTTGTGAGGCTTAACTGATAGCCCTAAAACATCT |
| p8064 core | ST9[595]9[587] | TTGCAACATTACGGAACAACATTATTACAGGTTTTACCGCT |
| p8064 core | ST14[598]18[567] | TAGGGCGCTGGCAAGTGTAGCGGTTGCTAAACATTACAAGAGTTCAAAAGATTAACGAGTTTATTCATCT |
| p8064 core | ST16[601]8[588] | TTCCGAAATCGGCAAAATCCCTTTGCAGTCTCTGAATTTTTATCGGCTTCAGCCATTTATGCGCGT |
| p8064 core | ST3[602]22[581] | TGAACGCGTTCTCATCGAGAACAATTAAGAAACTTTTGATAAGAGGTCATTTTTGCT |
| p8064 core | ST2[608]24[581] | TGTAAATGCTGATGCTTTAATGCATTGGTGGAGCCGCCACGGGAACGT |
| p8064 core | ST9[609]6[595] | TCGCTCATTTTTGAATGTTCAACAGTTTATAATAACGGAATACCCAAAAT |
| p8064 core | ST13[609]10[609] | TTAATGCGTTACAGTTATTGCGTCATTTCCTGAGTT |
| p8064 core | ST17[609]8[595] | TTAATCATTTAATAAAATTAAGCCTGTTGGGTTACCTGCAGCTTCCGCCTGTTGCTATTAGTCTTTAT |
| p8064 core | ST27[609]0[623] | TAAAGCCCCAAAAACAGGAAGATTCTTTCATTTTTATCATTTTGCGGTTTAGAACCTACCATAT |
| p8064 core | ST2[621]1[622] | TTAAAAGTTTATATTTATAACTGAGTAACAT |
| p8064 core | ST0[622]26[588] | TTCAAAATTATTTGCACGTAAAACAGAAATTTTAGGTTTTAACAACCCGTCGGAT |
| p8064 core | ST12[622]16[609] | TCGTATAATTCCGCTACTTAAGAAAGCGAAAGGTTGGCGAAATTTGTTTGAT |
| p8064 core | ST3[623]5[619] | TATAGATATTGGTATTAAACCAAGTTAGCTT |
| p8064 core | ST13[623]12[623] | TAGGGCGCGTACTATTTTGAGTAACAGTGCCT |
| p8064 core | ST17[633]10[637] | TGATTTTAAGAACTGGCTCATATTGGTTTGCGTTATACCAGTTTGTCTGAATTAGCAATACTTCTTTT |
| p8064 core | ST19[633]24[651] | TGCTAACTCACATTAATTGCGTTGCGTTTACACTGTTCCGGGCGTTTCGGTGGTTTCATAACTTCCAGGGTT |
| p8064 core | ST21[633]9[643] | TGCTTTCGCACTCAATCCGTTGTGTGTTTTAAATCTATTTGAAAGCGTAAGAATTCTCAATCT |
| p8064 core | ST23[633]5[654] | TTCCGGCCAGAGCACATCCTTTGCCATCTTAAAGTAAGCAGT |
| p8064 core | ST25[633]5[643] | TTTCAGGCTGCGCAACTGTTTTTTCCCATTAAAATAATTTTCCTTATCATTCCTTTTTAAGAT |
| p8064 core | ST15[634]13[664] | TTGGCCCACTACGTGAACTTGCCGGCGTTTTGACGAGCACGTATAACGTGT |
| p8064 core | ST8[636]2[622] | TTACGTGGTTCAGCAGCTTGAAGGAATTAGCCCTTTTAAGAACGTTAGTCCTGTTGAACGTTATTAATTTT |
| p8064 core | ST11[637]9[636] | TGAGTGTATTGCTGGTTTGCCCCAGCAGGCGTTTTTTGATGATACAGTTGATTAGTTTTTTGACGT |
| p8064 core | ST18[643]11[622] | TCAGGACGTTGGGAAGAAAAATTTCCTACATTTAATAACATCACTTGTTACATGGCT |
| p8064 core | ST20[643]9[622] | TCAGCAAATCGTTAACGGCATCTTTGAGAGCTTCACAGACAATATTTTTGGAAATAT |
| p8064 core | ST22[643]7[622] | TCCACGCAACCAGCTTACGGCTTTTTACCGATTACCGAGGAAACGCATTGCCACGCT |
| p8064 core | ST26[650]24[623] | TGTCTGGCTTAAACCACTTTAAATCCTTTGCCCTTAACAAGATTGTCACGACGTTGTAAAACGACT |
| p8064 core | ST25[651]1[671] | TTGGGAAGTTAATTCGCTTTTGTAAACGTTAATATTTTGTTTACGCCATTTTTATCATT |
| p8064 core | ST0[653]27[650] | TCTGAATAATGGAAGGGTTTAACAAAGTTCTTCCTGTAGCCAGTTTTGTATAAGCAAATATTTAAAT |
| p8064 core | ST12[653]14[623] | TTAACGGGGTCAGTGCCTTTGGTTGCTTTAACGTGGCGAGAAAGGAAGGGT |
| p8064 core | ST5[655]22[665] | TAGGAAGGTTATTAGCACCGTTCGGTTGCGGTATGAGCCGGGTTTAGAATGCCAACGGCT |
| p8064 core | ST2[657]25[678] | TCTCGTATTTCAGAAGGAGCGGAATTCAAAAATTTGGCGATCGGTGCGGGCCTCTTT |
| p8064 core | ST19[658]8[672] | TCTCACTGCCCGCTTTCCAGTCTTAACGCGCGGGGAGATTTTGGCAGATTCACCTTGGCCAACT |
| p8064 core | ST14[664]11[664] | TGCTTGACGGGGAAATTCATCACCTTAGCAAGCGGTCCACTTCTGGTAATAAGTACGCCAGAAT |
| p8064 core | ST5[665]7[643] | TTCTAAAATTAGTTGAAAGGAATTGATAGCCGAACAAAGTTACCATTAAATGAAT |
| p8064 core | ST2[671]23[678] | TAAACAATTCGACAATTTCCTAATTTGGTAACGTTGGAACGTGCCGGACTTGTAGAT |
| p8064 core | ST10[675]20[658] | TGTCCATCACGCAAATTAACCGTTGTTTATGGATTTTTCTGACCTTAAGCATCACCTTGCTTCATCCCTT |
| p8064 core | ST24[678]3[657] | TAGGCGATTAAGTTGTTTTACGAGTTCCAATCAATAATCGGCTGTCTTTTATCCCAT |
| p8064 core | ST14[685]10[676] | TAAAGGGAGCCCCCGATTTAGATTCTTTCCTCGTTAGATTAAGGGATTTAAGTGTTTTTCTT |
| p8064 core | ST16[685]12[654] | TCTTCACCGCCTGGCCCTGAGATTTCCTGAGTTTTTAGACAGGAACGGTTTT |

**Caption for Movie S1. Dark field video microscopy of actuated AuNR-DO.** 100X oil immersion objective, 1 Hz ±500 mV.

**Caption for Movie S2. Dark field video microscopy of actuated AuNR-DO.** 40X dry objective, 2 Hz ±500 mV.

**Caption for Movie S3. Dark field video microscopy of actuated AuNR-DO switching out of phase.** 60X oil immersion objective, 1 Hz ±700 mV.

**Caption for Movie S4. Dark field video microscopy of actuated AuNBP-DO.** 10X dry objective, 1 Hz ±600 mV.
